# Image denoising is critical for 3D cell segmentation and quantitative lineage analysis

**DOI:** 10.64898/2026.12.15.774345

**Authors:** Derek Thirstrup, Alex Khang, Suraj Mishra, Jacob McCarley, Max Hedayati, Rennie Dupar, Sebastian Yrarrazaval, Zuzana Nascokova, Max Hess, Chamari Wijesooriya, Jie Yao, Jesssica S. Yu, Andrew M. F. Johnson, Prisca Liberali, Matheus Palhares Viana, Kate White

## Abstract

Gentle live imaging leaves images too dim to analyze and analysis often spans separate tools. Bioimage Feature Suite 2 (BFS2) connects 3D contrast restoration and segmentation to tracking and phenotype measurement. Across 25 low-irradiance human stem-cell colony volumes, mean nuclear segmentation agreement with a restored model-derived reference rose from 0.008 to 0.948 for Cellpose-SAM fine-tuned on restored images at a 3D intersection-over-union threshold of 0.5. Adding denoising after camera and depth correction produced the largest gain. Predicted cell boundaries lay closer to human-marked membrane edges after contrast restoration. In a separate light-sheet movie, BFS2 recovered all 106 reviewer-confirmed divisions proposed by either BFS2 or the Higher-Order Cell Tracking Transformer (HOCT), with one false call. HOCT recovered 75 with 82 false calls. On single GPUs, BFS2 segmented a tiled 1.06-teravoxel volume and tracked over a million synthetic nuclei per frame, demonstrating capacity for future in-toto analysis of whole-organism datasets.

**Motivation:** Live-cell imaging requires a trade-off between image quality and phototoxicity. Lower illumination helps preserve cell health during time-lapse three-dimensional acquisitions but also reduces image contrast, making cellular structures difficult to identify and quantify. As cell segmentation algorithms continue to advance, an important question is whether segmentation performance under these conditions is limited more by image quality than by a specific model used. We therefore sought to determine whether image preprocessing could overcome limitations imposed by low-quality images and improve segmentation and downstream tracking. In addition, segmentation, tracking, and review are often distributed across separate tools, making it difficult to trace errors and carry manual corrections through downstream analyses. We developed Bioimage Feature Suite 2 (BFS2) to investigate these questions within an integrated workflow connecting image preprocessing, segmentation, feature extraction, tracking, and review, while preserving cell identities and processing provenance and supporting datasets beyond workstation memory.

## Introduction

Tracking a cell lineage over a day, measuring cell-cycle progression in a crowded environment, and observing migration through a tissue all require sustained three-dimensional (3D) imaging. A 24-hour acquisition sampled every five minutes contains hundreds of 3D image stacks (volumes); with thousands of cells per volume, analysis entails hundreds of thousands of object-timepoint measurements that must remain accessible for human review. Quantifying cell-cycle progression, migration kinetics, and lineage history also requires measurements that remain connected to the cells they describe. In live-cell microscopy, the light needed to resolve dim structures competes with the need to preserve the biology being measured. For example, illumination can perturb mitotic progression, cellular activity, and viability, with effects depending on wavelength, dose, and exposure schedule.^1,2^ Gentle acquisition therefore creates an analysis challenge: cells and their subcellular compartments must be reliably identified from weak signals and followed through time.

Image preprocessing has a rich methodological foundation and is particularly important when the acquisition light budget is limited. Content-aware image restoration (CARE) restores low-quality fluorescence microscopy images, Noise2Noise trains restoration networks from pairs of noisy images,^3^ Noise2Void enables training from single noisy images, DenoiSeg jointly optimizes denoising and segmentation, and Cellpose3 connects learned restoration to cellular segmentation.^4–7^ Depth attenuation, temporal photobleaching, and noise nevertheless pose distinct challenges for time-series analysis. Under effective exponential decay models for depth, *I*(*z*) ∝*e*^−*αz*^, and time, *I*(*t*) ∝*e*^−*βt*^, attenuation and photobleaching corrections apply multiplicative gains to compensate for intensity loss while amplifying noise.^8^ Tissue absorption, scattering, geometry, and optical aberrations further affect the observed depth-attenuation profile.^9,10^ Processing choices can consequently change which cells are detected, their measured boundaries, and the continuity of their tracks. Image preprocessing must therefore be assessed through its downstream measurements as well as its qualitative visual appearance.

Recent advances in cell segmentation have expanded the questions researchers can ask with high-quality n-dimensional data. Cellpose made generalist segmentation and user-driven adaptation widely available, with Cellpose-SAM incorporating the Segment Anything^11^ vision-transformer foundation model to improve generalization across biological imaging conditions, while StarDist introduced star-convex representations for distinguishing crowded 3D nuclei.^12–15^ nnU-Net provides a self-configuring baseline for 3D biomedical image segmentation.^16^ CellProfiler established accessible pipelines for cellular measurement and extended these capabilities to volumetric analysis.^17,18^ Integrating these capabilities into quantitative experiments requires consistent images, coordinates, object identities, and processing records across image restoration, segmentation, measurement, and tracking. However, these analyses are typically distributed across separate tools that do not share cell identities or processing records. Consequently, errors introduced during segmentation or tracking can propagate into subsequent analyses and be mistaken for biological changes, and metadata needed for downstream measurements can be lost during handoffs between tools.

Computational scale adds a practical constraint. Finer spatial sampling, larger fields of view, and longer acquisitions increase both voxel counts and the number of objects that must be associated across time. Volumetric 3D images, segmentation masks, and intermediate arrays often exceed workstation memory before an analysis is complete, creating a need for workflows that scale seamlessly across computational environments.

To address these challenges, we developed Bioimage Feature Suite 2 (BFS2), a general-purpose, GPU-accelerated workflow application that integrates the steps required to convert 2D and 3D microscopy images into quantitative measurements, spanning image preprocessing, nuclear and whole-cell segmentation, compartment label harmonization, feature extraction, tracking, classification, and human review. BFS2 extends Bio File Segmentation (BFS_v1), the original workflow used for denoising, nuclear segmentation, and mask refinement in the epithelial-to-mesenchymal transition (EMT) study of Hookway et al.^19^ (AllenCell EMT analysis, BFS_v1). Within BFS2, every measurement remains linked to its segmented object, cell lineage, and exact processing provenance, while images and labels export as OME-Zarr files for interoperability across bioimaging tools.^20^ A biologist can tune settings and inspect results through a graphical interface on a workstation, save a single provenance-tracked parameter CSV, and execute the exact same configuration unattended as a headless batch run or scale the analysis up on a GPU cluster. The same structured records also support an optional natural-language assistant that configures projects through inspectable, reversible tool calls, helping biologists set up and learn complex workflows in plain language.

We first evaluated how individual image preprocessing steps improve nuclear and whole-cell segmentation in live human induced pluripotent stem cell (hiPSC) colonies that form lumen-containing structures called lumenoids^19^, finding that contrast restoration improved downstream segmentation and tracking independently of the segmentation model. We then assessed cell-division detection and lineage reconstruction across multiple imaging modalities, including a human-reviewed lattice light-sheet movie of a growing lumenoid, 38 public Cell Tracking Challenge sequences, and a dual-camera light-sheet movie of a developing mouse intestinal organoid from the Liberali lab, comparing BFS2 with the Higher-Order Cell Tracking Transformer (HOCT), a leading approach for 3D cell tracking.^21^ Using preprocessing-stage ablation on fixed masks, we also evaluated how image preprocessing affects downstream mitotic-phase classification accuracy. Finally, we bolstered volumetric scaling capacity of Cellpose and tracking algorithms by implementing out-of-core z band streaming decouples volumetric dataset scale from GPU and host memory limits, making available scratch storage, rather than VRAM or system RAM, the primary bound on processable volume. In separate capacity benchmarks, BFS2 segmented a 1.06-teravoxel volume built from tiled replicas of real lattice light-sheet data on a single H200 GPU and tracked more than one million synthetic nuclei per frame across a 10-frame series and across one-teravoxel out-of-core frames on a single workstation GPU, shifting the practical bottleneck of large-scale 3D analysis back to intrinsic image quality (contrast-to-noise ratio and axial sampling anisotropy) rather than workstation memory.

## Results

### From raw 3D image volumes to tracked and quantified cell lineages

BFS2 organizes 2D and 3D microscopy analysis around a shared project in which images, segmented objects, and the decisions used to analyze them remain connected (Figure 1A). Figure 1 illustrates the workflow with single-timepoint spinning-disk confocal stacks of live lumenoids (Figure 1B and C) and a separate lattice light-sheet movie for tracking (Figure 1C, right). Each nucleus, cell, track, and measurement carries a shared identifier, while run records retain the settings, software versions, and model checkpoints associated with each output. This allows measurements to be traced back to the image data and processing settings that produced them. Users can refine settings on representative images through the graphical interface and reuse the saved configuration for unattended batch processing or GPU-cluster execution. Each stage can also be inspected and rerun on its own from saved outputs without repeating the whole workflow, and spatial calibration ensures that measurements are reported in physical SI units.

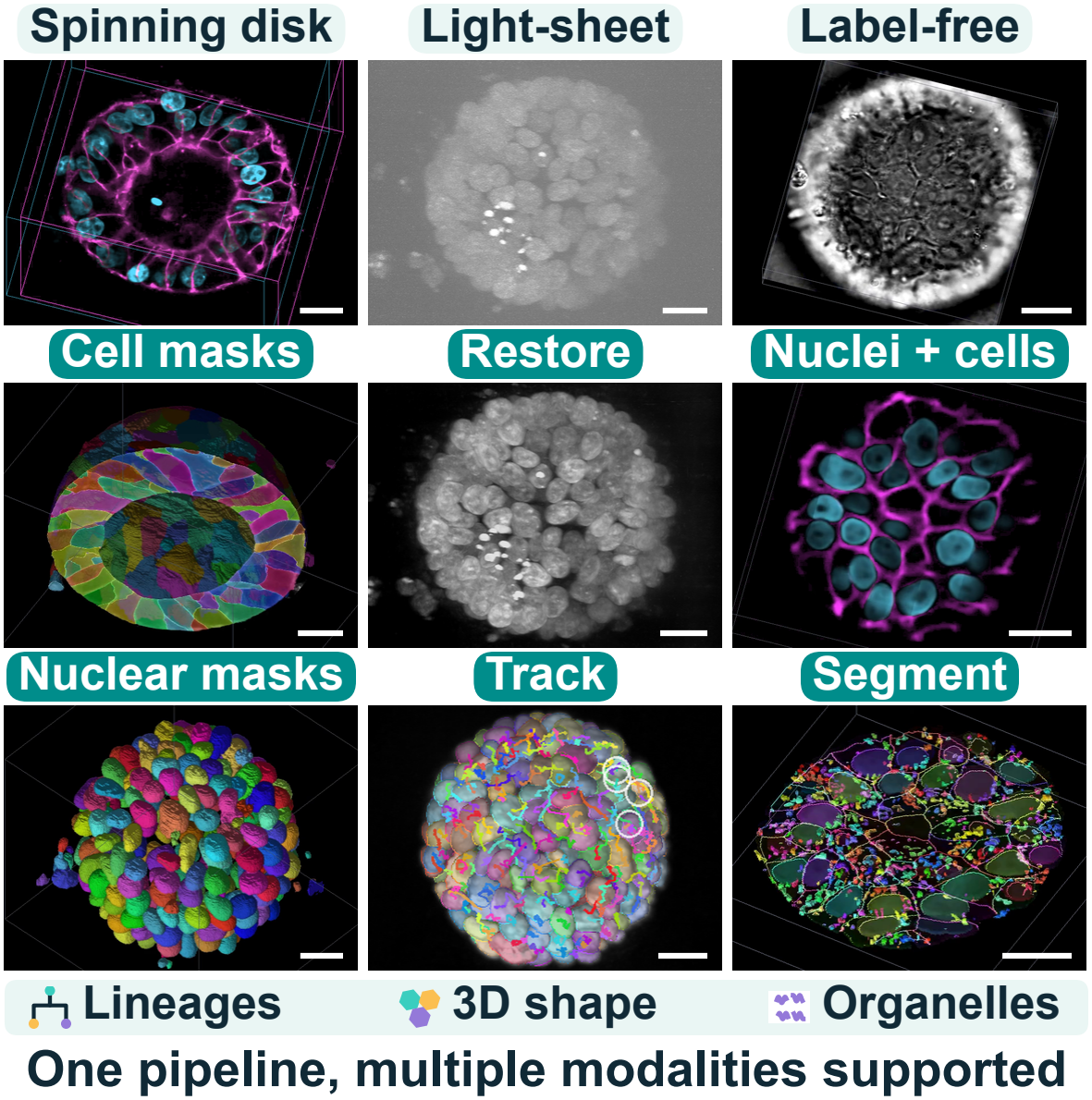

**Figure 1.**
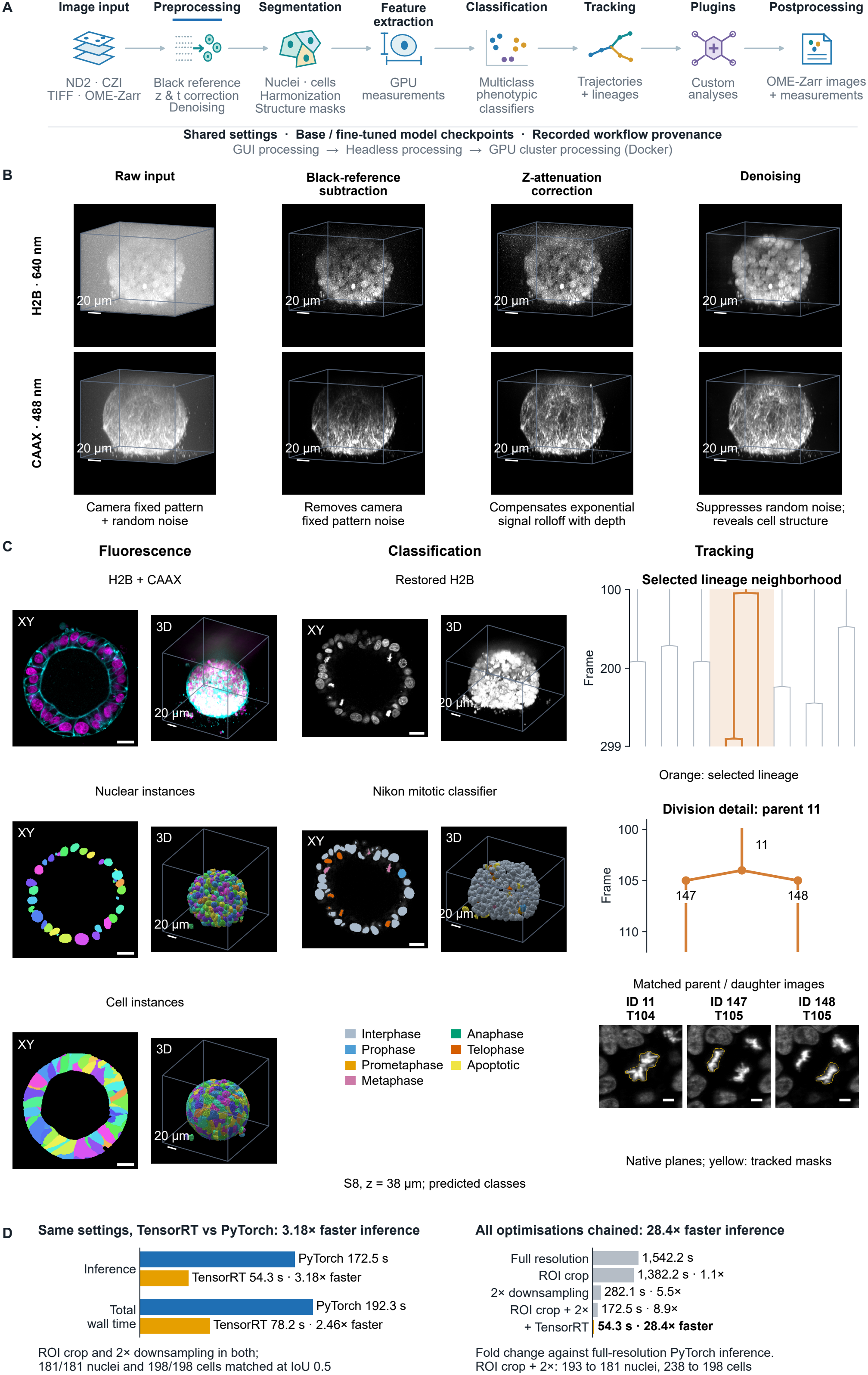
BFS2 workflow, segmentation examples and measured throughput. **(A)** Shared project settings, base or fine-tuned model checkpoints and recorded workflow provenance connect GUI, headless and Docker GPU-cluster processing. The pipeline comprises preprocessing, segmentation, feature extraction, multiclass phenotypic classification, tracking, extensible analyses and export. Preprocessing includes black-reference subtraction, depth-attenuation correction, photobleaching compensation and denoising. **(B)** Matched oblique 3D views of co-acquired H2B (upper) and CAAX (lower) through raw input, black-reference subtraction, depth-attenuation correction (Z-attenuation correction in the panel) and denoising. H2B is the low-irradiance Figure 2 example (640 nm, 224 mW/cm^2^). Black-reference subtraction removes camera pattern and offset; depth-attenuation correction compensates signal loss with depth (Figure S13); denoising suppresses noise. Scale bars, 20 µm. **(C)** Native XY sections and oblique 3D views from Nikon acquisitions in the Figure 2 dataset. Fluorescence uses scene S0 at z = 50 µm: H2B-labeled nuclear chromatin (magenta), CAAX-labeled plasma membrane (cyan), nuclear and cell instances. Classification uses scene S8 at z = 38 µm, selected to display prophase, metaphase and telophase predictions. The right column shows the selected neighborhood of the retained Figure 5 BFS2 lineages, with the selected family highlighted in orange, followed by an enlarged 11 ⍰ 147/148 division and matching native-plane parent/daughter crops (yellow outlines). Scale bars, 20 µm for fluorescence/classification and 5 µm for division crops. **(D)** Nuclear-plus-cell segmentation time on one 197 × 810 × 803-voxel stack and one NVIDIA RTX PRO 5000 Blackwell. Left, the like-for-like backend comparison: with ROI cropping and 2× downsampling fixed, TensorRT inference took 54.301 s against 172.478 s for PyTorch (3.18-fold faster) and total wall time 78.15 s against 192.30 s (2.46-fold; means of two runs per backend), and all 181 nuclear and 198 cell labels matched at IoU 0.5. Right, the overall gain when the optimizations are chained: PyTorch inference at full resolution (1,542.2 s), with ROI cropping, with 2× downsampling and with both, then with TensorRT added (54.3 s), a 28.4-fold decrease; values beside the bars are fold changes against full-resolution PyTorch. ROI cropping and downsampling reduce the voxels processed, and the saved object counts go from 193 to 181 nuclei and from 238 to 198 cells. All seven configurations are in Figure S10; see STAR Methods and Table S4.

The workflow integrates image preprocessing, segmentation, and quantitative feature extraction (Figure 1A). Image preprocessing (Figure 1B) includes black-reference subtraction to remove the camera offset and fixed-pattern noise, z-attenuation correction, which fits an exponential decay to each volume and channel (Figure S13), and denoising with the Cellpose3 restoration network.^7^ H2B marks nuclear chromatin and CAAX marks the plasma membrane. Following segmentation, compartment harmonization links corresponding nuclei and cells through a shared label id, allowing their fluorescence and morphological properties to be analyzed together. The resulting measurement features can be used to classify mitotic phases, while linked detections identify a mother and her daughters in a time series. Traditional CellProfiler features such as intensity, size and shape, texture, granularity, distribution, and colocalization follow CellProfiler definitions and are implemented as GPU-accelerated operations in BFS2, with the CPU-only cp_measure package as a fallback (STAR Methods).^22,23^ The resulting masks and measurements provide a common basis for downstream stages such as phenotype classification and tracking of cell divisions (Figure 1C).

Maintaining the connection between cellular measurements and their original image context also enables integrated exploration of cellular behavior. The Data Viewer brings together cellular features, tracks, and classifier predictions, allowing measurements to be examined over time or in relation to other features (Figure S12). Individual cells can be followed through their mother and daughter lineages, while growth and dose response curves, plate maps, two-dimensional PCA, UMAP^24^, PaCMAP^25^, or t-SNE^26^ projections of the measured features, and batch effects can be examined across datasets. A double-click on a data point in the data viewer opens the corresponding cell in a paired napari window allowing unexpected measurements to be inspected directly in the source image.^27^ Users can annotate phenotypes in napari and train classifiers using measured features. Reviewed masks can also be used to fine-tune the segmentation models.^28^

We next evaluated computational performance. With cropping and twofold downsampling held constant, switching inference from PyTorch to TensorRT reduced inference time 3.18-fold and total processing time 2.46-fold, while all 181 nuclear and 198 cell instances matched at an intersection-over-union (IoU) of 0.5 (Figure 1D; Table S4). Cell labels outnumber nuclear labels because some cell masks contain no nuclear mask; harmonization links each nucleus to the cell that contains it (STAR Methods). Combining 3D region of interest (ROI) cropping, twofold downsampling, and TensorRT reduced segmentation inference time for the stack from 1,542.2 s to 54.3 s, a 28.4-fold decrease (Figure 1D; Figure S10). ROI cropping and downsampling also change the masks (193 to 181 nuclei and 238 to 198 cells), so they are workflow options and not like-for-like accelerations.

BFS2 can be installed on Windows and Linux through an installer that requires no Python or command-line experience, through a script, or as a Docker image. It reads ND2, CZI, TIFF and OME-Zarr files directly, and optional readers add Leica LIF, 3i SlideBook and the more than 150 formats supported by Bio-Formats.^29^ GPU-accelerated processing requires an NVIDIA GPU with at least 8 GB of memory (STAR Methods, Getting started).

### Image contrast restoration outweighs model differences in nuclear segmentation

The critical optimization question when selecting imaging acquisition settings is often “how much nuclear signal is required for segmentation at the low irradiance levels necessary for long live-cell timelapses?” Figures 2–4 show single-timepoint confocal stacks of live, unfixed human stem-cell lumenoids expressing H2B-miRFP670nano3 in nuclei and CAAX-mGreenLantern at the plasma membrane. We used 224 mW/cm^2^ at 640 nm for 12-hour movies because during acquisition optimization we observed substantial cell death within a couple of hours of repeated imaging at approximately eightfold higher irradiance. We found that contrast restoration substantially improved nuclear segmentation at the low illumination levels required for sustained live imaging of growing lumenoids (Figure 2). Each prediction was scored against a reference segmentation, the restored cpdino masks described below, so the scores measure agreement with that reference. We used the Cellpose definition of average precision (AP) for 3D instances. At an intersection-over-union (IoU) threshold of 0.5, each one-to-one match counts as a true positive (TP), each unmatched prediction as a false positive (FP), and each unmatched reference nucleus (a nucleus in the reference masks) as a false negative (FN). The score is AP@0.5 = TP/(TP + FP + FN). This is the Cellpose matching score and not the COCO average precision. Mean AP@0.5 across the three non-reference checkpoints rose from 0.008–0.420 on raw volumes to 0.948–0.973 after restoration at low irradiance, and from 0.657–0.832 to 0.957–0.965 at 1,820 mW/cm^2^ (25 stacks per irradiance, all Holm-adjusted *P* <0.00001, Figure 2A,B). For fine-tuned Cellpose-SAM (CPSAM) at low irradiance the mean gain in AP@0.5 was 0.940 (95% confidence interval 0.923–0.958). Mean per-stack reference recall rose from 1.1% to 96.1% (Figure 2 legend; Figure 2C and D show recall by depth and CNR).

**Figure 2.**
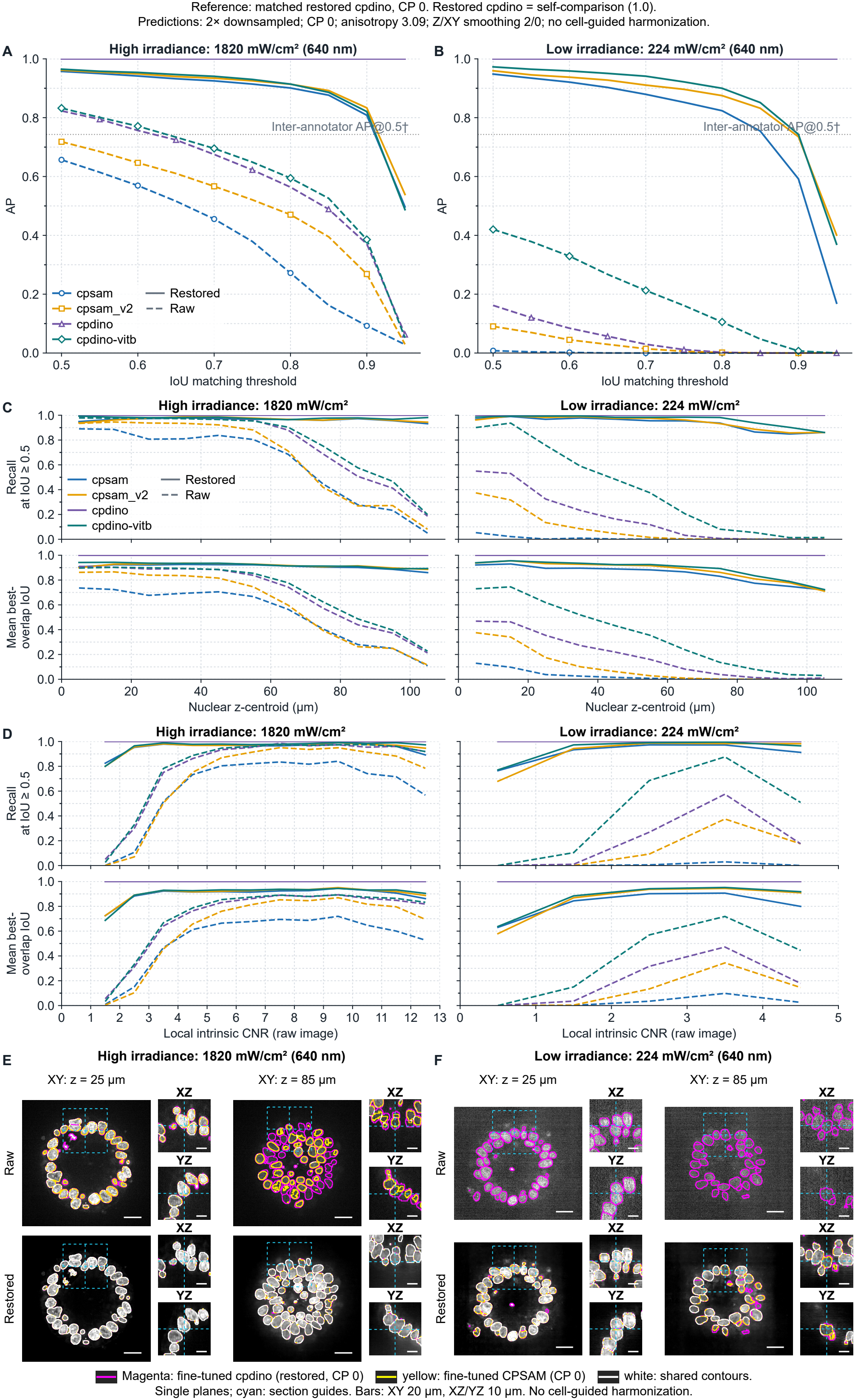
Nuclear segmentation agreement across irradiance, depth and local contrast. Four fine-tuned models use the same restored-trained checkpoints on raw and restored inputs in 25 scenes per irradiance (640 nm; 1,820 and 224 mW/cm^2^). Each scene’s restored cpdino mask is the fixed reference. Restored cpdino scores 1 by construction. Twenty-three of the 25 high-irradiance scenes supplied fine-tuning slices; the low-irradiance scenes supplied none. **(A, B)** Mean whole-volume AP versus IoU threshold, high irradiance left and low right, using one-to-one instance matching. Color, model; solid, restored input; dashed, raw. The gray dotted 0.743 line is published 2D inter-annotator AP@0.5^14^. **(C)** Reference recall at best-overlap IoU ≥0.5 and mean best-overlap IoU versus nuclear depth. Mean overlap includes misses and zero overlaps. **(D)** The same metrics versus local intrinsic CNR of the common raw H2B image. Bins require at least 30 references. For fine-tuned CPSAM at low irradiance, recall averaged over the 25 whole stacks was 1.1% on raw inputs and 96.1% after restoration. **(E, F)** High- and low-irradiance examples at 25 and 85 µm. Magenta, restored fine-tuned cpdino reference masks; yellow, fine-tuned CPSAM on the displayed input; white, coincidence. Raw/restored views share native XY/XZ/YZ coordinates. Cyan marks orthogonal details; contours are single-plane sections. Scale bars: XY, 20 µm; XZ/YZ, 10 µm. Nuclear montage and image-edge validation: Figures S2 and S3.

Complete three-dimensional human annotation of these lumenoids is impractical. Even on a simpler two-dimensional benchmark, agreement between two human annotators reached only 0.743 AP@0.5.^14^ We therefore used the segmentation produced by cpdino, the fine-tuned H2B model with the highest recall at low irradiance, which builds on the cpdino model distributed with Cellpose and its DINOv3^30^ vision-transformer backbone, as the reference for evaluating the other three model checkpoints. Following contrast restoration, these models agreed with cpdino at 0.948–0.973 (STAR Methods; Tables S1 and S2). All checkpoints were fine-tuned on restored images, which provided the highest-contrast images available for generating the best attainable 3D masks. The raw-input scores therefore reflect both lower image quality and the difference between restored training images and raw test images, and we did not evaluate checkpoints trained on raw input. Where training and test inputs were matched, in phenotype classification on fixed masks, a classifier trained on denoised input with one-quarter of the training data matched or exceeded one trained on raw input with all of it (Figure 7F,G). Three additional analyses provide independent validation of the segmentation results: human-marked membrane edges (Figure S5F,G), human-curated organoid lineages (Figure 6), and human-annotated mitotic phases (Figure 7).

Beyond improving overall segmentation accuracy, contrast restoration reduced performance differences between models. At low irradiance the range between the mean AP@0.5 values of the three non-reference checkpoints narrowed from 0.412 on raw images to 0.025 after restoration, while individual models gained 0.553–0.940 AP@0.5. At 1,820 mW/cm^2^ the range narrowed from 0.176 to 0.008, while individual models gained 0.132–0.301. Restoring the input therefore had a substantially greater effect on segmentation performance than the choice among these Cellpose checkpoints.

These improvements were also maintained across tissue depth and varying image quality. Restored predictions maintained higher reference recovery and overlap deeper within lumenoids (Figure 2C) and across the range of local contrast-to-noise ratio (CNR) present in the raw image (Figure 2D). Matched image sections show these improvements within each lumenoid (Figure 2E,F; Figure S2), and Figure S3 relates the predicted nuclear surfaces to image-intensity edges.

### Image contrast restoration improves membrane-defined whole-cell segmentation

Contrast restoration also improved whole-cell masks, whose outer boundaries must accurately follow the membrane signal even where the signal is dim (Figure 3). Across the three non-reference checkpoints, mean AP@0.5 increased from 0.898–0.905 to 0.972–0.976 at high irradiance, and from 0.836–0.840 to 0.967–0.968 at low irradiance (25 stacks per irradiance; all Holm-adjusted *P* < 0.00001; Figure 3A,B). For CPSAM at low irradiance, recall increased from 89.5% to 98.5% and mean best-overlap IoU increased from 0.740 to 0.928. These improvements held across depth and local CNR (Figure 3C to F; Figure S4). Whole-cell segmentation used both H2B and CAAX channels, with cells-by-nuclei harmonization used to reconcile cell labels with the nuclear masks (STAR Methods).

**Figure 3.**
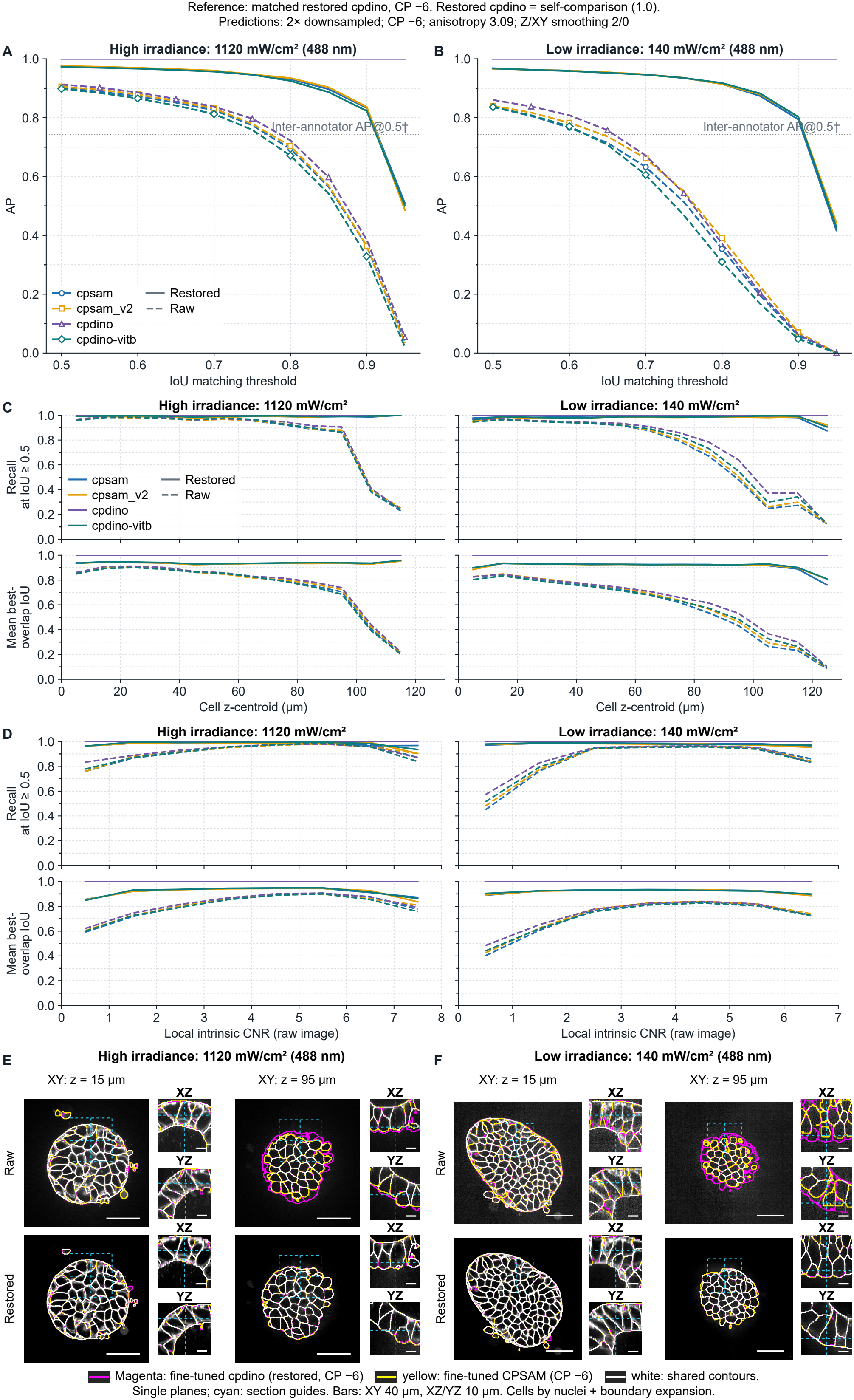
Whole-cell segmentation agreement across irradiance, depth and local contrast. Four fine-tuned models use fixed restored-trained checkpoints on composite H2B and CAAX inputs, with 25 scenes per irradiance (488 nm; 1,120 and 140 mW/cm^2^). Each scene’s restored cpdino mask is the fixed reference; its self-comparison scores 1. Twenty-three of the 25 high-irradiance scenes supplied fine-tuning slices; the low-irradiance scenes supplied none. **(A, B)** Mean whole-volume AP versus IoU threshold, high irradiance left and low right, using one-to-one matching. Color, model; solid/dashed, restored/raw input. The gray dotted 0.743 line is published 2D inter-annotator AP@0.5^14^. **(C)** Reference recall at best-overlap IoU ≥0.5 and mean best-overlap IoU versus cell depth, including misses and zeros. **(D)** The same metrics versus local intrinsic CNR of the common raw CAAX image, using the Figure 2 definition with cell regions. Bins require at least 30 references. **(E, F)** High- and low-irradiance colonies at 15 and 95 µm, with native XZ/YZ details beside each XY section. Magenta, restored cpdino reference; yellow, CPSAM on the displayed input; white, coincidence. Raw/restored views share section coordinates and colony crops, which do not affect scores. Cyan marks detail locations. Scale bars: XY, 40 µm; XZ/YZ, 10 µm. Full montage, Figure S4; cell-boundary and shape analysis, Figure S5.

To evaluate boundary accuracy independently of a model-derived reference, we compared predicted cell boundaries with human-marked membrane edges. Across 1,214 human-marked edges from 51 cell planes in eight stacks, contrast restoration reduced median per-cell boundary error by approximately 250–280 nm at low irradiance (Figure S5F,G). The edges were marked on restored images from eight previously inspected stacks, so this comparison is not a blinded, held-out test. Automated measurements of the membrane ridge and cell shape derived from the same masks are shown in Figure S5A to E.

### Denoising supplies the largest gain in the ordered preprocessing sequence

Figure 4 compares sequential ablations of each step using segmentation as the improvement metric across the four preprocessing stages: raw images, black-reference subtraction, depth-attenuation correction, and denoising, with each fine-tuned segmentation checkpoint held fixed. For low-irradiance nuclei, mean CPSAM AP@0.5 was 0.008 on raw inputs, 0.012 after black-reference subtraction, 0.027 after attenuation correction and 0.948 after denoising. Thus, denoising accounted for 97.9% of the total improvement (Figure 4B). At high irradiance, denoising also supplied the largest gain, increasing nuclear AP@0.5 from 0.740 to 0.957 (Figure 4A).

**Figure 4.**
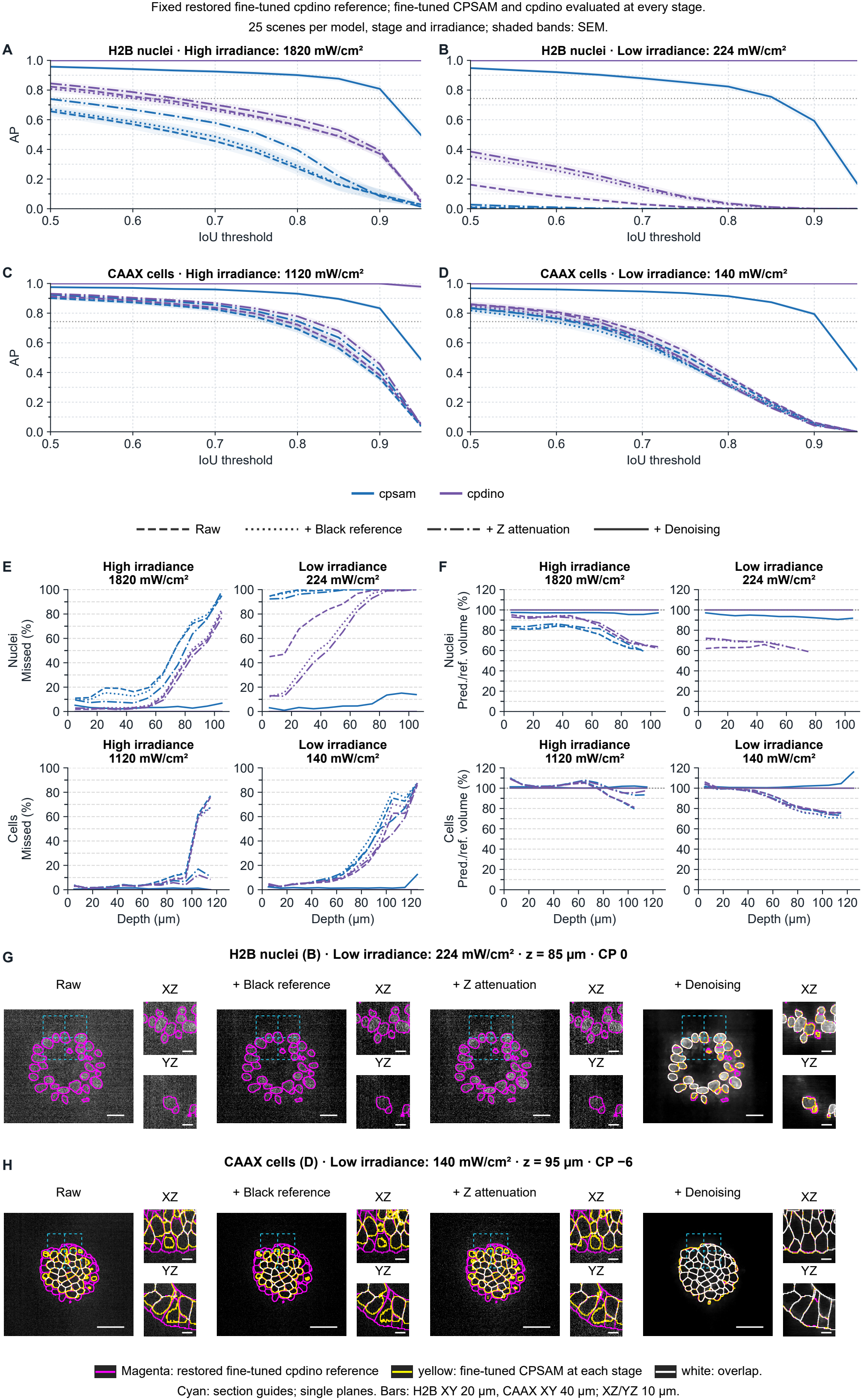
Contributions of preprocessing to nuclear and cell segmentation. Fine-tuned CPSAM and cpdino models trained on restored inputs were evaluated across four cumulative stages: raw, then adding black-reference subtraction, depth-attenuation correction (+ Z attenuation in the key) and denoising. Each comparison includes 25 paired scenes per compartment and irradiance: H2B at 1,820 and 224 mW/cm^2^ (640 nm), CAAX at 1,120 and 140 mW/cm^2^ (488 nm). **(A to D)** Nuclear (A, B) and cell (C, D) AP versus IoU threshold, with high irradiance left and low right. Lines, scene means; shading, SEM. AP uses one-to-one instance matching. The fixed reference is each scene’s restored fine-tuned cpdino output; restored cpdino is predominantly a self-comparison. The gray dotted line is published 2D inter-annotator AP@0.5 (0.743)^14^. **(E)** Percentage of reference objects lacking a prediction with best-overlap IoU ≥0.5 versus depth. **(F)** Mean predicted/reference object-volume ratio among detected references only. Values above 100% indicate larger predicted objects, not recovery of more than 100% of reference voxels. Missed references contribute to E but are excluded from F. Depth bins are 10 µm with at least 30 eligible references each; nuclei are above cells. **(G, H)** Low-irradiance H2B and CAAX examples corresponding to B and D. Yellow, stage-specific CPSAM predictions; magenta, fixed restored cpdino reference; white, coincident contours. All stages share native XY/XZ/YZ section coordinates; cyan marks locate orthogonal details in single sections, not slab projections. XY scale bars: 20 µm (H2B) and 40 µm (CAAX); XZ/YZ: 10 µm. See also Figure S6.

Cell segmentation showed the same dominant effect of denoising, although the earlier corrections did not produce a monotonic improvement. High-irradiance CPSAM AP@0.5 was 0.902, 0.902, 0.925 and 0.975 across the four preprocessing stages (Figure 4C), while low-irradiance AP@0.5 was 0.836, 0.818, 0.833 and 0.968 (Figure 4D). The steps were applied in this order because the camera offset must be removed before the multiplicative depth-attenuation correction, which would otherwise amplify it. Black-reference subtraction and attenuation correction changed AP little, and denoising accounted for nearly all of the gain.

A missed object contributes no volume, track, or phenotype observed in downstream analyses. Figure 4E shows the fraction of reference objects missed across tissue depth, and Figure 4F shows the predicted-to-reference volume ratio for detected objects. Examples follow the same objects through all four preprocessing steps (Figure 4G,H; Figure S6).

### BFS2 improves retrieval of cell divisions in a live lumenoid

BFS2 recovered all 106 confirmed divisions in a 200-frame lattice light-sheet movie of a live H2B-labeled hiPSC lumenoid (AICS-0061), with one false-positive call. In comparison, HOCT, run with its general_v1 model and the SCIP solver on the same restored images and initial segmentation masks, recovered 75 divisions and made 82 false-positive calls (Figure 5B and C).^21^ Division-event precision, recall and F1 were 0.991, 1.000 and 0.995 for BFS2, compared with 0.478, 0.708 and 0.570 for HOCT (Figure 5E; Table S3). The reference set was established by human review of every division event proposed by either tracker, identifying 106 confirmed divisions and 89 non-division windows. Separately from the division and non-division checks, we reviewed cell identities in 17 further cases, covering daughter-cell identities, segmentation errors and beads linked as mitotic daughters. BFS2 passed 17 of 17, whereas HOCT passed 6 of 17 (Figure 5B).

**Figure 5.**
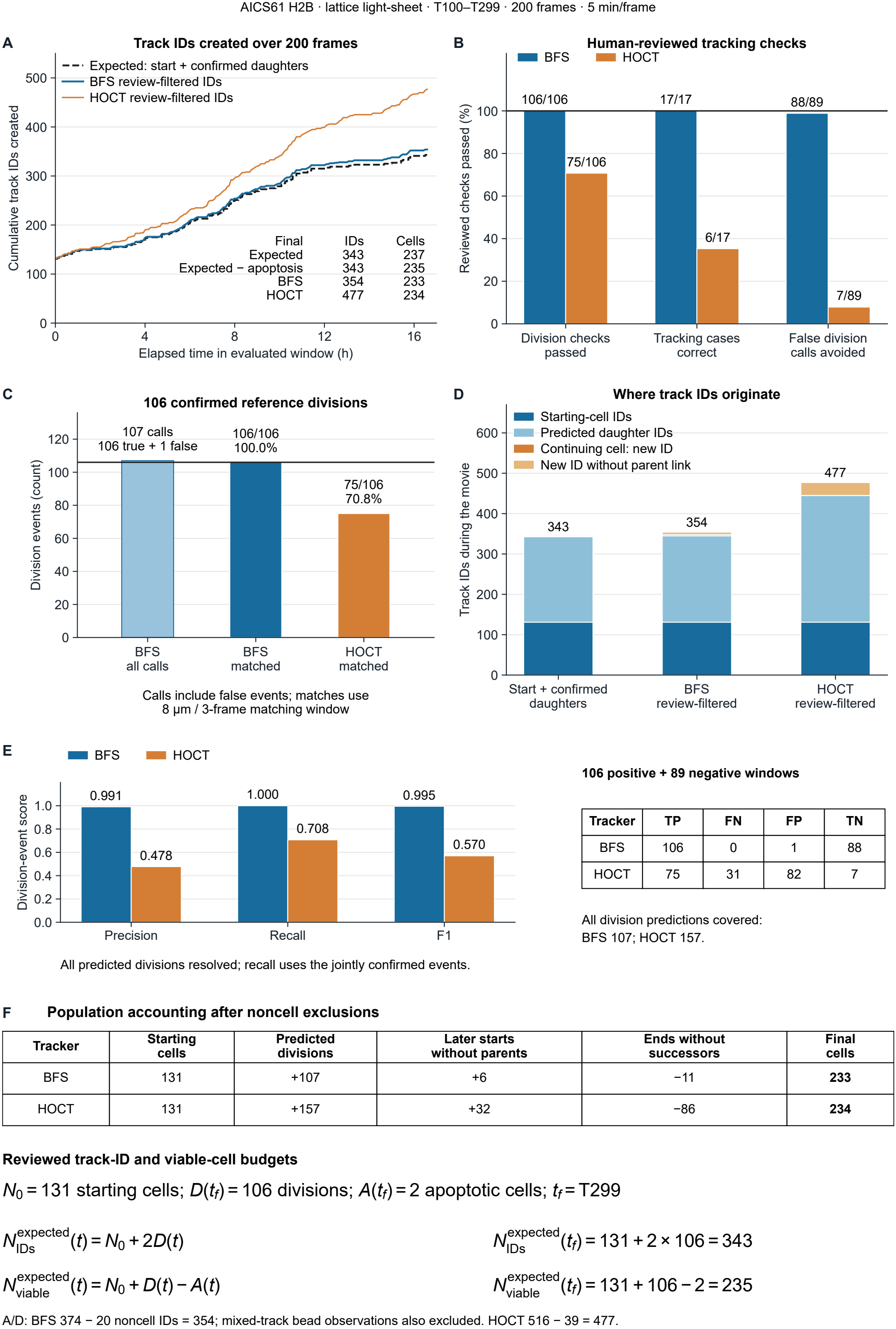
Lattice light-sheet tracking assessed by human review and lineage accounting. BFS2 and HOCT were evaluated on one H2B-labeled AICS-0061 hiPSC colony (T100 to T299; 200 frames configured at 5-min intervals, measured mean 309.5 s). The joint reference contains 106 confirmed divisions and 89 reviewed non-division windows. **(A)** Cumulative output IDs and final cell counts after confirmed noncell exclusions: BFS2 retains 354 IDs and HOCT 477. IDs represent trajectory segments, not necessarily distinct cells. The reviewed-event budgets are 131+2 × 106 =343 IDs and 131+106 =237 cells; subtracting two confirmed apoptotic deaths gives 131+106−2=235 viable cells. **(B)** Passed division, identity/follow-up and non-division checks (106, 17 and 89 cases). Follow-up checks are replayed after noncell exclusions: BFS2 passes 17/17 and HOCT 6/17. **(C)** BFS2 division calls (pale blue) and matched reference events. BFS2 makes 107 calls, including one false positive, and matches 106/106 events; HOCT matches 75/106. The horizontal line marks the reference total. **(D)** IDs grouped by lineage origin; fragmentation and identity errors remain counted. **(E)** Division-event precision, recall and F1 with confusion counts: BFS2, 0.9907/1.0000/0.9953; HOCT, 0.4777/0.7075/0.5703. **(F)** Endpoint accounting: starting cells, predicted divisions and later parentless starts, minus ends without successors. BFS2 gives 131 +107 +6 − 11 = 233; HOCT gives 137 +157 +32 − 86 =234. Terminal ends include apoptosis and tracking or segmentation errors, so similar final counts need not imply similar lineages.

Final cell counts alone could not distinguish the tracking results. Although BFS2 and HOCT retained 354 and 477 trajectory IDs, respectively, they ended with similar numbers of cells: 233 and 234 cells (Figure 5A, D and F). Starting from 131 cells, with 106 confirmed divisions and two confirmed apoptotic deaths, the expected endpoint was 131+106 −2=235 viable cells. Human review confirmed that no other cells entered or left the imaging volume. The accounting in Figure 5F shows how different tracking errors can offset one another, producing similar final cell counts despite substantial differences in tracking accuracy. On public benchmark data, BFS2 either matched or exceeded HOCT. We compared both trackers on 38 Cell Tracking Challenge (CTC) training sequences^31,32^ using identical detections; 32 sequences came from datasets used to train HOCT. BFS2 scored higher on 19, equal on 13 and lower on six, based on the challenge linking accuracy and biological score (CLB, mean scores of 0.9357 for BFS2 and 0.9320 for HOCT; Figure S7A, B and E).^33^ Across the 18 three-dimensional sequences, BFS2 scored higher on 10, tied on seven, and scored lower on one (mean 0.9516 and 0.9448, respectively). These sequences informed the tuning of both trackers and are distinct from the hidden-test ranking; published hidden-test rankings are shown separately (Figure S7C and D).^34^

### Near-identical detection scores hide large differences in organoid lineage recovery

As a case study on one organoid, Figure 6 evaluates whether similar detection accuracy translates into accurate lineage history as a single-cell-derived mouse intestinal organoid grows. We compared BFS2 and HOCT using both raw and denoised inputs across a 600-frame dual-view detection and dual-sided illumination light-sheet movie (Figure 6A). The analysis used a single Cellpose-SAM checkpoint fine-tuned within BFS2 on 18 hand-corrected frames, HOCT’s default tracking model, and human-corrected masks and human-annotated lineages as the reference (STAR Methods). Figure 6B shows the raw and denoised inputs with their masks; at T14 the denoised arms recover all five annotated nuclei and the raw arms four.

**Figure 6.**
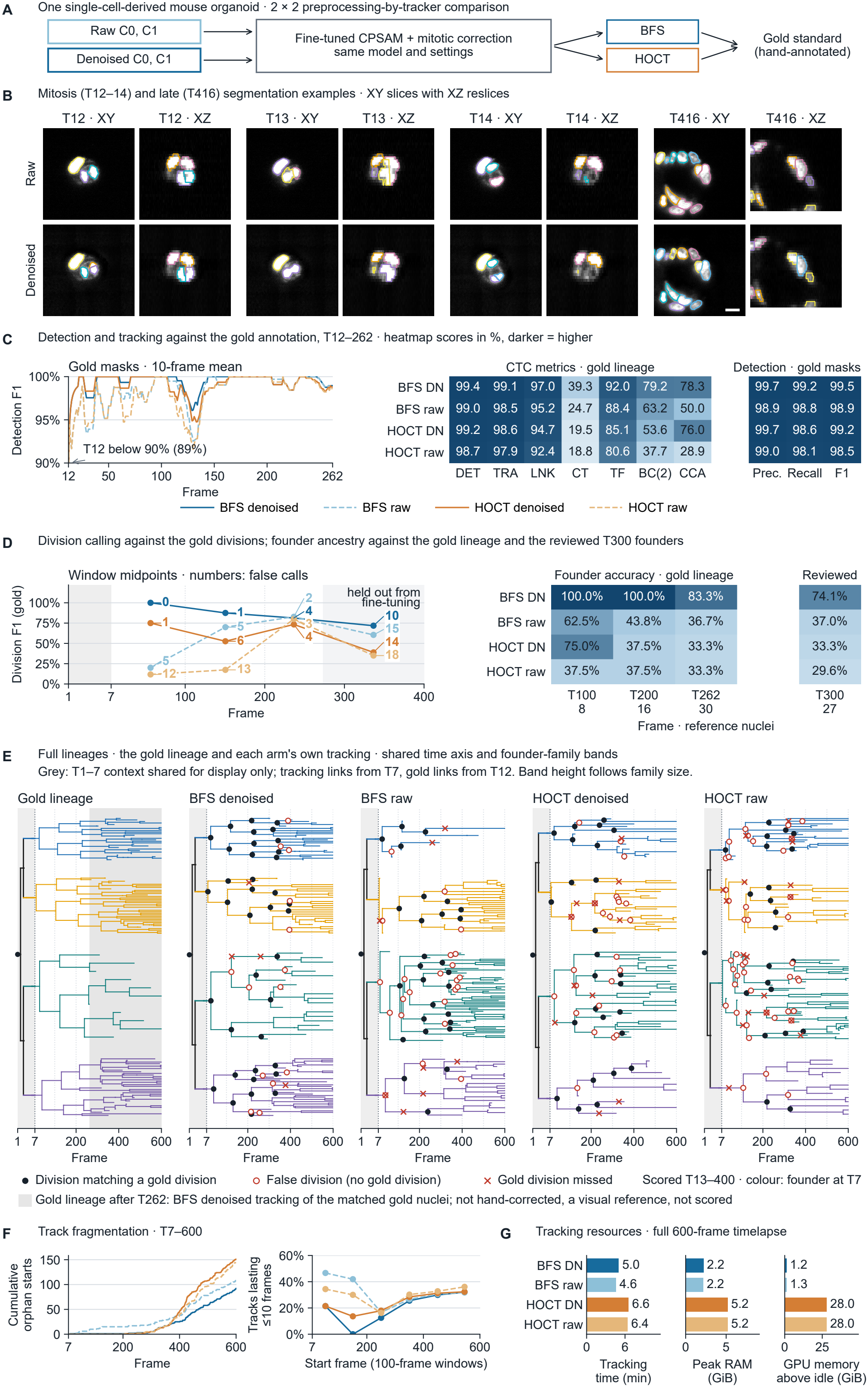
Preprocessing, division calling and lineage reconstruction in a single-cell-derived mouse intestinal organoid. Raw and denoised z stacks of one organoid were segmented by one fine-tuned Cellpose-SAM model with mitotic mask correction and tracked with BFS2 or HOCT. BFS2 used a tracking profile set for mouse organoid nuclei; HOCT used its default model and the SCIP solver. The gold masks are human-corrected denoised-arm masks. Panels C to E are scored against hand annotation: gold masks (T12–T262), gold divisions (T13–T400), the gold lineage linking them, and founders reviewed at T300. **(A)** The 2 × 2 comparison. **(B)** Paired XY slices and XZ reslices of the raw and denoised inputs with mask outlines, during a mitosis (T12–T14) and late in the movie (T416). At T14 the denoised arms recover all five annotated nuclei and the raw arms four. Scale bar, 10 µm; all views share it. **(C)** Left, detection F1 against the gold masks per frame (trailing 10-frame mean; the axis starts at 90%). The dip near T125 coincides with the division round from 8 to 16 nuclei; with 11 to 15 nuclei per frame, one missed nucleus lowers F1 by 3 to 5 points. Right, CTC metrics against the gold lineage and detection precision, recall and F1 against the gold masks, T12–T262, in percent; darker cells are higher scores. **(D)** Left, division F1 at the midpoint of each window (T13–T100, T101–T200, T201–T272 and T273–T400), each point labeled with its number of false calls; the shaded T273–T400 window contains 15 eligible reference divisions after exclusions around three segmentation-training frames (T316, T323 and T350) that lie inside it. Right, founder accuracy against the gold lineage at T100, T200 and T262 and against the reviewed T300 founders, with the number of reference nuclei under each frame. **(E)** Lineage trees on a shared time axis and shared founder-family bands: the gold lineage, then each arm’s own tracking. Filled marks match a gold division, open marks are false calls and crosses are gold divisions the arm missed (scored T13–T400); line color is the founder at T7. After T262 (shaded) the gold tree continues with BFS2 denoised tracking, not hand-corrected and not scored; T1 to T7 (gray) is shared display context. **(F)** Cumulative orphan starts, and the fraction of tracks lasting at most 10 frames by the 100-frame window in which the track starts. **(G)** Tracking time, peak RAM and GPU memory above idle for the full 600-frame timelapse. In C, D, F and G, BFS2 is blue and HOCT orange; raw-input arms are lighter and dashed.

Detection F1 scores, calculated on the masks each tracker wrote, were similar across all four conditions, ranging from 0.985 to 0.995, yet their lineage results differed substantially (Figure 6C). Within the annotated interval T12–T262, denoised-input BFS2 had the highest score on every reported CTC metric, with tracking accuracy (TRA) of 0.991 and branching correctness (BC(2), the division F1 with a two-frame timing tolerance) of 0.79. The corresponding TRA and BC(2) values were 0.985 and 0.63 for raw-input BFS2, 0.986 and 0.54 for denoised-input HOCT, and 0.979 and 0.38 for raw-input HOCT. Division-event F1 was 0.86 for denoised-input BFS2, compared with 0.68 for raw-input BFS2, 0.67 for denoised-input HOCT, and 0.43 for raw-input HOCT (Figure 6D). In the later interval (T273–T400), the corresponding values were 0.72, 0.60, 0.39 and 0.35. Three segmentation fine-tuning frames lie inside this interval, and divisions within two frames of them are excluded. Thus, despite the nearly identical detection scores, the four conditions differed considerably in their ability to recover cell divisions.

These differences also accumulated in the inferred ancestry of surviving cells. Among the same 30 nuclei at T262, denoised-input BFS2 assigned the correct founder to 25, compared with 11 for raw-input BFS2 and 10 for each HOCT condition (Figure 6D). The lineage trees show where the four inferred histories diverge (Figure 6E), and Figure 6F and G report track continuity and the computing cost of each analysis.

Detection and lineage were scored from cell centroids because the curated reference was derived from denoised predictions. This dataset has an axial-to-lateral sampling ratio of approximately 8:1, compared with 1:1 for the isotropic lattice light-sheet and approximately 3:1 for the spinning-disk confocal datasets. Merged segmentation masks contributed to the remaining tracking errors which make it difficult to resolve individual cells and ultimately set the upper limit of tracking accuracy achievable with this coarsely z-sampled dataset.

### Denoising improves mitotic-phase classification on fixed masks

Denoising also improved phenotype classification using features extracted from the same segmented nuclei (Figure 7). We trained one random-forest classifier per cumulative preprocessing stage on the same 1,890 annotated nuclei, including 502 in prophase through telophase, and scored performance using scene-grouped cross-validation. All stages were evaluated on the same masks, which had been segmented from the denoised images, so these comparisons isolate the effect of image preprocessing on classification from any change in segmentation. Features derived from the shared masks (nuclear size, shape, position and edge intensity) were therefore identical at every stage and could not reflect differences in image preprocessing. These mask-derived features nonetheless accounted for 51–68% of feature importance in classifiers trained on all features (Figure 7D). With them included, mitotic AUROC stayed between 0.991 and 0.995 at every stage (Figure 7A, filled symbols) because the shared segmentation alone already separated most mitotic nuclei from interphase nuclei. We therefore excluded mask-derived features and compared stages using intensity and texture features, which are recomputed from the image at each stage. Denoising also shifted how the all-feature model weighted its inputs. The share of importance carried by texture features rose from 27% to 46%, indicating that the denoised images contained phenotype information that rivaled mask geometry (Figure 7D).

**Figure 7.**
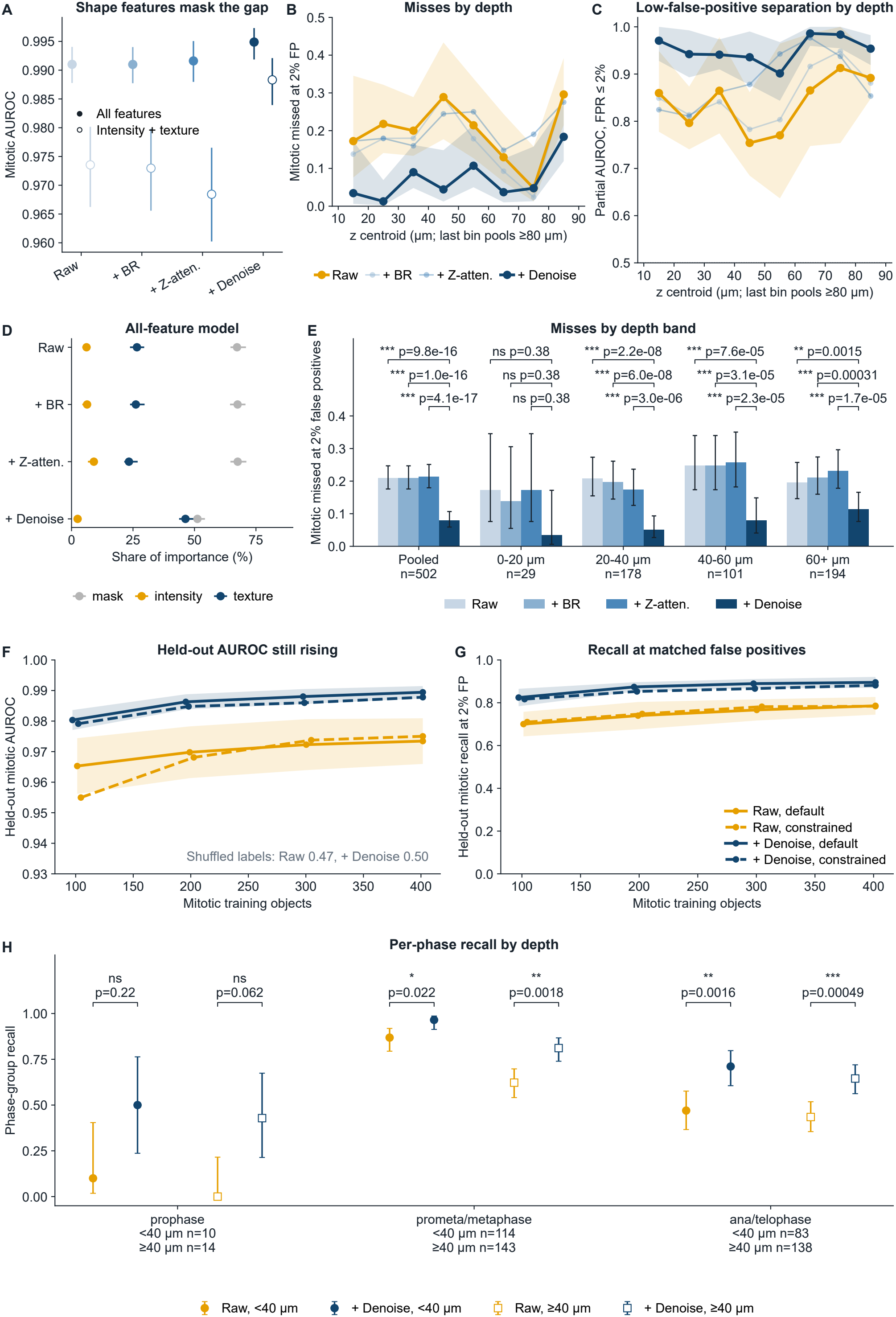
Denoising improves mitotic-phase classification on fixed masks. One random forest per cumulative preprocessing stage (raw; + BR, black-reference subtraction; + Z-atten., depth-attenuation correction; + Denoise, denoising) was trained on the same 1,890 nuclei of plate 3500008816 (502 mitotic, prophase to telophase) and scored by scene-grouped fivefold cross-validation repeated five times. All stages are measured in masks segmented from the denoised stage; features of mask size, shape, position and edge intensity were removed in B, C and E to H. **(A)** Mitotic AUROC per stage, all features and intensity and texture only, with 95% bootstrap intervals over objects. **(B)** Fraction of mitoses missed in 10 µm depth bins at each stage’s 2% false-positive threshold, with 95% Wilson intervals. **(C)** Standardized partial AUROC (false-positive rates up to 2%) within each depth bin, with 95% bootstrap intervals; chance is 0.5. **(D)** Random-forest importance by feature family for the all-feature models, with 95% intervals over 30 bootstrap refits. **(E)** Miss rate pooled over depth and in 20 µm depth bands at the threshold of B, with 95% Wilson intervals; n is the number of mitotic objects per band. Brackets compare each stage with + Denoise on the same mitoses (object-level exact McNemar test, Holm-adjusted; *** p < 0.001, ** p < 0.01, ns p ≥ 0.05). **(F, G)** Held-out AUROC and mitotic recall against the number of mitotic training objects, raw and + Denoise, default forest (solid) and `min_samples_leaf=3` (dashed); shading is an approximate 95% interval and the shuffled-label control is printed in F. **(H)** Recall per phase group shallower and deeper than 40 µm, raw and + Denoise, with 95% Wilson intervals and object-level Holm-adjusted exact McNemar tests (* p < 0.05). Apoptotic objects are excluded from B, C and E. Intervals and tests are object-level; nuclei cluster within scenes, and scene-level bootstrap intervals are reported in the text and STAR Methods.

Using intensity and texture features, mitotic AUROC was 0.974 on raw images, 0.973 after black-reference subtraction, 0.968 after attenuation correction and 0.988 after denoising (Figure 7A, open symbols). The improvement over raw input persisted when whole scenes were resampled, with a difference of 0.015 (95% scene-level bootstrap interval 0.003–0.034). Across all seven classes, macro-F1 rose from 0.435 to 0.622. This indicates that denoising improved discrimination among the individual phase classes, not only the binary separation of mitotic from interphase nuclei.

The largest practical difference was in the fraction of mitoses missed. At thresholds set independently for each stage to give a 2% false-positive rate, the denoised classifier missed 8.0% of mitoses, compared with 20.9% on raw input, 20.9% after black-reference subtraction and 21.3% after attenuation correction (Figure 7E). When whole scenes were resampled, the reduction was 13.3 percentage points relative to the attenuation-corrected stage (95% interval 2.1 to 29.8) and 12.9 points relative to raw input (95% interval −1.4 to 34.1). The lower bound of the second interval falls just below zero, reflecting the limited number of scenes. The denoised stage had the lowest pooled miss rate in all 18 retained annotation versions (STAR Methods).

The advantage held across imaging depth. In 10 µm depth bins, the denoised classifier missed fewer mitoses than the raw-input classifier at every depth except 70–80 µm, where both missed 4.8%. In the deepest bin it missed 18.4% compared with 29.6% (Figure 7B). In 20 µm bands it missed 5.1% compared with 20.8% at 20–40 µm, 7.9% compared with 24.8% at 40–60 µm, and 11.3% compared with 19.6% beyond 60 µm. Each of these reductions was significant in nucleus-level paired tests (Figure 7E), although scene-level intervals for the individual bands were wide and reached or crossed zero (STAR Methods). The shallowest band (0–20 µm, n = 29) showed the same direction but contained too few mitoses for a significant difference. Partial AUROC, which measures how well a classifier ranks mitoses when false positives are held to 2% or less, was higher after denoising than on raw input in every depth bin. It ranged from 0.90 to 0.99 after denoising and from 0.75 to 0.91 on raw input, with the largest gap at 40–50 µm (0.94 compared with 0.75; Figure 7C). Recall improved most for the later mitotic phases (Figure 7H). Prometaphase/metaphase recall increased from 87% to 96% at depths shallower than 40 µm and from 62% to 81% deeper in the sample. Anaphase/telophase recall increased from 47% to 71% shallower than 40 µm and from 43% to 64% deeper. Prophase recall also rose, but with only 10 and 14 prophase nuclei in the two depth groups, these differences were not significant after correction for multiple comparisons.

Denoising also reduced the annotation needed to reach a given classification performance. When trained on one-quarter of the available training data in each fold (approximately 100 mitoses), the denoised classifier reached a held-out AUROC of 0.980 and a mitotic recall of 0.82 at a 2% false-positive rate. This matched or exceeded the raw-input classifier trained on all available data in each fold (about 400 mitoses), which reached an AUROC of 0.973 and a recall of 0.79 (Figure 7F, G). With shuffled labels, AUROC fell to 0.47 for raw input and 0.50 after denoising, confirming that the classifiers were not exploiting structure unrelated to phase (Figure 7F).

### Streaming takes segmentation to a teravoxel and tracking past a million nuclei per frame

Band-streamed execution from a solid-state drive (SSD) allowed BFS2 to process image volumes beyond the memory limits of conventional in-memory workflows (Figure S14A; Figure S9). These runs demonstrate out-of-core streaming on repeated content and not segmentation of new biological content at that scale. The test inputs were built by tiling one restored H2B lattice light-sheet timepoint side by side in XY, giving 8 copies at 5.5 gigavoxels (Gvox), 512 copies at 353.5 Gvox and 1,536 copies at 1,060.6 Gvox (STAR Methods). On a workstation with a 48 GB GPU, the in-memory baseline completed the 5.5-Gvox input and failed at 11.0 and 22.1 Gvox because of Cellpose GPU and host-memory limits. In contrast, BFS2’s out-of-core workflow, which processes bounded bands and stores intermediate results on a scratch SSD, completed the 353.5-Gvox input (64 times larger) on the same workstation in 10.8 h, including mask saving. This run processed 103,044 nuclei with a peak GPU memory use of 8.87 GiB. On a single NVIDIA H200 GPU, BFS2 completed the 1,060.6-Gvox input (1.06 teravoxels; 300,945 nuclei) in 44.7 h with a peak GPU memory of 3.28 GiB (Table S4). These workloads required substantial scratch storage, 928 GiB and 2,716 GiB, respectively. Across all 149 smaller matched comparisons, out-of-core masks were byte-identical to their in-memory baselines.

Tracking presents a different scaling challenge, involving the number of objects and their associations across time (Figure S14B; Figure S8). On computer-generated ten-frame series of synthetic nuclei (3.5 µm radius, packed to 25% of the volume) with generated ground-truth lineages (STAR Methods), BFS2 tracked up to 1,064,500 nuclei per frame, requiring 895 s per frame, 112.8 GiB of host memory, and 6.8 GiB of GPU memory. Tracking accuracy (TRA), linking accuracy (LNK), and biological score BIO(0) were 1.000, 0.9999 and 0.946, respectively. In comparison, HOCT exhausted the 48 GB GPU on the smallest synthetic series, containing about 50,000 nuclei per frame (Figure S8M to P). On tiled detections from the public Fluo-N3DH-CE sequence, tracked with the images supplied, BFS2 completed series of up to 144,800 nuclei per frame; the next series, at 208,512 nuclei per frame, reached the 90% GPU allocation cap (Figure S8A to I). Out-of-core tracking also processed three synthetic one-teravoxel frames of up to 1,003,200 objects each in 4.0 h. Average per-tile track and parent-link counts in the tiled runs matched those of the single tile tracked alone (Figure S8J to L).

Together, these benchmarks demonstrate that BFS2 can segment a teravoxel-scale volume on a single H200 GPU and track more than one million nuclei per frame on a single workstation GPU, while maintaining agreement with in-memory processing or independently tracked tiles in controlled comparisons. Although these workloads used tiled experimental images and synthetic nuclei, they establish the computational capacity needed to support large-scale light-sheet processing workflows typical of in-toto imaging experiments.

## Discussion

A live-cell acquisition becomes quantitative biology only when its images, cell identities, measurements, and processing decisions can be examined together. The practical test of a live-cell workflow is whether a measurement can be traced back to the image, the cell, and the trajectory that produced it. BFS2 brings these elements into a single project that a biologist can configure through a graphical interface and rerun unchanged at scale. The experiments here test three requirements of such a workflow, namely recovering objects from dim images, preserving their lineage histories, and processing datasets that exceed workstation memory.

Image preprocessing had the largest effect where the available light made segmentation most difficult. At low irradiance, fine-tuned CPSAM nuclear AP@0.5 increased from 0.008 to 0.948, differences among models nearly vanished, and denoising supplied nearly all the gain. Cell boundaries predicted from restored input also lay closer to human-marked membrane edges. Both comparisons rest on restored images. The reference masks were segmented from them by checkpoints fine-tuned on restored input, and the membrane edges could be traced reliably only on them. These comparisons therefore show consistency with what restoration makes visible, and they do not separate the effect of image quality from the match between training and test images (see Limitations of the study). Phenotype classification on fixed masks provides a test in which boundary placement cannot differ between preprocessing stages. At a 2% false-positive rate, pooled missed mitoses fell from 21.3% after attenuation correction (20.9% on raw input) to 8.0% after denoising, and a denoised classifier trained on a quarter of the annotations matched or exceeded a raw-input classifier trained on the full annotation set. These results extend the contributions of CARE, Noise2Void, DenoiSeg, and Cellpose3 from improving image appearance to downstream measurement, and they indicate that image preprocessing deserves explicit evaluation alongside segmentation model choice.^4–7,35,36^ For the experimentalist, an acquisition gentle enough to support sustained live imaging can still provide sufficient information for segmentation and phenotype classification.^1,2^

Recovering objects is only the first requirement for analyzing a time series. BFS2 recovered all 106 reviewed divisions in the lattice light-sheet movie with one false-positive call, and it matched or slightly exceeded HOCT on 38 public CTC training sequences, 32 of them from datasets used to train HOCT (mean CLB 0.936 against 0.932). In the organoid, denoised-input BFS2 assigned 25 of 30 nuclei to the correct founder, compared with at most 11 for the other three conditions, which included BFS2 on raw input.^21,34,37^ The organoid analysis also shows why detection scores are an incomplete measure. Four tracking conditions with detection F1 of 0.985–0.995 produced division-event F1 of 0.43–0.86. Detection scores alone do not establish whether the same cells and their descendants are being followed correctly. The same dataset suggests that axial sampling anisotropy can limit tracking performance as much as the tracking algorithm does. With axial sampling approximately eight times coarser than lateral sampling, merged masks contributed to the remaining tracking errors. Contrast and axial sampling therefore remain limits on lineage analysis that software does not remove.

A useful analysis must also finish and preserve its outputs. Streaming traded scarce GPU and host memory for much less costly SSD scratch disk storage. On one workstation, a 353.5-Gvox tiled input was segmented after the in-memory route reached its GPU cap at 11.0 Gvox, and on a single H200 GPU the tiled input reached 1.06 teravoxels. In a separate ten-frame synthetic workload, tracking on a single RTX PRO 5000 workstation GPU exceeded one million nuclei per frame. In 149 smaller matched comparisons, out-of-core segmentation produced masks that were byte-identical to their in-memory baselines. Partitioned processing and lineage curation are also central to Ultrack, ELEPHANT, Mastodon, and u-Segment3D.^37–40^ BFS2 extends segmentation and tracking to these scales on tiled experimental imagery and synthetic nuclei, and each run reports its input size, hardware, runtime, resource usage, and output consistency.

Integration determines how these results can be used. CellProfiler and ilastik established accessible approaches to image measurement and machine learning, while TrackMate, µSAM, Nellie, Cell-ACDC, and LSTree provide complementary capabilities for segmentation, tracking, and review.^17,18,41–48^ Workflow systems such as Arkitekt and Distributed-Something address orchestration across computing resources.^49,50^ BFS2 connects these analytical tasks through shared object identities and processing records (Table S5). The transition from interactive inspection to repeated execution is thereby explicit, which matters most when a segmentation or tracking error would otherwise be mistaken for a biological change.

Because it is not always feasible to have fluorescent membrane and nuclear reporters in a cell line, we explored using BFS2 with label-free workflows (Figure S1, Methods). The same project structure carries analyses beyond dual-reporter lines through in silico label-free prediction, which can infer organelles and cellular compartments from brightfield and other transmitted-light images.^51^ BFS2 predicts nuclear and whole-cell channels from a suitable 3D brightfield acquisition and converts them into 3D instance masks for measurement and tracking. As a result, any singly edited Allen Cell Collection line generated over the past decade can now enter the same quantitative workflow with 3D nuclear and whole-cell instance segmentation, which leaves the fluorescence channel for each line’s tagged protein and avoids the cumulative phototoxicity of a second or third excitation wavelength needed to define the cell compartments (Figure S1).^52,53^ In our four-volume evaluation, the nuclear predictor recovered nearly all shallow interphase nuclei and fewer mitotic nuclei (STAR Methods). The current label-free models are well suited for instance cell segmentation, but often require fine-tuning when the microscope objective or z-sampling changes. Checking predicted masks against a fluorescence reference is therefore recommended, and fine-tuning new models is fully supported within BFS2.

The software release also includes an optional natural-language assistant intended to lower the barrier to configuring complex workflows without replacing biological or microscopy expertise (Table S5).^54,55^ Operating through constrained, inspectable, and reversible BFS2 tools, the recorded assistant session identified that the lattice project required its input folder, corrected the setting to pass pre-run checks, and reused a saved instruction in a second project to read the frame interval from image metadata (Figure S11; Video S1). BFS2 is open source, installs without programming experience, and is supported by public documentation, example recipes, and an issue tracker. Raw datasets, training-parameter CSVs, scoring tables, and figure builders will accompany the public release so that other laboratories can reproduce these benchmarks and adapt the workflow to their own imaging conditions and dataset processing needs.

The results reported here come from hiPSC lumenoids imaged on a spinning-disk confocal microscope, two light-sheet movies, public tracking sequences, and tiled or synthetic inputs at the largest scales. Other specimens, labels, and instruments will need their own validation to customize workflows. Once black-reference subtraction and depth-attenuation correction equalize signal intensity across depth in these low-irradiance 3D lumenoids, denoising is all you need to unlock the largest gains in segmentation and downstream classification. Together these steps enable gentle live-cell imaging that satisfies the dual goals of reliable quantification and minimal phototoxicity.

### Limitations of the study

The overlap benchmarks measure agreement with model-derived references generated using restored cpdino segmentations, rather than whole-volume human ground truth. The human-marked membrane edges validate mask boundaries on sampled native XY planes and therefore do not provide complete 3D validation. The automated membrane-ridge measurements (Figure S5A to E) were not themselves compared with those human-marked edges, so they describe mask placement relative to the ridge estimate and are not interpreted as boundary accuracy. The lattice light-sheet movie also contains fiducial beads for stage-drift calibration. BFS2’s bead filter prevents these beads from being linked as mitotic daughters, a failure mode that accounts for about one-quarter of HOCT’s false division calls in this dataset (20 of 82). Thus, part of the difference between the trackers reflects their handling of this specific source of error. The largest segmentation and tracking benchmarks use tiled experimental images or synthetic nuclei. They establish computational capacity and agreement under controlled conditions, but do not yet demonstrate equivalent performance on intact, teravoxel-scale biological specimens. No segmentation model outside the Cellpose 4 family and no denoiser other than Cellpose3 was benchmarked, so the agreement among models is limited to the SAM and DINO vision-transformer backbones tested. The division reference for the lattice movie pools events proposed by the two trackers, 105 of 106 by BFS2, so recall is relative to the reviewed events and a division missed by both trackers would be absent. The corrective tracking steps were developed on that movie while HOCT ran with its default model, and the contribution of individual tracking components was not isolated. The organoid comparison is a case study on one organoid.

## Supporting information

Membrane Perimeter

Supp Tables Details

## Resource availability

### Lead contacts

Requests for further information and resources should be directed to, and will be fulfilled by, the lead contact, Derek Thirstrup. Requests concerning cell lines and data access may also be sent to Kate White.

### Materials availability

Allen Cell Collection lines are distributed through the Coriell Institute catalog. Requests concerning the study-specific dual-reporter line should be directed to the lead contact until its catalog entry is available.

### Data and code availability

- BFS2 source code, installers, container images and documentation are released under the BSD-3-Clause license at the BFS2 repository and will be made public on publication; the release used in this study is archived with the DOI listed in the key resources table. The lead contact maintains the software and handles requests through the repository’s issue tracker.
- Raw Nikon acquisitions and their black-reference recordings are public, and each file’s AWS S3 URL is listed in the figure repository. Derived data are archived at the Allen Institute and will be made public on publication. https://app.quilt.bio/b/allencell/tree/aics/bfs2_segmentation_tracking_datasets/
- Figure code, analysis tables and provenance are in the bfs-paper-figures repository; every display item can be rebuilt from its committed tables without a GPU (STAR Methods).
- Any additional information required to reanalyze the data reported in this paper is available from the lead contact upon request.

## Acknowledgments

The mouse intestinal organoid dataset was provided by the Liberali group at ETH Zurich. This research was supported by the Allen Institute, founded by Jody Allen (chair and cofounder of Allen Family Philanthropies) and the late Paul G. Allen (investor, philanthropist, and cofounder of Microsoft). K.L.W. was supported by the National Institute of General Medical Sciences of the National Institutes of Health under award R35GM154893. P.L. was supported by the Swiss National Foundation under awards SNSF 310030_208162, SNSF ERC TMCG-3_223263.

## Author contributions

Conceptualization, D.J.T.; writing (original draft), D.J.T.; writing (review and editing), D.J.T., S.M., A.K., A.J., M.V. and K.W.; methodology, D.J.T. and S.M.; resources (cell-line generation), J.M.; generation of organoid data and preprocessing, Z.N, M.H, P.L.; generation of lumenoid data C.W, J.Y., R.D., S.Y., M.H.; data curation, D.J.T., M.H., R.D. and S.Y.; formal analysis, D.J.T.; validation, D.J.T., A.K. and S.M.; program management, A.J.; project administration, K.W., M.V.; software, D.J.T. and S.M.; supervision, K.W.

## Declaration of generative AI and AI-assisted technologies in the manuscript preparation process

During the preparation of this work Claude (Anthropic) was used to assist with copy-editing the text and to validate all reported quantitative statements against the figure-regeneration measurements and processing provenance tables. After using this tool, the authors reviewed the content and take full responsibility for the content of the published article.

## STAR Methods

Key resources table

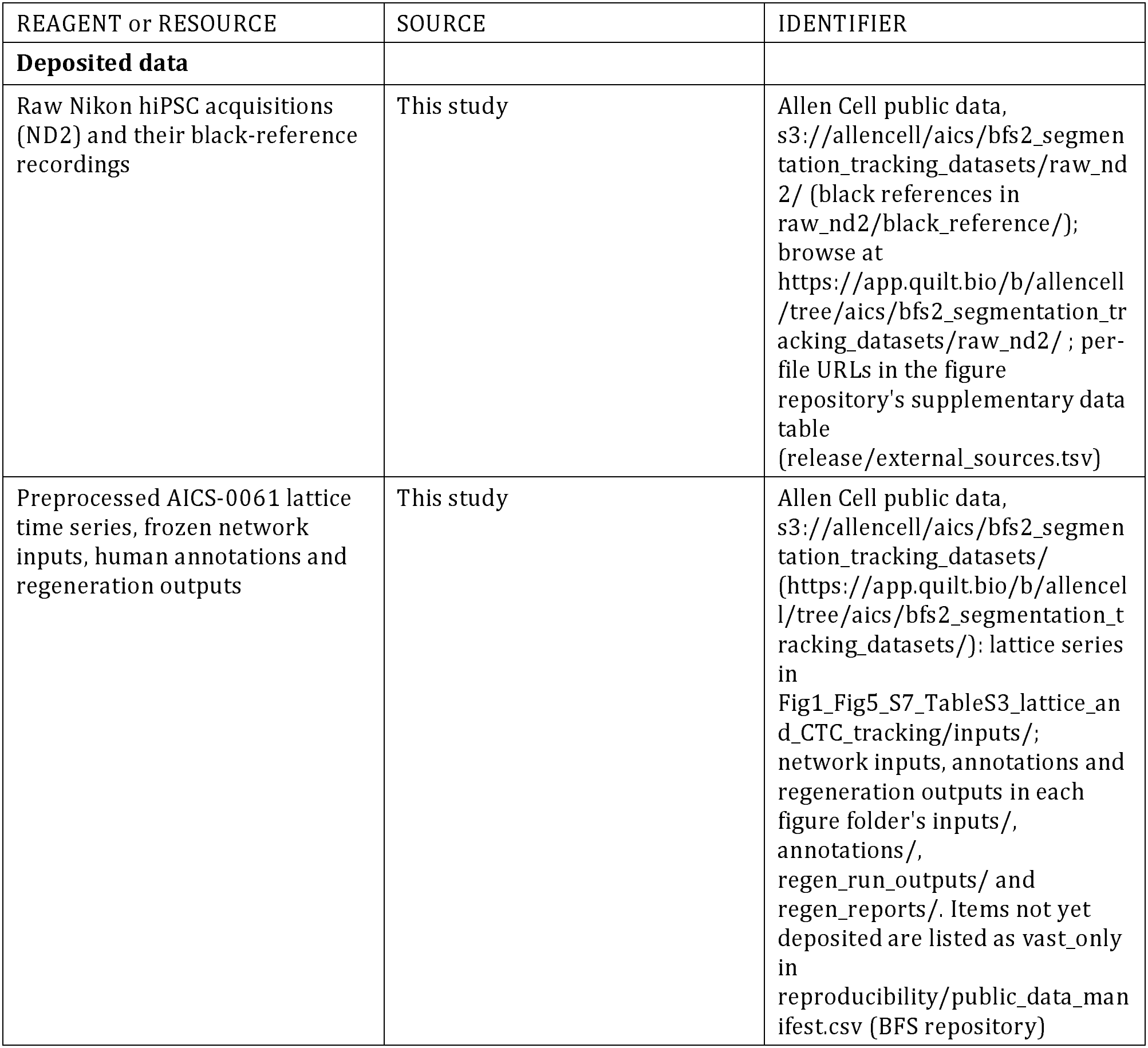
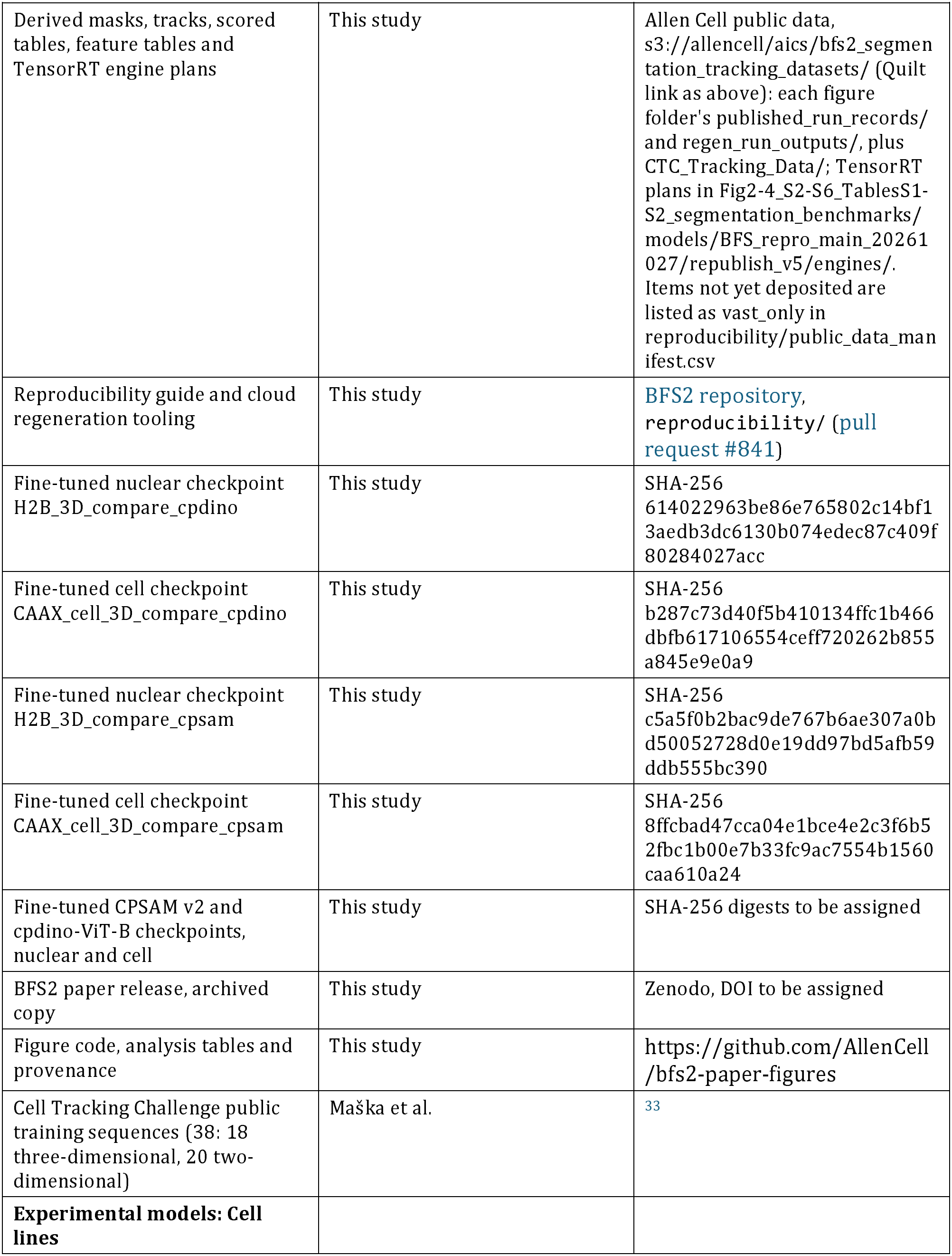
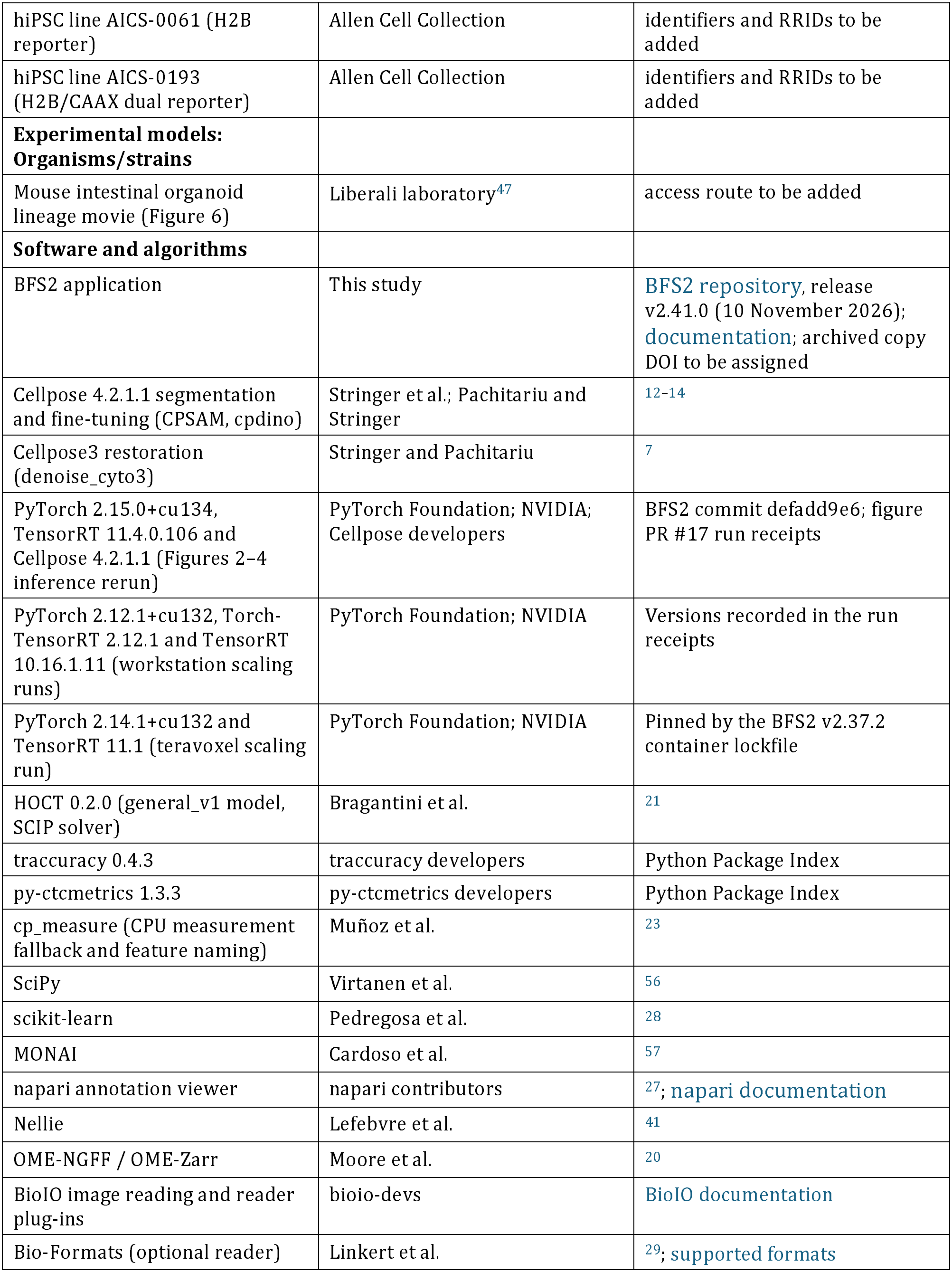
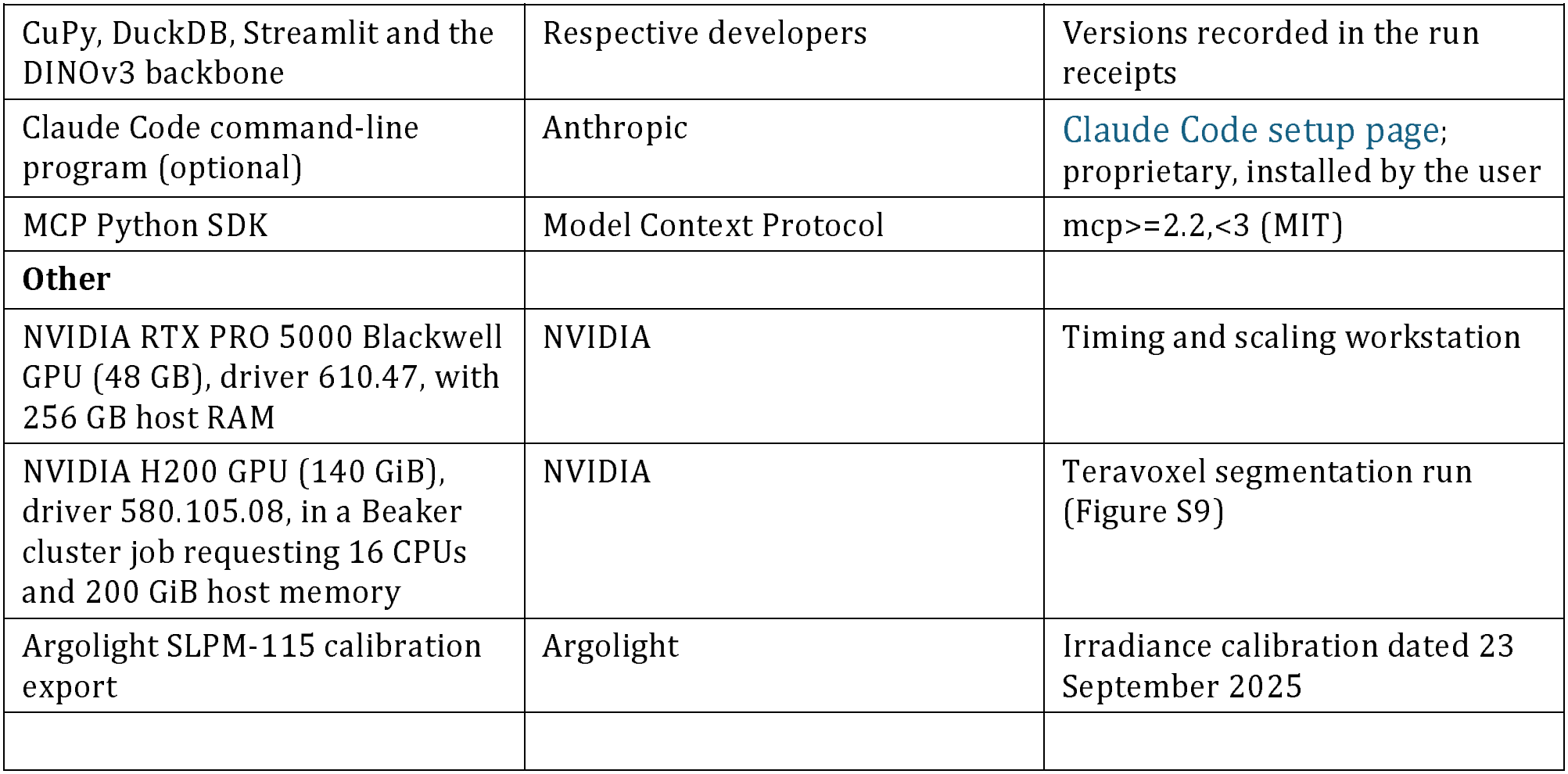

### Experimental model and study details

#### Cell lines and culture

Nuclear and cell segmentation were evaluated in live, unfixed CRISPR-edited human induced pluripotent stem-cell colonies (AICS-0193) expressing biallelic H2B-miRFP670nano3 and CAAX-mGreenLantern, targeting nuclear histones and the plasma membrane, respectively. Cultures were supplemented with 125 µM biliverdin. The lattice time series uses monoallelic H2B-labeled AICS-0061; the TOM20 structure and label-free examples in Figure S1 use AICS-0011.

iPSCs were maintained in mTeSR1 (STEMCELL Technologies, 85850) with 1% penicillin-streptomycin on growth-factor-reduced Matrigel (Corning, 356231), with daily medium changes. Culture steps were performed manually or using a Hamilton STAR automated liquid-handling system, following Allen Cell culture protocols.

### 3D lumenoid induction on glass-bottom imaging plates

Cells were seeded onto 96-well glass-bottom imaging plates. Before seeding, glass surfaces were coated with Matrigel. To initiate 3D lumenoid formation, cells were cultured as 2D colonies for 2–4 days, after which medium was replaced with hiPSC maintenance medium containing diluted Matrigel (1:60). The 3D lumenoid datasets for this study were imaged at 4 days after seeding.

#### Image acquisition

Nuclear and cell benchmark volumes (Figures 2–4) were acquired on a Nikon spinning-disk confocal microscope with a 40× Plan-Apochromat 1.25 NA water-immersion objective. These are single-timepoint stacks.

Separate Nikon time-lapse acquisitions using equivalent optics acquired more than 300 z planes every 6 min for 12 h at the lower irradiance. During acquisition optimization, substantial cell death was observed within a couple of hours of repeated imaging at approximately eightfold higher irradiance. We also observed greater phototoxicity with combined 488 and 640 nm excitation than with a single excitation wavelength. These qualitative observations informed acquisition settings; phototoxicity and cell death were not quantified as viability endpoints.

Each nuclear benchmark acquisition contains 25 volumes, all included in evaluation. The current restored-cpdino reference retains 7,744 high-irradiance and 4,673 low-irradiance nuclei after filtering. Twenty-three of the 25 high-irradiance volumes also supplied training slices; the evaluation was not restricted to the other two volumes. The separate low-irradiance acquisition has no training-scene overlap. The membrane comparison uses different wells at approximately 1,120 and 140 mW/cm^2^ at 488 nm, with 25 stacks and 7,151/12,029 retained reference cells per high/low arm.

Irradiance was calculated from the Nikon system 1 Argolight SLPM-115 export dated 23 September 2025, fitting optical power through the origin over 0 to 50% instrument settings. The fitted slopes are 0.08984 mW/% at 488 nm and 0.09079 mW/% at 640 nm. The illuminated field was 450 × 450 µm for both acquisitions; dividing power by 0.2025 mm^2^ and converting area gives approximately 1,120 and 140 mW/cm^2^ at 25.23% and 3.15% 488 nm, and 1,820 and 224 mW/cm^2^ at 40.6% and 5% 640 nm. The earlier calibration carries approximately 10% uncertainty; 3.15% and 5% lie below its lowest nonzero measured setting of 10%.

Nominal sampling for the segmentation-validation acquisitions is 0.1625 µm laterally and 0.5 µm axially. Physical scoring retains each scene’s recorded spacing, including 0.1619 µm XY in the higher-irradiance metadata. Figure 5 analyzes 200 timepoints (T100–T299) of an H2B-labeled AICS-0061 colony acquired on a Zeiss Lattice Lightsheet 7 microscope. The stitched volumes have approximately 0.145 µm isotropic sampling (0.14499 µm in the run receipts). The acquisition was configured for 300 s intervals; raw CZI timestamps give 309.5 ± 7.1 s over the 199 analyzed intervals (mean ± SD).

#### Mouse intestinal organoid

The Liberali laboratory started the organoid time course by single-cell dissociation of maintenance cultures. Organoids were collected 3 days after passaging and digested with TrypLE (Thermo Fisher Scientific, 12-604-021) containing 10 µM Y-27632 (ROCK inhibitor; STEMCELL Technologies, 72304) for 15 min at 37°C, with trituration every 5 min. The cell suspension was diluted in DMEM/F-12 (STEMCELL Technologies, 36254) and centrifuged at 600 × g for 4 min at 4°C. Cells were resuspended in PBS with 10 µM ROCK inhibitor, passed through a 30 µm cell strainer (Sysmex, 04-004-2326) and pelleted at 900 × g for 5 min at 4°C. The pellet was resuspended at 500 cells/µL in 60% ENR base medium supplemented with 10 µM ROCK inhibitor and 40% Matrigel (Corning, 356255) and seeded into Viventis Deep light-sheet wells (Leica Microsystems, 20533025), which marked day 0 of the time course. ENR base medium was DMEM/F-12 with 15 mM HEPES containing 100 µg/mL penicillin-streptomycin, 1× GlutaMAX, 1× B-27 supplement (Thermo Fisher Scientific, 17504044), 1× N-2 supplement (Thermo Fisher Scientific, 17502-048), 1 mM N-acetylcysteine (Sigma, A7250), 500 ng/mL R-spondin (gift from Novartis), 100 ng/mL Noggin (PeproTech, AF-250-38-01M) and 100 ng/mL murine EGF (R&D Systems, 2028-EG-200). From day 0 to day 1, ENR was supplemented with 12% Wnt3a-conditioned medium (Wnt3a-CM), 10 µM ROCK inhibitor and 3 µM CHIR99021 (STEMCELL Technologies, 72054). From day 1 to day 3, it was supplemented with 15% Wnt3a-CM and 10 µM ROCK inhibitor. From day 3 onward, organoids received ENR alone. Wnt3a-CM was produced in-house from Wnt3a L-cells (gift from Novartis).

Figure 6 uses a 600-timepoint series of a single-cell-derived mouse intestinal organoid expressing H2B-mCherry in nuclei and membrane-targeted GFP (mG-GFP) at the plasma membrane, provided by the Liberali laboratory.^47^ The organoid was imaged on a Viventis Deep dual-view light-sheet microscope at the Single Cell Facility of the Department of Biosystems Science and Engineering, ETH Zurich. The system illuminates the sample from two sides through two 10× NA 0.2 objectives, with a light-sheet thickness of 2.3 µm. Fluorescence is collected through two 25× NA 1.1 water-immersion detection objectives (working distance 2 mm) by a dual-camera module with Hamamatsu ORCA-Fusion cameras. GFP and mCherry were excited with the 488 nm and 561 nm laser lines, respectively. The pixel size was 0.26 µm, giving a 599 µm field of view. Samples were held in an open-top multi-well FEP chamber in aqueous medium (n = 1.33) on a motorized XYZ stage, imaged in multi-position mode, and maintained at 37°C and 5% CO□.

The source OME-Zarr identifies a nuclear H2B channel (C0) and a membrane mG channel (C1), sampled at 2 × 0.26 × 0.26 µm (Z, Y, X). The initial T1–T6 acquisition block, which documents the single-cell origin of the four founders, used 30 min intervals and was followed by 5 min intervals. Panels C to E use human annotations, with detection and lineage scored over T12–T262, divisions over T13–T400, and founders reviewed at T300. Track-fragmentation summaries cover T7–T600. [AUTHOR: confirm laser powers, exposure times, number of z planes, whether the two detection views were fused before analysis, and the public accession or access route and terms of use for the W1-P11 roi00 movie.]

#### Public benchmarks

The tracking comparison (Figure S7) uses 38 public Cell Tracking Challenge training sequences, comprising sequences 01 and 02 from 19 datasets: 18 three-dimensional and 20 two-dimensional sequences.^33^ The acquisition logs record downloads on 25–26 September 2026 (UTC) from the challenge training-dataset archive. The data are subject to the challenge’s posted conditions of use and dataset-specific acknowledgments (https://celltrackingchallenge.net/datasets/). All sequence identifiers are listed with their scores in `data/ctc_review_2026-10-22_current/paired_scores.csv` in the figure repository; the retained download inventory also records their source URLs. The tracking scaling series (Figure S8) tile the Fluo-N3DH-CE and Fluo-N3DL-TRIF sequences.

These source-data descriptions establish the scope of the computational analyses; they do not imply independent biological replication among timepoints or objects from the same specimen.

### Method details

#### Software distribution and testing

BFS2 is written in Python (version 3.13 or later) and licensed under BSD-3-Clause. The release baseline is version 2.41.0 (10 November 2026); individual analyses retain their producing source commits and environments, including the subsequent corrected-inference commit used for Figures 2–4. Installation is available through a Windows installer, scripted Windows and Linux installations with locked dependencies, or a Docker image with TensorRT and a persistent engine cache. At commit `51c3a5e59`, the repository contained 16,910 test functions under `tests/` and 81 Markdown documentation pages under `docs/`. Continuous integration performs linting, static type checking and tests on Linux, with tests also run on Windows for merges to main. An archived local run excluding slow, GPU, Cellpose and GUI tests passed 15,460 tests, with 256 skipped, at commit `1ea6b9d`. Release versions are generated from conventional commit messages, and run manifests record the BFS2 version, source commit and configuration hash.

#### Getting started

BFS2 runs on Windows 10 or later and on Linux (Ubuntu 20.04 or later). A graphical installer for each platform installs Python and every dependency and needs no Python, Git or command-line experience; scripted installations with locked dependencies and Docker images with TensorRT are the alternatives. GPU acceleration requires an NVIDIA GPU, with at least 8 GB of memory recommended, and an R580 or later driver. Optional readers, installed separately as BioIO plug-ins, extend the built-in ND2, CZI, TIFF and OME-Zarr support to Leica LIF, 3i SlideBook and the formats supported by Bio-Formats.^29^ The `bfs formats` command lists the formats an installation can read and the command that enables each missing reader. The minimum host memory is 32 GB, and supported operations fall back to the CPU. The documentation includes a quick-start walkthrough, a parameter guide and modality-specific recipes with runnable example datasets (`bfs examples` and `bfs recipes`). A typical first analysis tunes settings on one volume in the graphical interface, saves them and applies them to the remaining files with `bfs batch`. BFS2 is maintained by the lead contact; questions, bug reports and feature requests are handled through the issue tracker of the BFS2 repository, which is mirrored at AllenCell/biofile-segmentation. The raw-file URLs are in `release/external_sources.tsv` of the figure repository, and derived data comprise preprocessed and frozen network inputs, fine-tuned checkpoints, human annotations, masks, tracks and scored and feature tables, indexed by SHA-256 checksum.

Data archive, software provenance and figure regeneration Derived data are archived on the Allen Institute VAST storage at `//allen/aics/bfs/BFS_paper_2026`, organized by figure. These comprise preprocessed and frozen network inputs, including the preprocessed AICS-0061 lattice time series, fine-tuned checkpoints, human annotations, masks, tracks, scored and feature tables, TensorRT engine plans, and the outputs and reports of the most recent complete regeneration. An index in the archive (`00_index`) maps every file to the analysis path it was produced at and records its SHA-256 checksum. The archive will be made public on publication, and the deposit is identified in Resource availability. In the figure repository, `release/vast_path_map.tsv` resolves each workstation path recorded in the provenance to its archive location, `docs/data_provenance.md` gives each figure’s primary data with that location, and the release manifests under `release/manifests/` list the inventoried figures’ input files with their SHA-256 checksums. The reproducibility guide in the BFS2 repository (`reproducibility/`, pull request #841) describes how each figure’s data are regenerated from these inputs, on a workstation or as jobs on a Beaker GPU cluster.

Each Beaker regeneration run writes a report (`REGEN_REPORT.md`) with links to its cluster workload and job, its run information and the SHA-256 checksums of its outputs, delivered to `reproduction_runs/` in the archive; `reproduction_runs/<date>_regen_queue/REGEN_QUEUE.md` indexes the reports of one regeneration queue. [NEEDS INPUT: TODO fill in once the Beaker regeneration queue finishes. Name the queue folder and the BFS2 release it ran, and add one row per figure (figure, run folder, report, agreement with the published figure) from REGEN_QUEUE.md.]

Every display item can be rebuilt from the committed tables in the figure repository and, where images are shown, from its lossless image sections, without an acquisition drive or GPU. With Python 3.13 and uv, run `uv sync --extra images` and then `uv run bfs-figures figure-1` through `figure-7` for Figures 1 to 7, `supp-figure-N` for Figures S1 to S14, `graphical-abstract`, and `build-supp-tables` for Tables S1 to S4. `uv run bfs-figures build-data-provenance` regenerates the map from each figure to its primary data and producing command, and `uv run python scripts/verify_crm_reproduction.py` rebuilds Figures 1 to 4 and the graphical abstract with acquisition-drive reads blocked and compares them with the standard builds. Workflows tagged #vast regenerate the tables from primary data and need the raw FMS files and the archived derived data described above. Each figure legend is the docstring of the workflow module that draws the figure.

A permanent BFS2 software archive DOI will be added at publication. Each benchmark retains its producing source commit and environment. Figure S10’s repeated throughput measurements used `2f8bea617`; earlier v2.31.2 measurements remain archived. Figures 2–4 use segmentation outputs regenerated at `defadd9e6` with the same checkpoints and saved network inputs; Figure S5F,G rescores the human perimeter annotations against these regenerated masks. Figure S9 Windows runs at 5.524, 44.190, 176.761 and 353.522 Gvox used `7285986cf`; the 1,060.567-Gvox H200 run used `4b66ae47c`. Figure 5 tracking first ran at `8ec5ffe7` and was republished from `1f79d49aa` (v2.41.0) with byte-identical scoring tables. Figure 6 BFS2 arms used `172e3ef74` for preprocessing, `df2b8ce56` for segmentation and `f75a19f2c` for tracking. Figure S7 used `1f79d49aa`, and the Figure 7 features used `978553873` (v2.39.0). Tracking-scaling commits are specified with their protocols. A tagged figure-repository release will preserve the final figures, legends and tables; current per-figure build records and `docs/data_provenance.md` retain source identities and SHA-256 checksums. Dependency and pretrained-weight licenses remain those supplied by their providers.

#### Project configuration and execution

BFS2 provides graphical and headless entry points to a shared processing implementation. A project configuration records stage selection, channel mapping, model choices and processing parameters. Users may develop settings on selected scenes or regions, save them and apply them to a batch. Individual stages support inspection and rerunning of relevant processing. Checkpoint and resume behavior depends on completed outputs and their persistence in the selected storage location.

Run logging records parameters, stage activity, output locations and available software, hardware and version information. Training workflows additionally record model and annotation context. These records support reconstruction of a run but should be accompanied by retained source images, model files and the relevant computational environment. A browser disconnect does not terminate the current background stage job; this behavior does not imply survival of a host-process failure or machine shutdown. Settings that completed a run can be saved as a recipe. Applying a recipe or preset writes its identifier into the parameter file, and the Postprocess stage then records the run’s provenance in each per-position OME-Zarr store under bfs.run. This record contains a SHA-256 digest (first 16 hexadecimal characters) of the run parameters, the recipe identifier and its digest, and every setting changed since the recipe was applied. Folders of loose files and timepoint-combined stores do not yet carry this record. A saved recipe starts as a candidate. Only the user can mark it validated, and only if its run still meets the configured quality thresholds. A validated recipe becomes a preset that can be applied without the assistant, from the Pipeline page or with `bfs presets`, once at least two runs have succeeded with it unchanged (its source run counts) and none has failed or missed those thresholds.

#### Software interfaces, GPU execution and interactive analytics

Typed request and result objects separate the processing stages from their interfaces. Preprocessing, segmentation, tracking, features, classification, plugins and training can be invoked through stage runners or a pipeline request. Analysis identifiers, run identifiers, configuration hashes and output locations connect requests to their results. The Streamlit interface, command line and typed Python interface use this shared contract; an optional FastAPI service supports programmatic orchestration.

BFS2 runs Cellpose3 denoising in a separate environment from Cellpose4 instance segmentation. Restoration executes in a subprocess with file-backed volume exchange and supports PyTorch or TensorRT inference within that environment; the main environment runs segmentation, training and the other processing stages. NumPy/CuPy array backends, explicit device selection and per-stage scheduling support accelerated preprocessing, overlap calculations, measurement and inference, with CPU paths for supported operations. The workstation segmentation scaling runs used PyTorch 2.12.1 (CUDA 13.2) and TensorRT 10.16.1.11 (Figure S9; Table S4). The teravoxel segmentation run used the BFS2 v2.37.2 container with PyTorch 2.14.1 (CUDA 13.2) and TensorRT 11.1. The matched TensorRT/PyTorch throughput measurements were repeated on 22 October 2026 at commit `2f8bea617`; the earlier v2.31.2 timings remain archived. The software snapshot inspected on 29 October 2026 (`4d728c5`) pins PyTorch 2.15.0 with CUDA 13.4 and TensorRT 11.4. TensorRT engine precision is fixed during ONNX export, and engines are rebuilt when the TensorRT version or GPU architecture changes. Per-run records retain the software versions and configuration behind each reported result.

Cross-run analytics use DuckDB to assemble feature, tracking and classification tables. The Data Viewer joins the feature, tracking and classifier-prediction tables of a project into one table with one row per object and chooses a view mode from the data: tracked time-lapse, untracked time-lapse, plate or endpoint, or single sample, in 2D or 3D. Chart types are scatter, one line per track, per-track trellis, 3D scatter, histogram, box and violin, bar, stacked class fractions, population dynamics and dose-response; panels add the lineage tree, a table of the filtered objects, a plate map for 6- to 1,536-well layouts and a two-dimensional embedding by PCA, UMAP, PaCMAP or t-SNE. Every panel reads one filter state, and a box or lasso selection restricts every view to the selected objects. A double-click on a data point, or the “Visualize in napari” button, focuses the paired napari window on the corresponding track or object, so that a numerical outlier can be inspected in its image. In the full-tree lineage view, selecting a track selects its whole founder family, cross-filters every plot to that family and draws the track’s ancestry back to its founder. A curve-fit card fits constant, linear, polynomial, power-law, log-linear and exponential models, among others, ranks them by the corrected Akaike information criterion (AICc) and reports dose-response parameters per compound or growth rates and doubling times per time course or per track. Several projects can be opened as one comparison, and a batch-QC report grades how much each feature group differs between instruments, acquisition dates or projects, attributes the difference to imaging or to the samples and recommends corrections, upstream fixes first. Views, tables, lineage QC reports and figures can be saved and exported. These functions are described from BFS2 main at commit `d51aae2d6`, which includes BFS2 PR #905, and were not evaluated in this study; Figure S12 was captured at `1f79d49aa`, before the view modes, curve-fit card, plate map, embedding and batch QC were added. Parameter sweeps through `bfs tune` reuse the saved processing schema and score generated outputs; retained configurations connect tuning to subsequent GUI, batch and remote execution.

#### Natural-language assistant and its memory

The assistant is optional (BFS_ASSISTANT_MODE=off disables it), every stage can be run without it, and no analysis in this study depends on it. BFS2 does not bundle the proprietary Claude Code program it calls. BFS2 makes no language-model call of its own and stores no credential. Each message starts the user’s locally installed Claude Code command-line client in print mode. The user chooses a model alias (opus, sonnet, haiku or fable) and an effort level, and each reply records the model that answered. The client connects to a Model Context Protocol endpoint that listens only on the local machine (127.0.0.1) and requires a random token issued for each session. Only the bfs_* tools are exposed: 23 at the commit of the recorded session, and 41 on BFS2 main at `d51aae2d6`, where the added tools read and change the Data Viewer view, describe, query and compare the feature tables, draw plots, fit curves and run batch QC. On that release a question sent from the Data Viewer can attach up to four of its charts as images, and before changing a view the assistant saves the user’s view as a preset that restores it. These analysis tools were not evaluated in this study. Shell, file, web and subagent tools are denied, hooks and slash commands are disabled, and the client’s own automatic memory and CLAUDE.md loading are switched off, so BFS2’s notes are the only memory carried between sessions. Each request is limited to 60 turns and one hour. Tool arguments are checked against typed models that reject unknown arguments, and parameter values are validated by the parameter registry. Before any run, a preflight runs every enabled stage’s start-of-stage checks without executing them. It also simulates the stage chain and derives dependent settings with the same rules the graphical pages apply. A map of each setting to the page tab that draws it, built from the pages’ source, opens the tab where a change is visible. Notes are append-only JSON lines, stored in the project folder for facts about that dataset or in a shared memory folder for preferences that apply to all projects. Each note is at most 500 characters, and up to 6,000 characters of notes go with each message, user-written notes first. When the user gives a reply a thumbs-down, the assistant is told to record what went wrong. When a message answers the assistant’s previous question, or opens by correcting its previous reply in the same conversation, the assistant is told to save the resolved fact. The shared memory (notes for all projects, recipes, run logs and known-bad settings) exports to a single zip file. On import it is merged without silent overwrites: notes already present are skipped, files that differ are reported, and a recipe is replaced only by a newer state of the same recipe. Recipes are matched to new data by a fingerprint read from file metadata alone: file type, channel count and names, voxel size, stack shape and frame interval.

The assistant runs through the user’s separately installed Claude Code command-line program; sign-in requires a paid Claude plan or an Anthropic Console account or API key, and an ANTHROPIC_API_KEY set in BFS2’s environment is inherited by the claude process. Each message carries the user’s text, the project folder and parameters-file paths, the run mode, the list of saved recipes and the project notes. Tool results that enter the conversation are file names and paths, image metadata, parameter values, intensity percentiles and saturated fractions, object counts and job log excerpts; no tool returns image pixels. This content is processed by the model service under the terms of the user’s own account or key. Claude Code keeps the conversation transcript on the workstation that ran it, and a problem report is written as a zip inside the project folder and is not transmitted. The assistant is described in docs/claude-assistant.md and implemented in bfs2/ui/assistant/.

Figure S11 and Video S1 come from one recorded session at BFS2 commit 4b66ae47c, whose bfs2/ui/assistant/ is unchanged from 2f8bea617. A scripted headless browser (Playwright with Chromium 148) operated the application on the Figure 5 lattice series, starting with no saved project, notes or recipes. The model alias was opus at high effort, runs were left to the page buttons, and no stage was run. A receipt beside the screenshots records each message, the model that answered with its reported duration and cost, both start-of-stage check results, the saved note, each crop’s source frame, box and checksum, and the video’s edit list.

#### Black-reference subtraction, attenuation and bleaching correction

The preprocessing sequence separates camera offset, spatial and temporal intensity variation, and image noise. Let *I*(*x,y,z,t*) denote the recorded intensity and *B* (*x,y*) a channel-specific black-reference image. The black-reference path median-projects reference stacks and performs saturating subtraction:

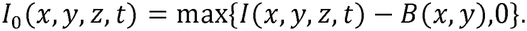

The spatial reference removes a reproducible detector offset; it does not remove the random component of shot or read noise. Reference images and sensor diagnostics are retained for QC. A hot-pixel diagnostic uses the black-reference mean plus five standard deviations. Saturation at zero is recorded as part of the transformation and must be considered when interpreting low intensities.

An effective attenuation model combines excitation loss and detection loss, approximating the exponential extinction of excitation and emitted fluorescence by absorption and scattering.^8^ Under this approximation:

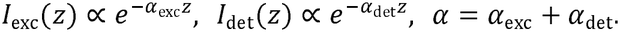

Under this approximation, the measured signal can be expressed as

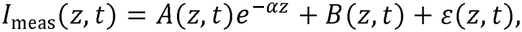

where *A* includes the spatial distribution of fluorophore, *B* is background and *ε* is noise. Fitting an image-derived intensity profile therefore estimates an effective exponential decay. Wavelength-dependent tissue optics and reporter properties influence the detected signal; near-infrared fluorescent proteins provide one example of engineering the reporter for deeper imaging.^9,58^ It is not an independent measurement of an optical attenuation coefficient.

For a positive effective attenuation coefficient, the half-depth is

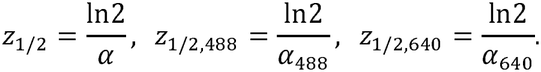

Retained exponential intensity fits provide acquisition-specific effective half-depths. With axial sampling of 0.5 µm, each saved inverse-slice slope was converted using *z*_1/2_ =-0.5ln(2)/*b*_*t*_. Across 25 scenes, median half-depths were 28.0 µm at 488 nm and 38.1 µm at 640 nm in the higher-power project, and 31.0 and 68.7 µm in the lower-power project. These fits describe the pipeline’s background-corrected intensity statistic, not pure scattering coefficients or universal tissue constants. Absolute theoretical half-depths still require an assumed attenuation coefficient. In the idealized Rayleigh limit, scattering scales as λ^-4^ and the 488-to-640 nm scattering ratio is approximately (640/488)^4^ =2.96. This ratio alone is not an attenuation coefficient or a measured half-depth: effective attenuation also includes absorption, emission-path losses and specimen structure.^9^

For each plane and timepoint, BFS2 estimates a signal statistic from high and background percentiles:

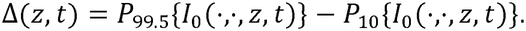

The percentiles, object-containing depth range and fit-start rule are configurable. In the exponential path, the positive signal statistic is fitted on the selected depth interval:

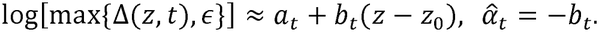

Here *ϵ* > 0 prevents taking the logarithm of zero. The fit is to the background-subtracted statistic; taking a logarithm does not turn additive image noise into an unchanged additive term. If *z* is expressed in slice indices, *b*_*t*_ has units of inverse slices. For a decaying fit, the half-depth is

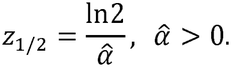

Multiplying this value by the axial sampling interval converts slices to physical depth. Smoothing-based profiles are also supported; the current depth implementation uses the selected model and falls back to a moving average when there are too few points for an exponential fit. Let 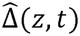 be the selected profile and *T*_*z*_ its target signal, set by a configurable percentile of the measured signal distribution within the selected object-containing range. The default target percentile is 60. In boost-only mode, the gain is

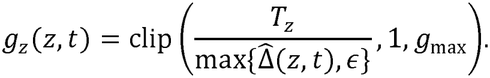

The maximum gain is configurable. The current implementation also supports restricting correction to the object-containing depth range and easing the gain to unity near its upper boundary. Writing the corresponding taper as 0 ≤*q*(*z*) ≤1 gives

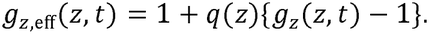

This avoids extending a fitted tissue profile indefinitely into background-only planes. Gain values, fitting bounds and selected models are written to diagnostic records.

Temporal correction similarly estimates a positive signal profile *S*(*t*) and compares an exponential model with a smoothed alternative. The physical approximation for a decaying fluorescence signal is *I* (*t*) =*Ae*^*-βt*^+ *B*. The current implementation fits the logarithm of the positive, smoothed signal statistic rather than fitting an unconstrained additive background in that expression:

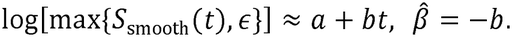

The automatic fit can start at the smoothed signal peak, holding earlier values at that peak to avoid extrapolating a decay into a rising phase. Edge trimming and the smoothing window are configurable. Automatic temporal selection uses the implementation’s log-space residual summaries and prefers the exponential when

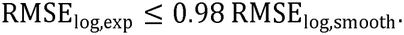

The exponential residual is calculated relative to the smoothed fitting series, whereas the smoother residual is calculated relative to the measured series. This is a model-selection heuristic, not a likelihood comparison. For a decaying exponential, the half-time and boost-only temporal gain are

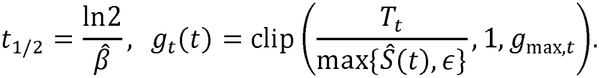

The time coordinate determines whether the half-time is in frames or physical time. *T*_t_ denotes the configured reference level. The combined correction, before output clipping and conversion, can be written

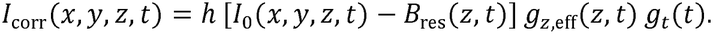

Here *B*_res_ denotes any selected residual-background subtraction and *h* is the output headroom factor (default 0.98). Its use does not guarantee that no voxel will saturate. These operations bring dim regions into the denoiser’s operating range; gain alone scales noise as well as signal. The CNR derivation below makes that distinction explicit.

#### Intensity conditioning and denoising

The constant-scaling path maps an input fluorescence image *I* to the denoiser’s bounded input representation *J* using a positive white point *w*:

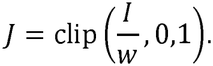

The white point is estimated from image statistics and channel-role parameters. The current contrast-estimation implementation uses upper-percentile statistics, including a median-per-slice 99th-percentile estimate with role-specific multipliers, and can aggregate estimates across scenes. These multipliers are configurable empirical settings. They define an input representation; they are not universal physical constants or demonstrated optima for every denoiser and specimen.

Following denoising, separately estimated low and high references, *a* and *b*, control output conversion:

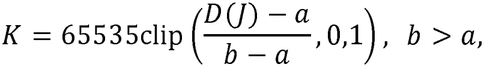

where *D* denotes the denoiser and the implementation casts the result to unsigned 16-bit values. Constant scaling and dynamic normalization are distinct supported paths, and the selected path must be retained in the processing configuration. Output stretching affects stored intensities and saturation; quantitative comparisons therefore require consistent scaling or explicit use of the appropriate pre-conversion representation.

Offset and attenuation corrections precede denoising in the evaluated sequential workflow. The Cellpose3 denoising environment is managed separately from the segmentation environment because the Cellpose3 denoising dependencies are separate from those of Cellpose4 segmentation.^7^ The analysis reports the complete implemented denoising stage and does not attribute its measured benefit to any single untested internal setting.

Denoising used the Cellpose3 `denoise_cyto3` model in three-dimensional evaluation mode. BFS2 records the output-conversion method in `denoise_method`. The `constant` method applies fixed references *a* and *b*. The `selfcal` method estimates one recast per scene and channel at the first successfully processed timepoint and retains it for subsequent timepoints. Its input white point *w* comes from that reference timepoint; its output black level *a* is the modal background plus *k* background-noise standard deviations(*k =* 3 by default), capped at 0.1 of the upper reference. The upper reference *b* is the 99.99th percentile after masking small, compact bright objects as debris (up to 20 µm^2^ by default), with 20% headroom. Five repeated lattice-crop runs with this method produced bitwise-identical stored intensities. The `dynamic` method estimates the recast independently for each stack. An optional cross-project profile writes common constant references and flags plates predicted to saturate more than 0.1% of foreground voxels. Source configuration snapshots record constant conversion for the Figure 2 inputs, self-calibrated conversion for higher-irradiance CAAX and constant conversion for lower-irradiance CAAX; Figures 3 and 4 reuse their saved restored inputs. The original lower-irradiance H2B execution log confirms constant conversion with TensorRT inference. The Figure 6 run likewise used constant conversion and TensorRT, verified by its saved preprocessing configuration and execution log. Configuration snapshots alone do not establish the actual inference backend for the remaining historical inputs. Acquisition-specific settings and available execution records are retained with the source data. The corrected Figure 2–4 segmentation rerun uses these frozen preprocessed inputs and does not regenerate restoration.

#### Instance segmentation and compartment harmonization

Cellpose models operate on acquired or virtual channels selected by the user. BFS2 supports 3D volumetric instance segmentation and 2D slice-based segmentation with stitching where appropriate, configurable region detection, object-size filtering and model-specific settings. Region and downsampling choices affect both computation and the recoverable object population. Outputs are returned to the corresponding image coordinates for subsequent analysis.

Tile placement is anchored to the volume by default. Cellpose spaces its tiles evenly over each cropped plane, and because BFS2 recomputes the region crop at every timepoint, the same nucleus could otherwise receive a different mask when the crop started elsewhere. With seg_tile_grid=anchored, the default, tiles lie on a lattice with stride round [*p*(1-2*o*)] for a tile edge of *p* pixels and overlap fraction *o*. This gives 205 pixels for 256-pixel tiles and 307 for 384-pixel tiles. The lattice is defined in the coordinates of the downsampled, uncropped volume and covers only the region crop. The network sees zeros beyond the crop in y and x, and the repeated edge plane in z. Network plane *j* is the linear interpolation at input coordinate (*j* + 1/2)/γ-1/2 for anisotropy γ, computed in exact rational arithmetic. Every forward pass runs at the full batch size, and the three orientation passes share batches. Flows are followed from each voxel as a float32 displacement with trilinear sampling in voxel units. Stretch percentiles, Cellpose normalization and the large-mask cut use the whole downsampled volume and merged-nucleus re-segmentation crops are defined relative to the object. In-memory, band-streamed and out-of-core execution use the same code; their masks had identical checksums on the Figure 2 stacks tested.

Content that moves with its crop by a multiple of the lattice period then receives identical masks. Exactness requires a network whose output for a tile does not depend on its position in a full batch, which held for TensorRT FP16 in every copy test. With downsampling factor *d*, the exact shifts are multiples of *d* times the stride. A shift by *d* alone moves the tile phase, and a shift that is not a multiple of *d* changes the sampled content. With seg_tile_grid_halo enabled, the output region is the crop grown by 64 voxels, and every lattice tile reads image data from the whole volume. Flows then agree on the overlap of any two crops, and masks agree wherever a flow path stays within the halo. Four crops of one volume, offset by up to 15 pixels, gave identical masks (118 objects) with the halo, against voxel agreement of 0.987 to 0.989 on Cellpose’s grid. The halo costs about 3.7 times the segmentation time, so it is off by default. The anchored grid refuses the crop-relative noise floor.

Across the 48 Figure 2 stacks, the anchored grid gave AP50 0.7444 against 0.7447 for Cellpose’s grid, and a mean of 99.17% of nuclei per stack (lowest 96.0%) matched the earlier masks at IoU of at least 0.5. Total segmentation time rose by 3.4%; individual stacks used 0.76 to 1.66 times as many tiles, and a six-stack interleaved retime rose by 30%. The Figure 2–4 reruns preserve the archived Cellpose tile placement explicitly with `seg_tile_grid=cellpose`, disable the tile halo and automatic extension of dim axial ROI edges, and use newly built version-5 engines. Figure 5 retains its earlier masks. The earlier bit-for-bit replay of F2-H-S00 used its original platform and engine and is a separate historical reproduction check. Current segmentation, restoration and label-free inference use TensorRT by default, with a logged PyTorch fallback where TensorRT is unavailable.

For compartment harmonization, BFS2 computes overlap counts between nuclear and cell labels. In the nuclear-to-cell mode, each nucleus is assigned to its maximum-overlap cell. Relabeling the complete nucleus is distinct from the subsequent boundary policy: retaining protrusions, removing them or reassigning eligible voxels. A related mode expands cells to include assigned nuclei. The alternative cell-to-nucleus mode reconciles cell labels using nuclear identities. Unmatched-object handling and sequential relabeling are configurable. GPU array operations accelerate overlap-based remapping when available.

Nuclear fragments associated with one cell can consequently share that cell’s identity. In genuinely multinucleated cells, this mode groups multiple nuclei under a cell identity rather than establishing that they are fragments of one nucleus; the selected identity and boundary policies must therefore match the biological interpretation.

Overlap-based harmonization can be expressed using nuclear masks *N*_*i*_ and cell masks *C*_*j*_:

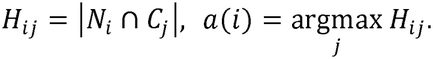

The mapping *a*(*i*) is used only for nuclei with eligible cell overlap; unmatched handling follows the selected policy. Relabeling a nucleus according to *a*(*i*) preserves its voxels unless a separate boundary policy changes them. Thus identity harmonization and geometric modification are distinct, reproducible operations.

Merged-object detection and local re-segmentation

The merged-nuclei detector first normalizes each object’s voxel count by the median positive object volume:

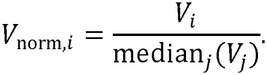

Candidates passing the volume threshold undergo axial intensity-profile and shape analysis. The masked mean-intensity profile is smoothed before peak detection. For adjacent axial peaks, the relative valley depth is

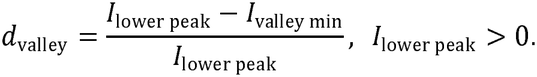

The detector also computes a bounding-box elongation ratio:

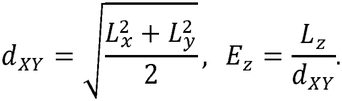

Here the extents *L*_*x*_, *L*_*y*_, *L*_*z*_ are voxel counts in the current detector. This heuristic is sensitive to acquisition anisotropy and should not be interpreted as a calibrated physical aspect ratio. The composite score has volume, peak and elongation components:

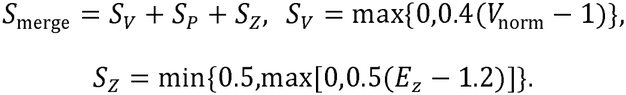

For more than one detected peak, let *d*_*v*_ be the maximum non-negative valley depth and *r*_*p*_ the mean peak separation divided by *d*_*XY*_. The peak component is

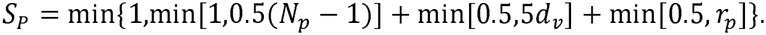

For zero or one peak,*S*_p_ =0. The documented decision rule is

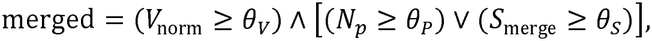

with configurable thresholds; the original configuration uses *θ*_*v*_ =2, *θ*_*p*_ =2 and *θ*_*s*_ =0.4. Since the volume term reaches 0.4 at twice the median volume, these settings make the volume criterion sufficient whenever the remaining components are non-negative. The component scores still support ranking and review; independence of the criteria should not be inferred from the logical form.

Flagged objects can be re-segmented in a padded local crop. The intensity context is preserved during inference, and proposed children are clipped to the original merged region before acceptance and relabeling. The detection thresholds, smoothing width and crop padding are written to each correction’s metadata file; the overlap-acceptance threshold (default 0.5) and the re-segmentation inference settings are recorded in the run’s parameter file. Label changes and parent references must propagate to tracking, feature extraction and review. The available detector and correction paths are not assigned a sensitivity or specificity without an independently annotated evaluation set.

#### Segmentation model adaptation

The reported nuclear comparison fine-tuned CPSAM, CPSAM v2, cpdino and cpdino-ViT-B on the same 23 training volumes. Two hundred training slices were sampled across XY, YZ and XZ orientations with proportions 0.5, 0.25 and 0.25, respectively, and training used 200 epochs.

The sampled training table contains 6,573 object appearances across those slices. The schedule is corroborated by saved loss curves and the reconstructed training recipe. Figure 2 holds restored-trained weights fixed across inputs and irradiances; the lower-irradiance acquisition has no training-scene overlap.

The cell checkpoints in Figure 3 were fine-tuned separately for the cell compartment from the same four bases. Training used composite inputs, restored CAAX with the restored H2B channel, from 23 of the 25 high-irradiance scenes (1,120 mW/cm^2^), with cell masks segmented from the restored volumes as targets. Two thousand training slices were sampled across XY, YZ and XZ with proportions 0.5, 0.25 and 0.25, giving 1,000, 500 and 500 slices; the sampled table contains 164,013 object appearances. Training used 200 epochs, learning rate 1×10^−5^, batch size 8 and anisotropy 3.09. The saved training commands record these settings for all four checkpoints. The CPSAM and cpdino weights come from single-model runs with the same settings, after those two models ran out of GPU memory in the four-model run. The low-irradiance cell acquisition has no training-scene overlap.

Fine-tuning sets can also be curated from an existing segmentation with the bfs make_train_crops, review_train_crops and stage_train_crops commands. Candidate three-dimensional crops are cut from an image series and its label masks: sparse early frames become whole-specimen crops, and later frames become clustered sub-crops. With tracked masks, a crop is skipped when any nucleus in it lies far from its own track’s median volume, and divisions are deliberately included. Thin contact spurs along a neighboring mask are reassigned to that neighbor when they fit its shape, or otherwise to background. A napari reviewer accepts or rejects each crop and provides grow, shrink, saddle-point split, merge and undo operations for each nucleus. Staging copies only accepted crops, preferring edited masks, and writes a SHA-256 manifest. File-content checksums detect changes to the reviewed training images and masks; they do not establish whether an annotation is biologically correct.

BFS2 computes the training flow targets itself, using Cellpose 4.2.1’s procedure but masking the final gradient to each nucleus (MouseLand/cellpose issue 1486). Without that mask, a target at a contact between two nuclei can point into the neighbor. On six synthetic images of 60 tightly packed nuclei, contact pixels whose target pointed more than 90 degrees away fell from 18 to 23% to 0%, and foreground misassigned in a mask to flows to mask round trip fell from 1.1 to 1.7% to 0.15 to 0.19%. Away from contacts the targets match Cellpose’s to within 10^-9^. These are properties of the targets, not a measured improvement in a trained model. The minimum number of objects per slice is also passed to Cellpose, whose default otherwise removes slices with fewer than five masks.

The eight nuclear and cell benchmark checkpoints predate these training changes. Their saved weights and SHA-256 identities are the reference artifacts for reproducing Figures 2 to 4; retraining with a later implementation is a separate experiment. Sampled slices contained averages of approximately 33 nuclei and 82 cells. The training logs do not establish the number removed by Cellpose’s five-mask default, so no post-filter count is inferred. Figure 6 uses the separately documented curated-crop training workflow below.

Training, validation and test roles should be assigned at the level of independent acquisitions or specimens. Planes or tiles from one volume must remain within its assigned split. A checkpoint selected using a validation set requires a separate test set for an unbiased final estimate. This is particularly relevant when evaluating project-specific adaptation across multiple checkpoints.

### Label-free training, inference and semantic segmentation

BFS2’s label-free workflow pairs transmitted-light inputs with fluorescence targets and supports adaptation of CytoDL-compatible MONAI^57^ DynUNet checkpoints.^59^ The documented training path uses per-volume normalization, volumetric tiles, augmentation and checkpointed optimization. Raw or preprocessed target selection is a recorded design choice. Full-coverage tiling provides systematic spatial coverage of training volumes; its effects should be evaluated independently of changes to loss, initialization or optimization.

The MegaSeg structure-segmentation code and weights are available from the MegaSeg and SubCellSeg repositories^60^ (weights-v1 release).

The nuclear label-free evaluation summarized in the Discussion compared predicted nuclei with fluorescence-reference nuclei in four validation volumes. The Nikon H2B label-free example used the mc_c50 predictor. Raw brightfield inputs were paired with black-reference-subtracted, attenuation-corrected and denoised H2B targets. Fifteen volumes supplied training tiles and four separate volumes supplied validation. Training used 64 × 160 × 160-voxel (Z, Y, X) tiles with base-grid overlap set to zero, GPU-resident sampling, augmentation, batch size 8 and an L1/gradient/boundary loss over 100 epochs. Half of the sampled crops were centered on mitotic objects. The selected checkpoint had the lowest validation loss at epoch 98, after 296,842 crops. In this recorded run, the cosine schedule reached its floor at epoch 89 and subsequently rose because the scheduled step count did not include oversampled crops. The reported checkpoint predates the scheduler correction and was not retrained after it.

Sliding-window predictions used 25% overlap and four windows per batch, with intensity scaling at the 99.5th percentile. The scorer segmented predicted nuclear channels with H2B_3D_compare_cpdino, anisotropy 3.09, flow threshold 0, the default cell-probability threshold 0 (not printed in the saved log) and flow smoothing 2. The same checkpoint produced reference masks from real fluorescence. These comparisons therefore measure agreement between model outputs. Macro AP is the equal-weight mean of per-volume matching-based AP; label-free mAP averages AP across nine IoU thresholds from 0.50 to 0.90 in steps of 0.05. The four validation volumes contain 657, 188, 95 and 85 reference nuclei, respectively, totaling 1,025. The largest volume supplies 64% of pooled objects, so pooled scores are not interchangeable with macro averages. Recall is the fraction of reference nuclei whose best-overlapping prediction reaches an IoU of 0.5, pooled over objects. For mc_c50 it was 0.820 over all 1,025 nuclei and 0.907 for the 793 shallower than 80 μm; for interphase nuclei it was 0.944 (n = 821) and 0.980 shallower than 80 μm (n = 695), and for mitotic nuclei 0.421 (n = 57), with phase labels from a random-forest classifier on the fluorescence channel. The depth-band detection of 0.94 at 0–20 μm (n = 133) with matched IoU of 0.82, the AP@0.5 of 0.929 for the shallowest volume and the reference and predicted volume medians by depth come from the reference arm of the same sweep, n_l1gb_nogate, whose macro AP@0.5, AP@0.75 and mAP were 0.729, 0.488 and 0.469. Across 31 distinct recipe runs, macro mAP spanned 0.4539 to 0.4845. The cell comparison (c_l1 against c_l1gbdice, macro mAP 0.2076 and 0.3336) used a separate holdout, reference model and starting checkpoint, so it is not compared with the nuclear scores. These volumes informed checkpoint and scoring choices. Reference and scorer size-filter and intensity-normalization parity was not recorded. Fragmented reference masks limit interpretation of biological accuracy beyond 80 μm.

The initialization comparison used n_l1gb and n_scratch with the same loss, contrast gate, 14 training volumes and total budget of 270,400 crops, one seed each. Macro mAP was 0.4633 with pretrained initialization and 0.1534 with random weights; macro AP@0.75 was 0.4543 and 0.0474, respectively. The comparison tests initialization at a fine-tuning budget, not scratch training to convergence or the gain over the unchanged released checkpoint. The latter was evaluated in an earlier three-volume comparison with incompletely recorded scoring settings and is not substituted for the four-volume result. The separate Figure S1 demonstration uses the Nikon_40x_WI_l1grad_boundary deployment predictor. The label-free fine-tuning draft of 13 November 2026, from which these values are taken, the selected source records and the original mc_c50 score curve are archived with the manuscript source (reviews/source-evidence/). The BFS2 <u>nuclear training results</u> and <u>whole-cell training results</u> document the checkpoints, scoring conditions and separate recipe comparisons.

At inference, sliding-window prediction assembles and caches complete label-free predicted channels, which can be selected for region detection, segmentation and feature extraction within the same project. Checkpoint information controls the compatible network and inference geometry. The MegaSeg path similarly reconstructs a network from its checkpoint and converts a foreground logit to a semantic mask using a sigmoid and configurable threshold, with overlapping tiles blended during inference.^61^ Virtual channels and semantic masks remain distinct artifact types with their own interpretation and validation requirements.

### Tracking and review

The tracking cost uses displacement as the primary association term and volumetric overlap to refine candidate matches. Let *p*_*i*_ and *c*_*j*_ be the previous and current voxel sets, respectively. Their overlap is

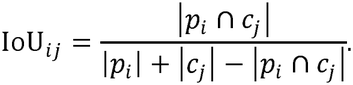

Overlap counting can encode the pair of nonzero labels at each voxel as

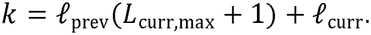

Counting identical keys recovers pairwise intersection sizes, while per-label counts supply the denominator. The current cost builder accepts sparse overlap pairs as well as the dense representation, avoiding allocation solely according to the largest label identifiers.

For centroids expressed in voxel coordinates, the tracker uses an anisotropy-weighted distance

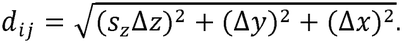

For equal lateral sampling, setting *s*_*z*_ to axial spacing divided by lateral spacing puts this distance in lateral-pixel units; multiplying by lateral spacing gives a physical distance. The search radius and diameter-based gates must use the same coordinate convention. User-facing physical-radius settings are converted accordingly.

On the overlap-qualified path, the association cost is

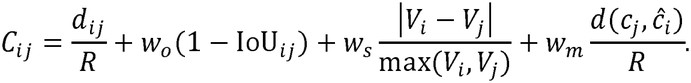

Here *R* > 0 is the search radius, *ĉ*_*i*_ is an optional predicted position, and *w*_*o*_, *w*_*s*_, *w*_*m*_ are overlap, size and motion weights. The registry default overlap weight is 0.10; Figure 5 used 0.03 (see Figure 5 tracking configuration). The registry default size weight is 0.3, and the default motion weight is 0, which disables the motion term. When intensity images are supplied, an optional appearance term adds *w*_*a*_ min(*d*_*a*_, cap) to each candidate pair, where *d*_*a*_ combines the differences in object mean and standard deviation of intensity, each scaled by its robust spread (1.4826 times the median absolute deviation) across the objects of each frame, averaged over the two frames. Despite its legacy parameter name, track_dist_weight_in_cost multiplies the overlap term. At *d*_*ij*_ = *R*, the displacement contribution is 1, whereas the overlap contribution is at most *w*_*o*_.

The overlap-qualified path requires the intersection fraction to pass the configured threshold in both objects:

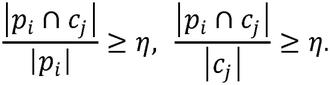

Low-overlap candidates can enter a distance-based fallback with the same distance and zero-IoU terms, plus the optional size penalty. The current fallback does not add the motion-prediction term. Candidate plausibility is checked separately from the association cost.

An equivalent spherical diameter provides an object-scale interpretation:

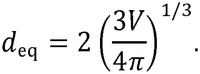

Its units follow those of *V*: physical volume yields physical diameter, whereas voxel count yields an equivalent diameter in voxel units. The implemented jump gate uses a representative diameter *d*_base_ in tracker units, falling back to the search radius when unavailable:

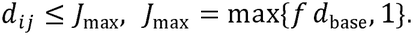

The jump factor *f* and optional axial-step bound are configurable. Frame-to-frame matching is a linear assignment problem, classically associated with the Hungarian method.^62^ The historical problem formulation and the solver implementation are distinct. The implementation solves an augmented assignment in which leaving any object unlinked is itself an option, at half the link-acceptance cost for each unlinked object, so a link is chosen only when its cost is below that threshold. It solves one connected component of linkable pairs at a time, because pairs that share no object never compete. Components of up to 4,096 nuclei are solved densely with SciPy’s linear_sum_assignment; larger components are solved on their candidate pairs alone with SciPy’s sparse LAPJVsp solver (min_weight_full_bipartite_matching).^56^ When object positions are available, a component of more than 20,000 nuclei is first solved in overlapping spatial tiles. The combined tile links are kept only if the residual network of the equivalent minimum-cost-flow problem has no negative cycle, which certifies them optimal for the whole component; this is checked by Bellman-Ford relaxation with at most 200 sweeps, and the component is otherwise solved whole. The optimal cost is unchanged, although among exactly tied optima the selected links can differ. Components of this size do not arise in the lattice, TRIF or untiled CTC sequences analyzed here. On one synthetic frame pair with 50,000, 100,000 and 200,000 nuclei per frame, certified tiling reduced assignment time from 4.8, 16.9 and 65.3 s to 0.7, 1.8 and 4.0 s, and every tiled solution was certified. Assignment is followed by repair operations for unmatched detections and candidate divisions. Distance rescue and gap closing use proximity and volume-consistency gates. For a gap of *k* frames, the span-adjusted jump gate is

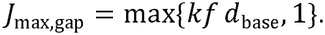

Divisions are recorded as parent and child links, and a closed gap appears as missing timepoints within a track; an optional per-link table records the cost terms and runner-up candidates of each link, so that inferred continuations can be inspected. Lineage review identifies interrupted continuations, repeated relabeling and suspicious transitions, linking these events back to possible segmentation failures.

Corrective second pass. Some segmentation errors show up only in a completed track: a nucleus that shatters for a few frames, a nucleus that absorbs a neighbor, or a bright fiducial bead tracked as a cell. BFS2 therefore supports two-pass tracking correction. The first pass links the segmentation masks unchanged. Each enabled corrective gate is then planned from that same first-pass result, and a single second pass applies every planned correction as the masks are loaded, in a fixed order: bead removal, mitotic resplitting, fragment correction, fragment rejoining, then merge splitting. Planning every gate from the first pass keeps per-frame statistics fixed; for example, a frame’s median nuclear volume does not change when another gate removes or adds objects. Plans are keyed on timepoint and segmentation label, not on track identifiers, which change between passes, and a planned correction that can no longer be applied is skipped with its reason logged. A merge-split target on a label that a mitotic resplit redivides at the same timepoint is dropped.

The optional bead filter marks a detection as bead-like when its volume is below a set limit and its 99th-percentile intensity reaches a set absolute threshold. It removes detections only from tracks that are bead-like for at least 80% of their detections, live for a minimum number of frames and move less than a set mean centroid step per frame, and only within runs of a minimum number of consecutive bead-like frames, because an anaphase daughter can be bright and small for several frames. Up to a set number of bead tracks that span the whole series, move no more than 3 μm in any single frame and never come within 10 μm of a nucleus are kept as stage-drift fiducials, ranked by depth. Fragment rejoining finds pieces of a shattered nucleus, smaller than half the frame’s median nuclear volume and lying inside one established previous-frame nucleus, whose short tracks would otherwise be removed by the track-length gate, and merges them back into the surviving nucleus; it refuses when the pieces and survivor together hold at least 85% of the predecessor’s previous-frame volume, because a division conserves volume. Merge splitting finds an object that has absorbed neighboring nuclei from the previous frame and splits it by seeded watershed^63^ from those predecessors. It requires a volume step to at least 1.6 times the median of the track’s preceding three detections and at least 1.5 times the frame median, at least two predecessors whose tracks each live for a minimum number of frames, and a volume of at least 1.4 times the track’s own lifetime median; the lifetime median is used because a short rolling baseline moves with the defect it is meant to detect. Two further gates were not used for Figure 5. Fragment correction merges short-lived, small over-segmented pieces. Mitotic resplitting detects a bright mitotic track that loses volume while a neighbor within 15 μm gains a matching volume, and redivides their union by seeded watershed on the image; it is unavailable with the out-of-core tracking option used for volumes that exceed the configured memory budget.

Separately from the second pass, continuation merging folds a track that ends into a single child track that starts within a set number of frames and distance and keeps a set range of the parent’s volume, or that dips below that range and recovers to at least 0.8 of the parent’s volume within two frames; children near half the parent’s volume are left as divisions. It runs before and after the track-quality filter. A curated lineage in BFS2’s object-to-track table can also be imported to regenerate the tracked masks, tracking data and GEFF graph; a file that names a detection the run does not have is refused, and the run’s own result is kept. Registry defaults leave every corrective gate and continuation merging off; the values used for Figure 5 are listed under Figure 5 tracking configuration.

The description above covers the association cost, assignment, gap closing and corrective passes. On BFS2 main at commit 51c3a5e59, the default configuration also applies the following steps. Before distances are measured, each previous centroid is displaced by the median movement of neighboring links, which corrects for local tissue flow. After assignment, links are re-examined against appearance history, voxel support and relative motion. Division candidates are tested by three refuters: a daughter entering from the image border, the correlation of image footprints, and a learned division veto (described with the Cell Tracking Challenge comparison). After tracking, outlier steps are split, crossed sisters and false divisions are repaired, terminal merges are protected, and a daughter that re-fuses into its sister within one frame is removed as a division. Links are committed within a six-frame window. Out-of-core tracking, division recovery, phenotype-gated splitting and tracking profiles are optional.

Current division review and endpoint accounting are described below. Tracking outputs distinguish detections, trajectory IDs and lineages. The Cell Tracking Challenge supplies a separate benchmark framework; division-event metrics are not substituted for its general tracking scores.^33^

### Feature extraction, annotation and classification

GPU measurement modules implement intensity, size and shape, texture, granularity, radial distributions, colocalization and multi-mask measurements, with CPU handling where supported or required. Available features depend on the representation and dimensionality of the selected images and masks. Measurement settings, spatial calibration and mask provenance accompany interpretation of the resulting tables. The GPU functions are reimplementations written for BFS2 that follow the CellProfiler measurement definitions, so no CellProfiler connection is required. The CPU-only cp_measure package informed these implementations and supplies the feature names and the CPU fallback path; reusable GPU image processing is also exemplified by CLIJ.^22,23,64^

The napari annotation interface presents project objects with their source images and supports image-context and contact-sheet review. Biological class labels are kept distinct from quality-control labels such as incomplete or low-quality objects. Users define multiclass labels and train an implemented classifier through the graphical workflow; the saved model retains the feature schema needed for inference, and annotation versions and training manifests record the examples used.^27^ Optional GPU classifier backends are available for particular estimator families; the workflow does not make every classifier a GPU implementation. Cross-project and batch-aware validation should keep correlated objects from the same experimental unit together when estimating transfer to new data.

Supported estimator families include random forests, extra trees, gradient boosting, support-vector machines, logistic regression, nearest neighbors and ridge classification, with additional optional backends. These capabilities make scikit-learn-based classification reusable within volumetric analysis.^28^

The preprocessing-classification comparison holds masks fixed across image variants. Shape-derived features are consequently constant, while intensity-dependent features may change. Agreement is computed relative to the fully restored condition and reported by class where available. This design measures sensitivity to image preprocessing under fixed segmentation geometry; it does not determine which condition is biologically correct.

Texture and colocalization measurements retain their established statistical meanings. Co-occurrence texture descriptors follow the framework introduced by Haralick and colleagues.^65^ Dual-channel spatial analysis has a long history in three-dimensional confocal microscopy, including the replication-pattern study of Manders and colleagues.^66^ Manders’ later fractional-overlap coefficients and the automatic colocalization approach of Costes and colleagues provide distinct measures of channel association.^67,68^ The selected statistic, background treatment and measurement region must accompany interpretation; a common object mask alone does not make these measures interchangeable.

### Quantitative morphology and trajectory descriptors

Morphological measurements and mask operations use the established framework of mathematical morphology.^63^ For a labeled object with *n*_*i*_ voxels and sampling intervals *s*_*x*_, *s*_y_, *s*_z_, calibrated volume is

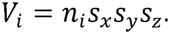

The current GPU size-and-shape module estimates surface area by counting exposed voxel faces and weighting each face by its physical area:

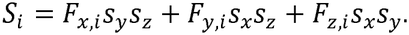

Here *F*_*x*,*i*_ counts faces normal to the X axis, and similarly for Y and Z. Faces abutting a different label or background contribute to the surface of the object. This discrete estimator is sensitive to voxelization and orientation. The associated sphericity is

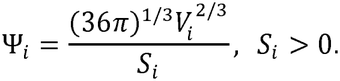

The continuous formula gives one for a perfect sphere; a voxel-face estimate should not be described as exact surface area. The implementation uses calibrated volume for this calculation even where a separate volume output is stored as voxel count.

Object shape can also be described using the covariance of voxel coordinates about their centroid *μ*_*i*_:

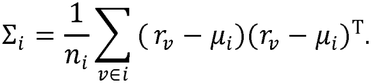

For eigenvalues *λ*_1_ ≥ *λ*_2_ ≥ *λ*_3_ ≥ 0, an equivalent uniform ellipsoid has principal-axis lengths

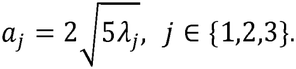

The largest-to-smallest-axis eccentricity used in the original mathematical description is

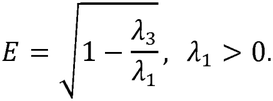

This is a covariance-based shape descriptor, not the eigenvalue formula for the mechanical inertia tensor. The current GPU module derives its axis lengths from voxel-coordinate moments; physical interpretations require coordinate calibration. Feature names and availability vary between the 2D, 3D and projected measurement paths. Similarly, a voxel bounding-box occupancy proxy in the GPU path must not be interpreted as an exact convex-hull solidity.

For trajectory analysis, the definitions of velocity, directional persistence and mean squared displacement make temporal sampling explicit. Given calibrated centroid *r*_*t*_ and frame interval Δ*t*,

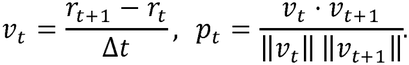

Persistence is undefined when either velocity is zero. For lag τ = *k*Δ*t*, mean squared displacement is

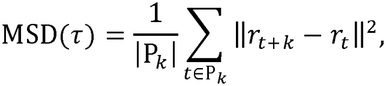

where P_*k*_ contains valid within-track pairs separated by that lag. The idealized relations MSD(*τ*) ∝ *τ* for diffusion and MSD(*τ*) ∝ *τ*^2^ for constant directed motion are interpretive models, not conclusions from the lineage-QC counts. Gap handling, minimum track length and spatial calibration must be specified when reporting these descriptors.

### Plugin interface and artifact export

A BFS2 plugin subclasses the plugin interface, declares its configurable widgets and implements its analysis function. Widget declarations include parameter keys, types, defaults and, where applicable, bounds or options. These declarations generate graphical controls and namespace entries in the saved configuration. Package and project discovery provide access to reusable and experiment-specific extensions.

Plugin results contain success information and typed artifacts such as images, labels, tables, plots, arrays and metadata. Artifact records support manifest generation and postprocessing discovery. OME-Zarr conversion discovers eligible image and label products, constructs multiscale outputs and writes spatial and temporal metadata as supported by the source. Tables, trained models and other non-image products retain their appropriate file representations and are included through complementary project records. OME-NGFF specifies image-oriented interoperability, while GEFF provides a graph-exchange representation for tracking data.^20,69^ The BFS2 tracking exporter can write GEFF when that option is enabled; it is a separate product from image and label export.

### Container and cluster execution

Docker packages the software environment for reproducible deployment, with model files and data supplied through the configured image or mounts. The Beaker specification generator records resource requirements and replica configuration, including supported H100 GPU requests. Input files can be partitioned across replicas, while local GPU scheduling handles supported stage-level concurrency. This is file-level parallel processing; it is distinct from distributing a single volume or a single training job across multiple nodes.

### Timing analysis

The repeated benchmark of 22 October 2026 used one RTX PRO 5000 Blackwell GPU (48 GB; driver 610.47), one inference slot and the same 197 × 810 × 803-voxel source stack for nuclear and cell segmentation (BFS2 commit 2f8bea617). The matched comparison held ROI cropping, twofold downsampling, checkpoints, harmonization and other parameters fixed, changing only the inference backend. Across two runs per backend, mean inference time was 172.478 s for PyTorch and 54.301 s for TensorRT; mean wall time was 192.30 and 78.15 s, respectively. Ratios of these means give 3.18-fold inference and 2.46-fold wall-time speedups (Figure S10; Table S4). Timings exclude one-time engine construction. Each run followed 120 s GPU idle time and a fixed PyTorch-then-TensorRT order. In the saved harmonized masks, all 181 nuclei and 198 cells matched one to one at IoU greater than 0.5. Mean matched IoU was 0.9995 for nuclei and 0.9992 for cells, with foreground Dice 0.9999 and 0.9998. These are agreement measures against PyTorch outputs. TensorRT repeat and engine-build/cache comparisons were byte-identical across all 12 checked mask pairs. Full-resolution backend outputs were close but not identical (193 versus 192 nuclei and 238 versus 240 cells), so the matched twofold-downsampled comparison is reported separately from spatial-sampling changes. Timing logs report 176 nuclei before harmonization in the matched PyTorch case; the 181-object comparison uses the saved masks after harmonization. Original logs, configurations, comparisons and earlier benchmark snapshots remain archived.

### Determinism and engine rebuilds

TensorRT selects layer kernels by timing candidate implementations. Reusing a saved engine produced identical arrays; rebuilding requires the retained builder timing cache, batch size, GPU architecture and TensorRT version. BFS2 saves the timing cache beside each engine and replays it when compatible. Repeated denoising and segmentation builds with cache replay gave identical outputs on the tested frames (Figure S10C). The separate matched-backend benchmark in Timing analysis measures agreement with PyTorch. Original engine plans and run configurations identify the exact outputs used in the figures.

Engine workspaces are 70% of free GPU memory, capped at 12 GB. Label-free engines are built on first use, one at a time, and a failed build is not retried until more memory is free.

Segmentation and label-free inference fit their batch sizes to available GPU memory. Because batch size changes rounding (batches of 8 and 32 differed in 0.15% of voxels), an identical batch size should be retained for cross-machine mask comparisons. Fragment merging streams z-slabs with a one-plane halo and supports out-of-core masks. On a 702 × 970 × 1014 frame it used 0.44 GiB of GPU memory instead of 9.66 GiB; whole-run peaks fell from 12.1, 13.4 and 12.4 GB to 5.2, 6.3 and 5.6 GB in three configurations, with bitwise-identical masks.

Figure 1 and Figure S1 image preparation and rendering

The restoration example uses the complete saved field 3500008568_20260501_25_5_S21 at T0001, with co-acquired H2B (C1) and CAAX (C0). Native dimensions are 221 × 807 × 917 voxels at 0.5 × 0.1625 × 0.1625 µm sampling. Lossless display assets use twofold point sampling in Z, Y and X, without averaging, smoothing or cropping. Orthographic maximum-intensity views share elevation 8^°^, azimuth −65^°^ and roll 0^°^, with physical aspect preserved. Rays use nearest-neighbor samples every 0.325 µm. Wireframes and 20 µm X-direction scale bars are projected into the same view; no synthetic noise or mask substitutes are used.

For intensity *I*, display limits *L, U* and exponent *γ*, displayed brightness is

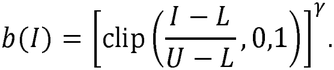

This mapping is applied identically at every depth. Raw H2B uses a display LUT spanning 90 to 180 camera intensity counts and raw CAAX 90 to 716, both with gamma 0.5. Black-reference-subtracted and attenuation-corrected views share limits within each channel: 18 to 80 for H2B and 16 to 616 for CAAX, with gamma 1.5. These limits use the black-reference-subtracted background-corner 99th percentile and whole-volume 99.99th percentile. Denoised limits are 0 to 60,089 for H2B and approximately 0 to 35,661 for CAAX, with gamma 1. Different stored scales and display windows preclude quantitative brightness comparisons across channels or all stages. Display mapping does not modify the source arrays.

The fluorescence column uses restored H2B and CAAX from 3500008161_20251118_Nikon1_25.23_40.6_S0 at T0001, native plane 100 (50 µm), selected from planes 30, 50, 70, 100, 130 and 160 for legible nuclear and cell sections. The archived project run used the fine-tuned nuclear cpdino checkpoint `H2B_3D_compare_cpdino` and the cell CPSAM checkpoint `cpsam_20250930_083829,` with cell-probability thresholds −3 and −4, respectively. Both used 3D flows, twofold downsampling, anisotropy 3.089, and flow smoothing of 1 in z and 0 in xy. Nuclei were harmonized by cells with neighbor reassignment, retaining unmatched objects. The displayed masks retain every saved label. Native dimensions are 305 × 994 × 916 voxels at 0.5 × 0.162 × 0.162 µm.

Figure 1C classification uses scene 3500008161_20251118_Nikon1_25.23_40.6_S8 at T0001, native plane 76 (38 µm; volume 211 × 969 × 1033 voxels). The plane was selected from S8, S13 and S17 for legible prophase, metaphase and telophase predictions; it is not a class-frequency or accuracy sample, and all labels are retained. Replaying the archived random-forest checkpoint (random_forest_classifier_20260814_084058) on the saved features with scikit-learn 1.9.0 reproduces every saved class and class probability exactly. Recomputed object volumes agree with the archived feature table within 0.001 µm^3^. Class colors show predictions, not human-validated phenotype accuracy. The saved source hashes, plane and crop accompany the figure.

Figure 1C tracking uses the retained Figure 5 BFS2 lineage output. The overview highlights the whole family of parent track 11, including later descendants. The inset enlarges the 11 to 147/148 division at T104/T105, beside native-plane parent and daughter crops that use the same tracked IDs. This spatial and temporal illustration is not an additional accuracy measurement. The fluorescence and classification columns are separate scenes of one Nikon acquisition; the tracking column is a separate lattice acquisition.

The label-free column in Figure S1 uses the same acquisition as the TOM20 column, 3500008832_20260623_F7_10, scene 0, first timepoint (71 × 741 × 701 voxels; 0.3 × 0.1625 × 0.1625 µm). Raw brightfield C0 is shown with label-free nuclear C2 and cell C3 predictions from Nikon_40x_WI_l1grad_boundary over the complete saved 741 × 701 field at plane 45 (13.5 µm). Instances use cpdino at cell probability 0 with nuclei-by-cell harmonization and no boundary adjustment. Masks are drawn at 50% opacity over the predicted channels, and native label IDs are shown without repair or regeneration. The label-free and TOM20 columns share a specimen but are workflow examples, not a paired accuracy comparison.

The structure column in Figure S1 uses the denoised TOM20 volume from 3500008832_20260623_F7_10, scene 0, channel 1, first timepoint (71 × 741 × 701 voxels). Zero-based half-open overview bounds are Z[0:71], Y[114:626], X[94:606]; inset bounds are Z[19:49], Y[319:393], X[219:293]. The inset center was selected from the label bounding-box center nearest 50% Z, 50% Y and 35% X, without scoring segmentation agreement. It contains 37 positive Nellie IDs and spans 9 × 12.025 × 12.025 µm. Views share elevation 30°, azimuth −60°, roll 12° and physical proportions without axial exaggeration. Overview/inset scale bars are 10/2 µm along X. Equal outer tiles preserve aspect using black padding.

The TOM20 intensity view uses front-to-back emission/absorption rendering with trilinear samples every 0.3 µm. Intensities are normalized to [0,29507], the full-volume 99.5th percentile, and clipped to [0,1]. For normalized intensity *s* and sampling step Δ, opacity is 1 − exp(−*s*^2^Δ/µm) and grayscale emission is 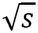. MegaSeg uses its saved epoch-750 DynUNet with z-score normalization, sigmoid threshold 0.5 and 32 × 128 × 128-voxel windows with 25% overlap at native resolution. Semantic foreground is gold. Nellie instance colors are deterministic by original instance-mask ID, excluding red; IDs retain the same colors across overview and inset. Native binary masks yield 0.5 isosurfaces without smoothing, decimation, downsampling, filtering, merging or reassignment; padding closes surfaces at crop edges. The saved labels are unchanged. Displayed coordinates use the project calibration of 0.1625 µm XY and 0.3 µm Z. Source hashes, run receipts, cameras and transfer functions accompany the figure assets; historical receipts without original output checksums are distinguished from current file hashes.

Matched nuclear and cell benchmarks for Figures 2 and 3

Each figure contains 400 predictions: 25 scenes at each of two irradiances, four fine-tuned models and raw/restored inputs. CPSAM, CPSAM v2, cpdino and cpdino-ViT-B retain the same restored-trained checkpoints across inputs and acquisitions. Inference uses anisotropy 3.09, twofold downsampling and Z/XY flow smoothing 2/0. Figure 2 H2B nuclei use cell-probability threshold 0, without cell-guided harmonization. Composite CAAX/H2B cell inference uses threshold −6, followed by cells-by-nuclei harmonization and expansion over protruding nuclei. The separate guiding cpdino nuclear masks used for cell harmonization have threshold −3 and smoothing 1/0; they are not the threshold-0 nuclear benchmark predictions. Unmatched cells remain and experimental fragment merging is disabled. All predictions use the corrected TensorRT mixed-precision engines at BFS2 commit `defadd9e6`, batch size 32 and Cellpose’s tile placement. CPSAM and CPSAM v2 use 256 × 256 tiles; cpdino and cpdino-ViT-B use 384 × 384 tiles. The rerun used PyTorch 2.15.0 with CUDA 13.4, TensorRT 11.4.0.106 and Cellpose 4.2.1.1. Numerically sensitive normalization, softmax and GELU operations remain in FP32 while matrix operations use FP16. The standard version-5 engines are distinct from the optional stricter exact mode. Saved input arrays, crop coordinates and model checkpoints were verified unchanged in all 800 Figure 2/3 cases. The resulting figures and tables come from figure-repository PR #17 (merge commit `4955410`), whose source tables at `c04beb0` feed the restoration statistics; superseded pre-fix TensorRT outputs do not enter this manuscript update. The benchmark receipts retain engine and application identities; current releases reproduce this layout with `seg_tile_grid=cellpose`.

Each scene’s restored cpdino output defines the common model-derived reference, including cell harmonization for Figure 3. Its restored self-comparison therefore gives AP, reference recall and mean best-overlap IoU of 1 by construction. This designated reference does not establish independent biological accuracy or an optimal model. Reference and prediction labels are independently filtered at a minimum of 2,000 native-grid voxels and an eight-pixel XY-border exclusion; axial boundary objects and all scenes remain. Retained reference counts are 7,744/4,673 high/low nuclei and 7,151/12,029 high/low cells.

Irradiances use the 450 × 450 µm illuminated field for both acquisitions: 1,820/224 mW/cm^2^ at 640 nm for H2B and 1,120/140 mW/cm^2^ at 488 nm for CAAX. Different specimens were imaged at each irradiance, and the low-irradiance H2B and CAAX cohorts are different acquisitions. Twenty-three high-irradiance volumes supplied training slices for each compartment, so the higher-irradiance cohort includes training scenes. Scene-mean AP uses one-to-one 3D IoU matching; depth summaries use reference centroids in 10 µm bins with at least 30 references.

Figure 2 and 3 image selection and display

Figure 2 retains high-irradiance S24 and low-irradiance S21 at 25 and 85 µm, displaying complete saved XY fields. Figure 3 retains S00 at each irradiance at 15 and 95 µm; its enlarged montage also shows 45 and 75 µm. Raw/restored and both models share native single-plane XY/XZ/YZ coordinates. Magenta is the scoring reference, yellow the CPSAM prediction on the displayed input, and white coincident contours. Eligibility is applied to full 3D labels before slicing. Pixel-face vector interfaces are unsmoothed, with strokes of at least 0.5 pt; contours are not projected through slabs.

Nuclear orthogonal details span approximately 50 µm. The low-power 25 µm insets pass through native y=180, x=430. Other centers use the reference-plane label centroid nearest 25% field height and 47% width among labels with at least 80 plane pixels, without ranking CPSAM agreement. Nuclear display limits are the pooled XY-plane 1st/99.5th percentiles for each raw/restored condition, shared with orthogonal views.

Cell XY crops contain the largest connected full-depth reference footprint after six-pixel closing and a 10% margin, bounded by the saved field. Positions remain those selected spatially from the historical reference for the preceding review, independently of agreement. Orthogonal centers use an actual voxel of the reference-plane cell nearest 25% height and 47% width, among cells with at least 80 plane pixels. Detail windows start at approximately 50 µm and expand to include the centered reference/current-model labels’ complete 3D bounds plus 5 µm margins, bounded by the acquisition. Neighbors may cross the detail-window edge. Cell display limits pool the four XY depths at 1st/99.7th percentiles within each irradiance/input and are shared with XZ/YZ views. Display crops never affect scores. XY bars are 20 µm for nuclei and 40 µm for cells; orthogonal bars are 10 µm. Coordinates and source hashes are retained with the lossless assets.

Figure 4 evaluation methods

Per-case evaluation and display procedures, including the enlarged companion that shows both irradiances, are in docs/figure4-evaluation-methods.md in the figures repository at the tagged submission commit. Nuclear and cell probability thresholds are 0 and −6; nuclear masks have no cell-guided harmonization and cell masks use cells-by-nuclei harmonization.

### Experimental design and inference

The benchmark comprises 800 cases: two compartments, two irradiances, 25 scenes per compartment and irradiance, two fine-tuned models, and four cumulative preprocessing stages. CPSAM and cpdino checkpoints trained on restored inputs are held fixed across raw, black-reference-subtracted, additionally z-attenuation-corrected, and additionally denoised inputs.

The comparisons use the same 25 scenes at every stage; neither scenes nor reference labels are removed to improve scores.

Inference uses TensorRT, anisotropy 3.09 and 2× downsampling. Nuclear inference uses cell-probability threshold 0, Z/XY flow smoothing 2/0 and no cell-guided nuclear harmonization. Cell inference uses composite CAAX and H2B inputs at the same preprocessing stage, threshold −6 and Z/XY flow smoothing 2/0. Cells-by-nuclei harmonization expands cell boundaries to cover protruding nuclei. The separate cpdino nuclei that guide CAAX cell harmonization use threshold −3 and Z-flow smoothing 1, as verified in the Figure 3 and ablation receipts. These guiding masks are distinct from the threshold-0 H2B benchmark predictions. Unmatched cell labels are retained and experimental fragment merging is disabled. Masks are stored losslessly.

H2B irradiances are 1,820 and 224 mW/cm^2^ at 640 nm (November 2025 and May 2026); CAAX irradiances are 1,120 and 140 mW/cm^2^ at 488 nm (two November 2025 acquisitions). Physical depths and volumes use each scene’s recorded voxel spacing. Checkpoints, source settings and input corrections are recorded in the archived input and crop audit. The regeneration record identifies the current producing code, engines and regenerated outputs.

### References, eligibility and scoring

Each scene’s completed restored fine-tuned cpdino prediction is the fixed reference for all stages and both models. This is model agreement, not independent human-validated segmentation accuracy. Restored cpdino is a self-comparison except where a full-field corrected prediction is compared with a regenerated reference using the archived crop definition, as described below.

Both reference and prediction masks are filtered in full 3D: retained objects have at least 2,000 native-resolution voxels and do not intersect the excluded eight-pixel XY image-edge margin. AP at each IoU threshold uses one-to-one instance assignment:

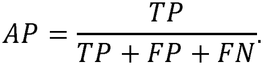

Each scene is the unit of the AP summary; curves show scene means and SEM across 25 scenes. The contextual 0.743 inter-annotator AP@0.5 is the agreement between two human annotators on the updated 2D Cellpose test set reported for Cellpose-SAM^14^.

For a retained reference object, best-overlap IoU is the maximum IoU with any eligible prediction. Panel E counts references with best-overlap IoU below 0.5, including zero overlaps. This per-reference rule differs from AP’s one-to-one assignment. Panel F averages the full volume of the best-overlap predicted object divided by reference-object volume, expressed as a percentage, only for references with best-overlap IoU at least 0.5. Ratios above 100% are valid and do not denote recovered reference-voxel fractions. Undetected references are included in E but excluded from F. Depth is the reference z-centroid; bins are 10 µm and require at least 30 eligible references for E or 30 detected references for F. These denominators must remain distinct.

### Fixed references and crop control

For high-irradiance CAAX scene F3-H-S10, the registered crop correction evaluates both models over the full axial field at all four preprocessing stages. The reference retains the original reference-crop definition, regenerated with the current restored-cpdino engine, and contains 170 eligible cells. Corrected restored cpdino is therefore not an identical-mask self-comparison for this scene. All 800 ablation cases and their reference masks use the current rerun; the other 792 cases retain their archived input and ROI settings. The score table and correction receipts identify these inputs.

### Image selection and display

Main-page examples are low-irradiance H2B F2-L-S21 at z=85 µm and CAAX F3-L-S00 at z=95 µm. The enlarged companion adds F2-H-S24 and F3-H-S00 at the same depths. These scenes and coordinates were carried forward from Figures 2 and 3 without ranking their stage-specific scores.

All stages use their own image and CPSAM prediction against the fixed restored cpdino reference, sharing physical coordinates, crop bounds and scale. Eligibility is applied to full 3D labels before slicing. Native XY, XZ and YZ sections are used without slab projection. Label interfaces are continuous vector paths on pixel edges; mask geometry is not smoothed or modified. Magenta denotes reference, yellow prediction, white coincident contours and cyan section locations.

Display windows are the pooled shallow/deep XY-plane 1st/99.5th percentiles for H2B and 1st/99.7th for CAAX, calculated separately for each stage and shared with its orthogonal views. They support boundary inspection, not quantification of intensity gain. XY scale bars are 20 µm for H2B and 40 µm for CAAX; orthogonal bars are 10 µm. Image metadata records coordinates, limits, eligible labels and image/mask SHA256 identities.

### Separate classifier analysis and audit

Exact mitotic-phase agreement is distinguished from binary mitotic retention. Figure 7 replaces this companion with stage-specific classifiers scored against human annotations, still on shared fully preprocessed masks.

A separate historical classifier analysis used common masks across image variants. Agreement with the fully restored condition is 92.9 to 93.4% at higher power. Restricting the analysis to objects called mitotic by the restored-condition classifier reveals much greater sensitivity: agreement is 36.8% on raw input, 38.2% after black-reference subtraction and 43.9% after attenuation correction. At lower power, those values decline from 31.5% to 27.6% and 25.8%. Intermediate corrections can therefore change phenotype calls without improving agreement with the restored-condition output.

This experiment measures processing sensitivity, not independently annotated classification accuracy. Of 300 classifier features, 96 are fixed by the shared masks and account for 48.4% of the fitted model’s feature importance, including 17 of its top 20 features. The experiment consequently omits the additional effects of missing objects and altered geometry when each variant is segmented separately. A direct end-to-end comparison would require per-variant masks, overlap-based annotation transfer and undetected annotated objects counted as errors. It cannot be replaced by a pooled agreement score dominated by common phenotypes.

Figure 5 evaluation methods

Figure labels abbreviated as BFS refer to BFS2 throughout this manuscript.

Figure 5 compares BFS2 and HOCT over T100-T299 of the H2B-labeled AICS-0061 colony acquired on 26 June 2026. Both trackers received the same restored images and initial segmentation masks. Archived input, output and review-file identities are retained with the figure data.

### Figure 5 tracking configuration

The request was resolved from the project parameter file and archived with the run as `resolved_request.json`. Distances were physical, at 0.145 µm isotropic voxels. The search radius was 9.5 µm, the jump factor 1.8, the maximum axial step 10 µm, the minimum bidirectional overlap fraction 0.05, the overlap weight 0.03, the size weight 0.5 and the intensity-appearance weight 0.03, with intensity images supplied for all 200 frames. Linking skipped at most 2 frames. Gap closing spanned up to 6 frames. Tracks shorter than 3 frames or with more than 20% gap frames were removed. Division calls required at least 5 frames between divisions, a daughter size ratio of 0.3 and a distance factor of 1.5. Division recovery accepted daughters within 11 µm whose summed volume was 0.6 to 1.25 times the parent’s. The corrective second pass applied the bead filter, fragment rejoining and merge splitting. The bead filter removed detections smaller than 600 µm^3^ with 99th-percentile intensity of at least 48,000 that had stayed bright and small for at least 3 consecutive frames, on a track that lived at least 10 frames with a mean centroid step of at most 2.5 µm per frame; up to five bead tracks were kept as drift fiducials. Merge splitting required predecessor tracks of at least 5 frames and at least 1.4 times the lifetime median volume, with the step ratios given above. Continuation merging was on (2 frames, 15 µm, volume ratio 0.7 to 1.4). Fragment correction and mitotic resplitting were off.

From the first pass, the run planned removal of 356 bead detections over 178 timepoints, with five fiducial tracks retained, rejoining of 338 shattered nuclei over 150 timepoints and splitting of 14 merged objects over 22 timepoints. In the second pass, continuation merging folded 3 tracks before and 2 after the track-quality filter, which removed 71 short and 24 gappy tracks and kept 376 of 471. The output contains 374 tracks and 38,145 detections; the five fiducial tracks (1,000 detections) are excluded from the tracking statistics. These counts and the run time of about 29 min are from the 22 October run at `8ec5ffe7`. The run republished from `1f79d49aa`, with the same masks and parameters, contains 374 tracks and 38,143 detections, took 68 min and gave byte-identical scoring tables. Tracking presets are optimized for the dataset type, because nuclear size, time interval and voxel sampling differ between specimens and microscopes. The registry defaults (25 µm radius, overlap weight 0.10, all corrective gates off) are the configuration used for the Cell Tracking Challenge comparison. The lattice tracking profile reproduces these settings except the optional bead-filter settings, which are dataset-specific, and was applied to this Zeiss lattice light-sheet acquisition. The corrective second-pass steps and their thresholds were developed on this movie with the reviewer’s verdicts, so Figure 5 is a development dataset for BFS2 and not a held-out test. Reproduction retains the saved parameter file, Cellpose tile grid and original engine plans.

### Review set and annotation handling

The final human lineage review combines the 76-case BFS2 sheet, 96-case HOCT sheet, eight earlier HOCT start reviews, 28 HOCT link reviews and six BFS2 terminal-track reviews. Full tables preserve direct verdicts, earlier scored confirmations, biological-label transfers, notes and correction fields. A biological-label transfer certifies an object’s class. Good division verdicts confirm displayed identities and timing under the agreed abbreviated protocol. A call that the reviewer rejected with a note but without naming a biological class is counted as a rejection, and no class was assigned to it afterward.

The common positive reference contains 106 unique confirmed divisions (105 BFS2-confirmed proposals plus one confirmed HOCT proposal). The negative reference comprises 89 reviewed time windows in which the reviewer confirmed that no division occurred: 14 from earlier reviews and 75 HOCT division calls that the reviewer rejected. Seventeen separate follow-up cases assess identity continuity, transient merges, bead separation and segmentation changes. Because this pooled reference was built by reviewing the divisions that either tracker proposed, a division missed by both trackers would not appear in it. BFS2 and HOCT proposals were reviewed on separate sheets, so the reviewer was not blinded to the proposing tracker.

### Event matching and metric definitions

Reference locations are archived mother centroids immediately before daughter birth. Predicted birth must occur within one frame of the reference birth, with a predicted mother or daughter within 8 µm. The same rule applies to both trackers. Each prediction is assigned at most once. Confirmed positive matches are assigned first and cannot also become false predictions in neighboring rejected-event windows. Earlier broad negative timing bounds are retained.

This measures nearby linked division occurrence, not independently matched daughter identities or mother-mask overlap. Every archived binary prediction is resolved. The current counts are:

| Tracker | Predictions | TP | FN | FP | TN |
|---|---|---|---|---|---|
| BFS2 | 107 | 106 | 0 | 1 | 88 |
| HOCT | 157 | 75 | 31 | 82 | 7 |

TN denotes a reviewed negative window without an unmatched false prediction, not all non-dividing cells. HOCT false predictions comprise 75 direct rejections and seven matches to earlier non-division windows.

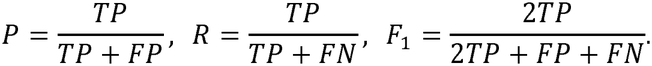

BFS2 precision, recall and F1 are 0.9907, 1.000 and 0.9953, respectively. HOCT values are 0.4777, 0.7075 and 0.5703. Precision covers all binary predictions; recall and F1 use the joint reviewed reference. These are division-event metrics, not the whole-movie CTC tracking accuracy (TRA), detection accuracy (DET), combined linking and biological score (CLB) or general link accuracy. Historical 39-event CTC marker results and the original July 300-frame dataset remain separate. The current false-positive BFS2 event is the reviewed T278 call, not a CTC exclusion. Exact event IDs and matching evidence are retained in the corrected-run archive.

### Noncell filtering and lineage accounting

Cumulative IDs count trajectory segments, not distinct biological cells. BFS2 writes 374 IDs; 20 confirmed whole noncell tracks are removed, leaving 354. Confirmed bead observations in mixed tracks are excluded individually by human annotation, retaining nuclear observations for the tracker comparison. Archived HOCT output already excludes fiducials; 39 reviewed noncell tracks (20 beads, 19 debris) are excluded from 516 IDs, leaving 477. Exclusions transfer through documented unchanged segmentation observations rather than nearest unrelated nuclei. Fragmentation, identity discontinuities and false divisions remain counted after these exclusions.

The 131 starting cells and 106 confirmed divisions define the budgets:

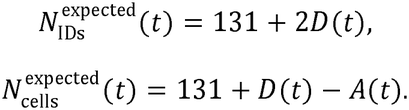

At T299 these are 343 cumulative IDs and 235 viable cells after two distinct annotated apoptotic deaths; the unadjusted cell budget is 237. Human verification confirmed that no other cells entered or exited the imaging volume, and the count is based on the reviewed cell-division events. Apoptosis does not remove already-created IDs. The loss is applied at each cell’s first absent frame, T176 or T179, rather than claiming an exact death-onset time. Debris fragments are not independently counted as deaths.

The filtered graph identity is:

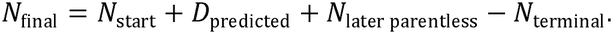

It yields BFS2 131 + 107 + 6 − 11 = 233 and HOCT 131 + 157 + 32 − 86 = 234. Single-child continuations make no net cell contribution. Predicted divisions include false calls; terminal ends include both confirmed apoptosis and mask/identity errors and are not a death count. Relative to 235 expected viable cells, signed differences are −0.85% and −0.43%, respectively. Matching the expected final cell count does not by itself show that the lineages are correct, because a missed division and a false division cancel in the count.

#### Amended review, follow-up tests and daughter-link verification

The reviewed parent-136 event is assigned to T211, giving a T210 to T212 matching window at the retained mother location and 8-µm tolerance. Unmatched binary predictions must be covered by reviewed negative windows; the analysis fails if coverage is incomplete. All 107 BFS2 and 157 HOCT calls are covered by the unchanged 106-positive/89-negative reference.

Panel B’s 17 follow-up tests use frozen query timepoints and positions with a 4-µm nearest-observation rule to test same-ID continuity or division presence. Tests are replayed on the biologically filtered outputs, yielding 17/17 BFS2 and 6/17 HOCT. The historical HOCT 7/17 result included continuity of a track subsequently annotated and excluded as noncell. These follow-up checks are distinct from the 106-event division recall.

In the BFS2 output, the reviewed T210 daughter retains all 132,552 voxels as track 336, linked with sister 337 to parent 321. The separate neighbor remains track 338. At T211 the two nuclei are segmented as one object, and the tracker does not split it into separate masks or trajectories. All 200 tracked-mask label sets agree with the corresponding tracking JSON records. Original predictions, frozen annotations, namespace-specific corrections and excluded observations remain archived.

### Figure 6 organoid evaluation

Data and segmentation. Each arm starts from the raw OME-Zarr and uses one parameter CSV (crop z 24–92, y 0–448, x 32–480; T1–T600). Preprocessing is a fixed black-reference offset and the crop; the denoised arm adds Cellpose3 denoise_cyto3 with constant normalization (C0 raw maximum 3200, C1 raw maximum 16000). Both arms are segmented by Cellpose-SAM fine-tuned with bfs train on 18 hand-corrected whole frames (576 nuclei, 67 dividing; T100 held out as the test volume; epoch-70 checkpoint), 3-D flows and a TensorRT FP16 engine converted from the PyTorch model. BFS2’s mitotic mask correction (seg_mitotic_correction) then repairs nuclei fragmented by approximately 8:1 axial-to-lateral z sampling, leaking into neighbors or fused across z, using the run’s own C1 membrane image.

Tracking settings. BFS2 tracks with track_profile=mouse_organoid_mitotic, track_merge_split_backward and track_reclaim_lag_frames=1. Tracking presets are optimized for the dataset type; this one is set for mouse organoid nuclei at this time interval and voxel sampling. HOCT tracks the same images and masks with its default model and SCIP, the open-source optimization solver it uses when no Gurobi license is available.

Run provenance. The three stages ran as separate `bfs batch` invocations with that CSV. Preprocessing ran at BFS2 commit e0babdffa plus the membrane-folder change later committed in 172e3ef74 (BFS2 PR #848), so the preprocessing code that ran is identical to 172e3ef74. Segmentation of the preprocessed images ran at BFS2 df2b8ce56, whose TensorRT engines follow PyTorch (PR #864), and tracking of those masks at f75a19f2c (PR #903).

Training-overlap exclusion. The fine-tuning frames include T316, T323 and T350, so divisions born within two frames of them are left out of the held-out score. This prevents events adjacent to a training frame from being counted as held out.

### References

Figure 6C to E use human annotation; orphan starts, short tracks and resource measurements in F and G use no reference. Gold masks cover T12–T262. Starting from denoised fine-tuned masks, the annotator repainted defects caused by closely stacked nuclei and coarse axial z sampling. Unedited boundaries retain the denoised arm’s contours, so the figure reports centroid detection; mask-coverage CTC matching can retain this reference dependence. The 52 divisions in T13–T400 were individually annotated as a mother and two daughters. Frame-to-frame gold-mask links use one-to-one Hungarian IoU matching, then centroids within 4 µm, then the annotator’s label within 6 µm. Annotated divisions supply the only mother-daughter links, producing 56 tracks and all 26 divisions in T12–T262; starts and ends occur at divisions or interval boundaries. The four T12 nuclei are matched to T7 founders by centroid. At T300, the reviewer resolved 14 founder disagreements in the denoised BFS2 tracking using the images and gold masks.

### Scoring

Detection matches centroids one to one (Hungarian) within 4 µm, excluding objects below 100 µm^3^, on the masks each tracker wrote; interval precision, recall and F1 are calculated from summed TP, FP and FN, and the plotted curves are trailing means of ten per-frame F1 values. CTC metrics compare each arm, restricted to T12–T262, with the gold lineage: DET, TRA and LNK from traccuracy 0.4.3 on observation graphs matched where a predicted mask covers more than half of a gold mask, and CT, TF, BC(2) and CCA from the pinned CTC routines. DET is detection accuracy, TRA tracking accuracy and LNK linking accuracy; CT is complete tracks, TF track fraction, BC(2) branching correctness (the division F1 with a two-frame timing tolerance) and CCA cell-cycle accuracy. A predicted division matches a gold division when both predicted daughters lie within 6 µm of the gold daughters, its birth is within 3 frames, and the predicted mother is the object nearest the gold mother; assignment is one-to-one, and false calls are unmatched predicted divisions born in the interval. The per-window TP, FP and FN counts split one assignment per interval, so they sum to the interval’s counts, from which its F1 is calculated. A sensitivity analysis uses the first detection within the next ten frames for a daughter absent at the annotated frame. Founder accuracy is the fraction of reference nuclei whose matched predicted nucleus descends through the arm’s own parent links from the same matched T7 founder, against the gold lineage at T100, T200 and T262 and the reviewed founders at T300; unmatched nuclei count as failures. The voxel dimensions are (2,0.26,0.26) µm in Z/Y/X. T1–T6 is a separate 30 min-interval acquisition block documenting the single-cell origin of the four founders; imaging after T6 uses 5 min intervals.

### Figure 6 display

The lineage trees keep one founder-family order and band size across arms; after T7 each arm’s tree follows its own parent links, with predicted divisions marked as matching a gold division or false. After T262 the gold tree continues, shaded, with the BFS2 denoised tracking of the gold nuclei it matches at T262, a visual reference that is neither hand-corrected nor scored. Orphan starts and tracks lasting at most ten frames are descriptive and not automatically errors; short tracks are binned by the 100-frame window in which each starts, leaving out tracks that start after T590. Tracking time, peak RAM and GPU memory above idle (the peak device memory during tracking minus the memory in use just before it started) were recorded by the same resource monitor for every arm, each in a rerun of the scored tracking step that started on an idle GPU. All reported counts are read from the scored files; reproduction from the raw data is described in the BFS2 repository (reproducibility/fig6_liberali).

### Figure 7 mitotic-phase classification

Data and preprocessing. Plate 3500008816 was acquired on 24 June 2026 on the Nikon system with one ND2 file per scene (C0 CAAX at 488 nm, C1 H2B at 640 nm; 0.5 µm axial and 0.1619 µm lateral sampling). Of its 379 scenes, the 263 that were segmented are analyzed. Each stack was cropped to its detected bounding box, the black-reference image (`br_20260622.nd2`, also used for Figure S1) was subtracted per pixel, depth attenuation was corrected, and the result was denoised with Cellpose3 `denoise_cyto3`. This gives four cumulative stages of the same crop: raw, + black reference, + attenuation correction and + denoising. Nuclear and cell masks were segmented with BFS2 (`3d_flows`) from the denoised stage of an earlier project on the same raw files and are shared by all four stages.

### Features

Every stage was measured with BFS2 v2.39.0 (commit `978553873`), whose 3D solidity uses the exact convex hull. The intensity-and-texture set keeps 20 intensity and 338 texture features of the nucleus per stage. It removes features of mask size, shape and position, and intensity measured at the mask edge, because the shared masks would carry denoised shape information into every earlier ablation stage, and these are the highest-ranked features for mitotic classification.

### Annotations

Objects were labeled interphase, prophase, prometaphase, metaphase, anaphase, telophase or apoptotic in the napari annotation interface. Objects flagged as bad masks in either review (39) and 16 apoptotic cells containing no nucleus object were excluded first, leaving 1,890 nuclei in 199 scenes, 502 of them mitotic (prophase to telophase). Of these, 1,335 were labeled by hand and 504 were proposed by an intermediate-round denoised-stage mitotic classifier and kept after a contact-sheet review that relabeled 39. A second review of the 259 objects on which any classifier disagreed relabeled 20. The remaining 51 are unannotated sisters of annotated anaphase and telophase nuclei, taken as the mutual nearest nucleus within three equivalent diameters with a volume ratio of at least 0.5 and a mean H2B ratio of at least 0.6, and labeled by human annotation after review of each mitotic pair.

### Classifiers and scoring

One scikit-learn random forest per stage (`min_samples_leaf=3`, fixed seeds) was scored by scene-grouped fivefold cross-validation repeated five times, on out-of-fold probabilities.^28^ Mitotic AUROC has 95% intervals from 1,000 bootstrap resamples over objects, the same resamples for every stage. For miss rates, each stage is cut at its own threshold giving a 2% false-positive rate over non-mitotic objects, so that a stage cannot miss fewer mitoses by calling more objects mitotic; apoptotic objects are excluded from this comparison, because near the surface they set the threshold through a separate error. Miss rates have Wilson score intervals, a standard confidence interval for a proportion that stays accurate for small counts and for proportions near 0 or 1. In Figure 7E, stages are compared with the denoised stage on the same objects by exact McNemar tests, Holm-adjusted over the three comparisons in each stratum; these object-level tests treat nuclei as independent, and the scene-level bootstrap described below gives the more conservative intervals quoted in Results. The standardized partial AUROC (McClish) covers false-positive rates up to 2% within each 10 µm depth bin. Importance by feature family is summed over the features of each family, with intervals from 30 bootstrap refits. For per-phase recall, prometaphase with metaphase and anaphase with telophase are scored as one group each, because they are difficult to separate in a single timepoint; raw and denoised recall are compared by object-level exact McNemar tests, Holm-adjusted over the six group-by-depth comparisons. Because nuclei cluster within scenes, a scene-level bootstrap (2,000 resamples of the 199 scenes with replacement, seed 0) recomputes each stage’s 2% false-positive threshold in every resample and gives 95% percentile intervals for AUROC, miss rates and their differences from the denoised stage (`scripts/scene_bootstrap_mitotic.py`, written to `scene_bootstrap.csv`). The learning curves train on 25, 50, 75 and 100% of each training fold (scene-grouped fivefold cross-validation, three repeats), for the default forest and for `min_samples_leaf=3`, with a shuffled-label control.

### Data versions

The figure repository keeps each earlier annotation set beside the headline (`leaf3_sisters_reviewed`): hand annotations only (`leaf3_gold`), before the second review (`leaf3_reviewed`), without the sisters (`leaf3_features_rerun`), and with the earlier feature tables (`leaf3_second_pass`). In all 18 retained versions, the denoised stage has the lowest pooled miss rate at 2% false positives. On hand annotations alone, scored on the earlier feature tables, the raw stage misses 47.6% and the denoised stage 7.0%.

### Additional details for the main figures

These details supplement the main figure legends and Results.

Figure 1. Photobleaching compensation is not demonstrated in panel B, which shows a single timepoint, and its channel- and stage-specific display windows preclude quantitative brightness comparisons. In panel C, fluorescence uses scene S0 at z = 50 µm and classification uses scene S8 at z = 38 µm, selected to display prophase, metaphase and telophase predictions; all saved labels are retained, and class colors are predictions, not curated truth. Panel D was measured on one NVIDIA RTX PRO 5000 Blackwell GPU on 22 October 2026 at BFS2 commit `2f8bea617`: with ROI cropping and 2× downsampling fixed, TensorRT inference took 54.301 s against 172.478 s for PyTorch and total wall time 78.15 s against 192.30 s (means of two runs per backend, engine construction excluded), with mean matched IoU of 0.9995 for nuclei and 0.9992 for cells. The chained comparison used two runs at full resolution, with both settings and with TensorRT, and one run each for the single settings. ROI cropping and downsampling reduce the voxels processed, and the saved object counts go from 193 to 181 nuclei and from 238 to 198 cells. Matching is agreement between predictions, not independent segmentation accuracy. The analyses in this study used Nikon spinning-disk, Zeiss lattice light-sheet and Viventis light-sheet acquisitions.

Figures 2 and 3. Specimens differ between irradiances, and 23 of the 25 high-irradiance volumes supplied fine-tuning slices; the low-irradiance acquisitions supplied none. Whole-cell checkpoints were fine-tuned on restored inputs from the same 23 scenes, and the 25 stacks per irradiance contain 7,151 and 12,029 retained reference cells. Recall and best-overlap IoU are per-reference metrics that differ from the one-to-one matching of AP; mean overlap includes misses and zero overlaps, and recall values in Results are means of per-scene values. Local CNR is measured on the common raw image for both conditions, which compares predictions at the same initial image quality. Raw and restored views share native XY, XZ and YZ coordinates and colony crops, which do not affect scores; cyan marks locate orthogonal details; contours are single-plane sections, not slab projections; and separate raw and restored contrast windows aid boundary inspection, not intensity quantification. Companion figures separate four depth bands. The gray dotted line is the published two-dimensional inter-annotator AP@0.5 and is not a matched three-dimensional human bound. The human membrane-edge analysis measures in-plane distance to visible membranes in sampled examples; one human-flagged fragmented cell was excluded from it and retained in the full-data tables.

Figure 4. H2B irradiances were 1,820 and 224 mW/cm^2^ at 640 nm and CAAX irradiances 1,120 and 140 mW/cm^2^ at 488 nm; the low-irradiance H2B and CAAX cohorts are different acquisitions. AP uses one-to-one instance matching, and restored cpdino is predominantly a self-comparison. Missed references contribute to panel E and are excluded from panel F, where values above 100% do not mean recovery of more than all reference voxels. All stages in panels G and H share native section coordinates, with stage-specific contrast windows.

Figure 5. The colony is AICS-0061, tracked over T100 to T299, configured at 5-min intervals with a measured mean of 309.5 s. Trajectory IDs represent segments, not necessarily distinct cells, so extra IDs can reflect broken histories. The reviewed-event budgets are 131 + 2 × 106 = 343 IDs and 131 + 106 = 237 cells before the two confirmed apoptotic deaths; apoptosis does not subtract previously created IDs. Follow-up checks are replayed after noncell exclusions. The reviewed windows cover all binary predictions, and terminal ends include apoptosis and tracking or segmentation errors. The same apoptosis and bead-exclusion rules were applied to both trackers.

Figure 6. Display contrast is set separately for raw and denoised images, outline colors only tell masks apart, XZ reslices show the 2 μm planes as acquired, and all views share the scale bar. The detection axis in panel C starts at 90%, and darker heatmap cells are higher scores. Division windows in panel D are T13–T100, T101–T200, T201–T272 and T273–T400, plotted at their midpoints. Trees in panel E share a time axis and founder-family bands and are scored over T13–T400; T1 to T7 is shared display context. Short tracks in panel F are binned by the 100-frame window in which they start.

Figure 7. The nuclei come from 199 scenes of plate 3500008816, and cross-validation was fivefold, repeated five times. Bins with fewer than five mitoses are omitted in panel B; panels C and D carry 95% bootstrap intervals, over objects and over 30 refits, respectively. The constrained forest uses `min_samples_leaf=3`, and the shading in panels F and G is an approximate 95% interval; shuffled training labels gave AUROC of 0.47–0.50. Apoptotic objects are excluded from panels B, C and E. Of the labels, 504 were proposed by an intermediate-round classifier and accepted after contact-sheet review. An end-to-end raw analysis would also lose objects (Figure 4E), so the fixed-mask comparison is not an estimate of end-to-end accuracy.

### Scaling

The workstation had 256 GB of host memory; the in-memory baseline ran at twofold downsampling and failed at the 90% GPU allocation cap (11.0 Gvox) and the 150 GiB host-memory cap (22.1 Gvox). The teravoxel input was assembled from 1,536 tiled copies. On tiled silver-truth detections from Fluo-N3DH-CE, BFS2 tracked 1,731,888 nucleus observations over 40 frames, up to 52,128 per frame, and 1,438,400 over 10 frames, up to 144,800 per frame. The synthetic ladder runs from 53,656 to 1,064,500 nuclei per frame at the largest frame of each series. The one-teravoxel out-of-core tracking test used 43.4 GiB of host and 1.9 GiB of device memory, and on 113.6-Gvox tiled real-mask frames out-of-core tracking matched the in-memory path byte for byte.

### Segmentation and tracking scaling protocols

Segmentation series tile a real restored H2B lattice timepoint in XY, with separate nuclear 2×-downsampled/full-resolution and two-compartment series. Input voxels are counted before cropping and downsampling; processed Cellpose voxels are separate. A 2× reduction in all axes processes one eighth of the input voxels. Workstation tests use an RTX PRO 5000 Blackwell (48 GB), TensorRT FP16 and 256 GB host RAM, with separate WSL and Windows engines. The protocol caps GPU allocation at 90% and private/anonymous host memory at 150 GiB. Competing-activity and superseded-code runs remain archived but are excluded from fits. Input volumes use decimal Gvox (10^9^ voxels); memory and scratch use GiB (2^30^ bytes). Per-point receipts identify code, parameters and engines. The 1,060.567-Gvox H200 run uses an anchored tile grid and ROI detection off. Its 18.97 GiB anonymous host peak is distinct from 248.70 GiB process-tree RSS, which includes mapped scratch pages. Hardware, tile layout and normalization differ from the workstation series, so the H200 capacity point is excluded from those fits.

The test workstation had dual 48 GB RTX PRO 5000 Blackwell GPUs and 256 GB of host memory. All timing and scaling runs except the teravoxel point used one of these GPUs; the 353.522-Gvox run peaked at 8.87 GiB of whole-device GPU memory at its configured batch, and its full-resolution, losslessly compressed uint32 mask measures 702 × 15,520 × 32,448 voxels. Across the four native-Windows points from 5.5 to 353.5 Gvox, wall time scaled with exponent 1.03 (95% CI 0.97 to 1.09) in input voxels; private host memory grew with exponent 0.11 (CI −0.02 to 0.23) and GPU memory with exponent 0.05 (CI −0.13 to 0.24). Nuclei per tiled copy stayed between 200.8 and 201.3 from 8 to 512 copies, and were 195.9 in the 1,536-copy run with ROI detection off. In 149 tested comparisons covering 46 distinct mask files, optimized and out-of-core masks were byte-identical to the matched in-memory baseline, with zero changed voxels; these comparisons ran on WSL. Separately, the 5.5-Gvox native-Windows out-of-core mask was byte-identical to its in-memory control. Across these measured points, wall time and scratch grew approximately linearly while resident memory grew more slowly; the measured exponents quantify those trends. Before z-slab restoration, restoration alone held about 36 bytes per voxel per GPU slot, which limited the restoration stage to roughly 3.5 to 6 Gvox.

The baseline retains whole-volume flow and intermediate arrays. Host optimizations remove unused flow visualization, stream exact normalization statistics and avoid unnecessary full-resolution copies. Block-wise flow following uses halos and re-bins points that leave them. Band-streamed YX, ZY and ZX network passes write flow accumulations to mapped scratch SSD storage; normalized input planes, separable smoothing and mask assembly are likewise streamed from SSD. Slab-wise upsampling and lossless BigTIFF output avoid a whole-output GPU allocation; labels switch to uint32 when the number of object IDs exceeds the uint16 limit of 65,535. Windows uses its recorded tiled unbuffered scratch implementation. Persistent storage remains proportional to processed/output voxels; bounded working tiles, host memory, scratch and I/O costs are reported separately. The measured out-of-core runtime is approximately linear in input voxel count.

Mask exactness is tested against matched in-memory controls on the reported accuracy stacks and completed overlapping scaling points. No full-volume in-memory baseline fits on the tested hardware at the largest tiled input, so exactness is assessed at matched feasible sizes. Runtime, process-tree RSS or Windows working set, private/anonymous memory, allocated/reserved GPU memory, whole-device memory and scratch bytes retain their original definitions. Completed points within each matched series enter descriptive power-law fits with uncertainty; the H200 capacity point remains outside the workstation fits, because its Hopper-generation GPU is an earlier hardware generation than the Blackwell workstation GPUs.

Tracking scaling uses matched BFS2/HOCT input detections and volume ladders for the CTC datasets Fluo-N3DH-CE (CE; 10 or 40 frames) and Fluo-N3DL-TRIF (TRIF; 20 frames). HOCT uses the recorded SCIP fallback without a Gurobi license. Per-frame volume, objects per frame and whole-movie totals remain separate. Tiling correspondence checks test numerical preservation under volume replication, because no datasets of this size were available. GPU tracking ladders used commit 11d392c0e. CE points with label IDs above 65,535 were rerun with 91bb54089, which adds an orphan-adoption fix and uint32 labels; the earlier label-wrapped runs are shown but not fitted. The CTC comparison reports local common-input training-sequence metrics separately from published hidden-test means; missing metrics and different dataset coverage are not silently pooled. A synthetic object ladder of ten-frame series with 50,000, 100,000, 250,000, 500,000 and 1,000,000 nuclei per frame (radius 3.5 µm at 1.0 × 0.41 × 0.41 µm voxels, 25% packing, with generated ground-truth lineages) was tracked on GPU 0 of the same workstation at commit 2f8bea617 under a 90% allocator cap, with a control of 125,000 nuclei of radius 7 µm in the 1,000,000-object volume. HOCT was attempted at 50,000 objects per frame under the cap and, as validation, without it; it raised a CUDA out-of-memory error both times, so its 100,000 point was not attempted. Scores are py-ctcmetrics on exact generator counts, and power-law exponents are least-squares fits over the five completed BFS2 points with 95% confidence intervals (Table S4).

Out-of-core tracking (`track_ooc`) scans each frame on the CPU once in z-slabs together with the preceding frame, producing per-object tables (voxel count, coordinate sums, extent, first voxel, border flags, intensity sum and sum of squares, and image histograms on and off the foreground) and a per-pair overlap table; linking then runs on these tables. Integer quantities are exact. Floating-point sums of integers are exact in any order while partial sums remain below 2^53^; a frame that could exceed this, or an image that is not integer-valued, is rescanned voxel by voxel in the in-memory order. Images that are not 8- or 16-bit and axes of 2^24^ voxels or more are refused rather than processed approximately. Corrective second passes operate on lazily read label files through lookup tables and box patches. The masks-only CPU tests used a synthetic tile of 300 nuclei repeated in XY, with every voxel repeated *k*^3^ times to raise volume at a fixed 2,400 to 2,464 objects per frame over five frames and a slab budget of `track_ooc_ram_gb=2`. The three-frame capacity run at 155.3 Gvox per frame (153,600 to 155,648 objects per frame) tiled the same synthetic tile 512 times and ran on 4 CPU threads with a budget of 4; the run averaged 308 tracks and 8 parent links per tile (157,696 tracks in all), the same as the single tile tracked alone. A one-teravoxel run tiled the same tile, zoomed threefold, 33 × 10 × 10 times (6,336 × 12,570 × 12,570 voxels, 990,000 to 1,003,200 objects per frame, three frames) and tracked it with GPU linking and a 16 GiB slab budget at commit `dff9f7f9d`; the single zoomed tile tracked with the same settings gave the same 308 tracks and 8 parent links. On real Fluo-N3DL-TRIF masks tiled 2 × 4 × 4 (56.8 Gvox, ten frames) and 4 × 4 × 4 (113.6 Gvox, six frames), tracking with track_ooc off and on produced byte-identical outputs (22 of 22 and 14 of 14 files) and the per-tile tracks of the untiled frame; the in-memory path took 3,203 and 3,938 s against 5,383 and 6,713 s out of core. At commit 2f8bea617, ten further in-memory versus out-of-core sets, including the 200-frame lattice movie with corrective passes, three leave-one-dataset-out CTC sequences and a 50,000-object synthetic series, were identical voxel for voxel and byte for byte, and the zoom-4 ladder point was repeated (580.7 s and 47.85 GiB in memory against 99.3 s and 5.76 GiB out of core, identical outputs; Table S4). On Fluo-N3DH-CE tiled nine times over 40 frames and three leave-one-dataset-out CTC sequences, outputs with track_ooc on and off were byte-identical (4,606 of 4,606 files). CTC export is timed separately from tracking.

### Cell Tracking Challenge comparison (Figure S7)

Both trackers received identical detections for the 38 public CTC training sequences: the silver-truth segmentation, or the ground-truth markers where no silver truth exists. HOCT 0.2.0 used the general_v1 model with default options and the SCIP solver; its archived scores were retained and not rerun. BFS2 main at commit 1f79d49aa (version 2.41.0) ran on the CPU through the application’s tracking entry point, using the default parameter file a new project receives at that commit, each dataset’s voxel scale, the sequence images for the appearance term and a learned division veto. The veto is a gradient-boosted classifier (scikit-learn HistGradientBoostingClassifier, random state 0) that scores each division candidate admitted by the tracking gates from geometric, volume-conservation, intensity, appearance, motion, border, density and assignment-cost features of the mother and daughters, with no dataset or modality information.^28^ Candidates harvested with the veto off were labeled against the ground-truth markers, giving 2,570 candidates from the 10 datasets that contributed divisions. Each of those datasets was scored with a model trained on the other datasets; the nine datasets that contributed no candidates used the shipped model, which was trained without them. BFS2 main had two added tracking settings that enable new steps, which drop a division whose daughter re-fuses into its sister and restore the identity of a nucleus hidden inside a neighbor for up to two frames. Exported masks and lineage files for 34 sequences were byte-identical to the 22 October run, so their scores were carried over; Fluo-N2DL-HeLa 02, Fluo-N3DH-CE 01 and PhC-C2DL-PSC 01 and 02 changed and were scored with py-ctcmetrics 1.3.3. CLB averages LNK and the biological score BIO(0), which combines CT, TF, BC(0) and CCA. Mean CLB was 0.9357 for BFS2 and 0.9320 for HOCT. At four decimals, BFS2 scored higher on 19 sequences, tied on 13 and scored lower on 6.

### Quantification and statistical analysis

#### Segmentation metrics and reference labels

For predicted object *p* and reference object *g*, matching uses

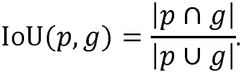

AP follows the Cellpose single-threshold convention.^12^

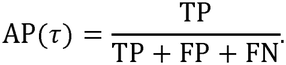

Predicted and reference instances are matched using three-dimensional intersection-over-union at threshold τ. AP@0.5 uses τ=0.5; it is not COCO average precision integrated over a precision-recall curve or averaged over thresholds. Detection fractions use each reference object’s best overlap. Mean best-overlap IoU includes all references retained by the stated filters, including objects below the detection threshold; it is not conditional on detection. The retained per-object tables reproduce these means.

The detection fraction (recall) is

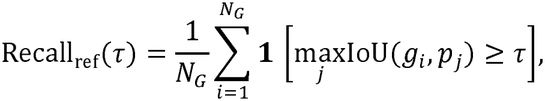

and the plotted mean best-overlap IoU is

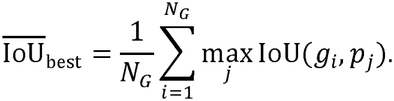

For every retained reference object, the prediction with the largest overlap supplies its score; no overlap gives zero. The mean includes missed objects and is not restricted to successful matches. Unlike AP, it does not directly penalize extra predictions and does not require the best predictions to form a one-to-one assignment. For example, best overlaps of 0.8, 0.6 and 0 yield a mean of 0.467, rather than the detected-only mean of 0.7. Current Figures 2 and 3 include restored cpdino as an explicitly labeled self-comparison against its own fixed masks. Other models quantify agreement with that reference.

#### Contrast-to-noise ratio

Local intrinsic CNR in Figures 2D and 3D is measured on raw input, so the same reference object retains its contrast coordinate when raw and restored predictions are compared. Local identifies the background sampling region; intrinsic identifies the shared raw image. With object mask *S* _*i*_, reference label field *L* and object axial extent 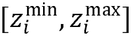,

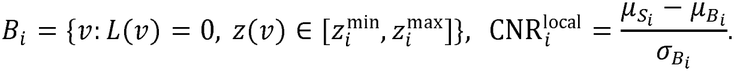

The z-window expands symmetrically until it contains at least 20,000 unlabeled voxels, or reaches both volume boundaries. The numerator uses the object mean and background mean, and the denominator is the population background standard deviation. The value is signed. These calculations use the saved object masks, including whole-cell masks in the membrane analysis; they are not a membrane-edge-restricted intensity measure. Current Figures 2D and 3D use 1-unit CNR bins requiring at least 30 retained references; undefined CNR is omitted. Nuclear axes span 0 to 13 at high irradiance and 0 to 6 at low irradiance; both cell axes span 0 to 8. Four-depth-band companions use 0.5-unit bins in [0,30), [30,60), [60,90) and [90,130) µm centroid bands, retaining the same 30-reference minimum. Integer tick spacing is independent of bin width. Historical CNR and phenotype datasets remain separately identified in the figure repository audit.

The historical global calculation, retained in the figure repository audit, instead uses all unlabeled voxels throughout the raw volume and their median:

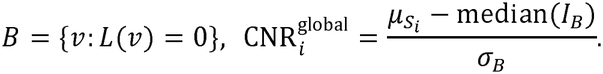

Global and local CNR differ in both region and center statistic; their numerical scales are not interchangeable. Single-plane and orthogonal display procedures are described under Figure 2 and 3 image selection and display.

A separate attenuation-QC diagnostic estimates a robust scale from the 16th and 84th percentiles:

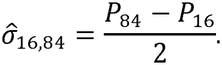

For an approximately Gaussian distribution these percentiles lie close to one standard deviation below and above the mean. This is not the conventional interquartile range, which uses the 25th and 75th percentiles. It is also distinct from the sampled-background standard deviation used in the segmentation CNR above; the two estimators should not be substituted without identifying the change.

For a uniform positive affine transformation *I*^*′*^ =*aI+b*, with *a*>0, fixed object and background samples obey

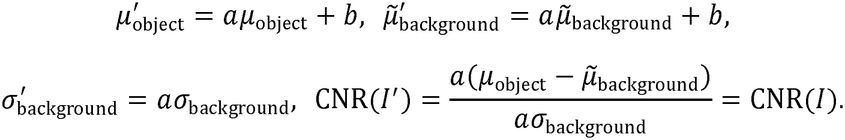

The same affine identity holds when the background center is the local mean. This derivation applies before clipping and quantization. It separates representation changes from a reduction in noise: uniform stretching can change the input presented to a nonlinear denoiser even though it leaves the input CNR unchanged. In general,

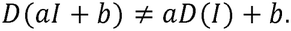

Consequently, the position of intensity conditioning relative to restoration matters. If restoration preserves the object-background difference and reduces the background standard deviation by a factor 0< *r*<1, then

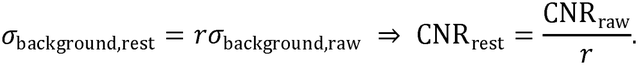

This conditional relation explains why reducing the noise floor can improve detectability. A real denoiser can also alter the signal difference, so both numerator and denominator must be measured. Neither this identity nor the checkpoint comparison establishes a universal architecture-independent performance ceiling.

Spatially varying corrections, changes in the sampling region and nonlinear restoration do not generally satisfy those conditions. In particular, a denoiser can change both the numerator and denominator; a smaller estimated background variance alone does not establish faithful recovery of cellular structure. Comparisons across illumination conditions are stratified by depth where provided because depth and contrast distributions can differ between acquisitions.

#### Intensity and downstream-effect bookkeeping

Historical detector-count summaries, not reported in the main text, come from `data/caax/intensity_histograms.csv:` the statistic is each object’s 99th-percentile in-mask intensity, summarized by its median within a depth slab after black-reference subtraction. It is not the mean intensity of a single nucleus. The source tables distinguish intensity restoration from distribution width and radial position. A measured black reference is preferable to an assumed camera pedestal, particularly when the specimen signal is comparable to a few offset counts. A historical H2B intensity summary comes independently from the C1, Black Ref, 25.2%-labeled arm of `cnr_master.csv:` 8,045 per-nucleus mean-intensity records from the higher-power project. The three slabs contain 3,629, 3,247 and 1,169 records. This intensity-export population is distinct from the segmentation-reference census.

Current Figure 4 uses the matched stage-specific reference-object scores and 10 µm depth bins described in its evaluation methods. The earlier `object_loss_vs_zcentroid.csv`, `rel_volume_vs_zcentroid.csv` and classifier `ablation_summary.csv` analyses remain historical companions. Classifier calls use the restored condition as comparator rather than independent annotations; they have not been regenerated on the new segmentation masks. Current Figure 5 uses frozen human reviews, the corrected BFS2 run and the unchanged HOCT output. Detection, trajectory, phenotype and division counts remain distinct.

#### Boundary alignment and morphology-based QC

Saved Figure 2 and Figure 3 masks are evaluated in four stacks per irradiance without rerunning inference. H2B uses a physical-spacing-scaled 3D Sobel magnitude; CAAX uses bright-ridge Meijering responses at scales 1, 2 and 3 voxels, each normalized by its volume maximum and combined voxelwise by maximum. Spacing is (0.5,0.1625,0.1625)µm in Z/Y/X. Both input conditions are scored on the same restored image. Human-confirmed debris or fragments are excluded only through the released review ledger; unreviewed or uncertain objects remain.

Up to 2,000 boundary voxels per object are sampled with a fixed seed. The outward normal is the negative physical gradient of a mask indicator smoothed with a one-voxel Gaussian. Trilinear profiles sample offsets from −1.5 to +1.5 µm at 0.05-µm intervals. The surface is the nearest 0.5 crossing of the interpolated indicator. The selected edge is the nearest significant local maximum, not the strongest neighboring peak. Significance requires a height of at least 3*σ*_*g*_ above the minimum of the whole profile (not local peak prominence), with

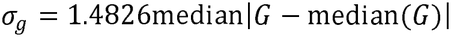

estimated per plane from background more than 2 µm from every reference object. End-window maxima and profiles without a significant maximum are unresolvable. Their frequency is retained; they are not assigned a favorable score. Signed offset is *t*_edge_ − *t*_surface_, positive for an edge outside the mask. Absolute offsets are summarized per object, including lateral samples with | *n*_*z*_ |<0.5 and axial samples with | *n*_*z*_ |>0.866. For CAAX, a point 0.4 µm outward in another cell identifies a shared wall; background identifies an exterior face. For CAAX this selector can choose a minor ridge beside the dominant membrane signal, and a prior audit of the original masks found that all 32 restored stack and model depth correlations reversed direction under a strongest-peak rule; Figure S5A to E therefore describes placement relative to this automated ridge estimate and is not interpreted as boundary accuracy. Figure S5F and G compare the regenerated masks directly with 1,214 human-marked membrane edges in 51 cell planes from eight stacks, as paired raw and restored mask-to-human radial errors for fine-tuned CPSAM and cpdino.

For the human membrane comparison, the retained markings were rescored against the regenerated masks on the same native XY planes. Each eligible radial guide required its origin to lie inside the selected label and exactly one mask exit; absent or multiple exits were retained as coverage failures rather than assigned zero error. Raw and restored distances were paired on the same human-marked edge within each model, then averaged within a cell plane. The complete review contained 1,214 located edges from 51 cell planes in eight previously inspected stacks. The conditional boundary-placement plots excluded one human-flagged fragmented cell from both models and inputs, leaving 50 planes; full-data tables retain that cell. Per-edge membrane CNR was measured on the common raw image using normals from adjacent human perimeter points, a signal band extending ±0.20 µm normally and ±0.65 µm tangentially, and flanks 0.65–1.30 µm from the boundary with flank-centered MAD noise. This differs from the whole-cell CNR in Figure 3 and the membrane-shell CNR in the automatic boundary plots. CNR bins were bounded by 0, 0.5, 1, 2, 4 and 8, with a final bin above 8; aggregation averaged paired edges within each cell and bin, then cells within each stack and bin, then stacks equally. Invalid CNR bands remained eligible for the depth summaries. The measurement is radial native-XY disagreement, not shortest three-dimensional surface distance or optical resolution.

At each resolvable sample the boundary alignment ratio is

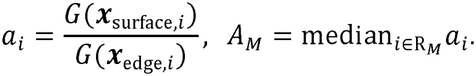

Local normalization reduces brightness dependence but does not eliminate effects of noise, texture, peak selection or restoration. Every saved mask is expanded or eroded in XY by one and two pixels without growing into another label. The empirical best-placement score for object *j* is the maximum over eight model/input masks and their five placements:

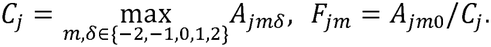

This restricted, selected maximum is not a theoretical ceiling or an unbiased independent estimate. It tests uniform lateral shifts. A theoretical-PSF spherical simulation and measured raw-noise characterization are diagnostics only, not biological ground truth. Raw-image noise can obscure displaced edges; scoring on the restored image retains possible denoiser bias.

Reference objects are paired with their best-overlapping prediction in each input, requiring positive overlap in both conditions for a model. Objects with undefined edge metrics remain in eligibility/resolvability accounting; metric summaries use defined values. Curves report medians in 10-µm depth bins or unit-CNR bins, with interquartile intervals and at least 30 objects. Panel C of Figures S3 and S5 plots signed-offset bin medians against CNR; Figure S5 reports these offsets in nanometers. H2B CNR follows Figure 2. CAAX CNR uses mean raw intensity on the six-neighbor cell boundary shell, with the same expanded local-background window and SD; whole-cell CNR remains separately available. Shape measurements include nuclear surface-area/volume relative to its ellipsoid and cell area relative to its 0.4-µm-smoothed surface. The retained boundary subset contains 1,415/642 high/low nuclei and 1,734/2,851 cells. The original human-reviewed exclusion set was preserved: all 26 nuclear exclusions retained their identifiers, whereas 15 of 128 cell exclusions required label-ID remapping after regeneration, using mutual best three-dimensional overlap with IoU at least 0.973. No additional labels were excluded on the basis of the new scores.

Conventional convex-hull solidity is *V*/ *V*_hull_ and is distinct from the GPU bounding-box proxy *n*_*i*_/(*L*_*x*_*L*_*y*_*L*_*z*_).^63^

#### Units of analysis and paired restoration statistics

Objects and timepoints nested within an acquisition are not independent biological replicates. Segmentation uses scenes as the sampling unit (25 per irradiance and compartment); these are fields within an acquisition, not 25 biological experiments. Figures 2 and 3 report scene means, and Figure 4 reports scene means with SEM. Depth and CNR curves pool objects in bins of at least 30 references. Figures S3 and S5 report binned medians with interquartile ranges. Intervals and tests assume independent or exchangeable scene errors within each acquisition.

We paired AP@0.5 by scene, model and input using the released Figure 2 and Figure 3 tables. All 25 pairs were present in each stratum; reference-mask hashes agreed across compared inputs and models, and AP was checked against TP, FP and FN counts. The restored-cpdino reference checkpoint was excluded from inferential comparisons. For each of CPSAM, CPSAM v2 and cpdino-ViT-B, the primary estimand was the mean scene-wise AP difference between restored and raw inputs. Two-sided paired t-tests used 24 degrees of freedom, with Holm correction across all 12 comparisons (three checkpoints, two irradiances and two compartments). Pointwise 95% t-confidence intervals describe mean differences and are not multiplicity-adjusted. Exact two-sided sign tests, corrected as a separate family of 12, provide a distributional sensitivity analysis; all retained positive restoration evidence (largest adjusted *P*=3.10×10^−6^). Fold changes are ratios of cohort mean AP, not averages of individual scene ratios.

Paired AP effects against the fixed restored-cpdino reference:

| Compartment | Irradiance | Checkpoint | Mean AP gain (95% CI) | Holm-adjusted P |
|---|---|---|---|---|
| Nuclei | High | CPSAM | 0.301 (0.239–0.363) | 3.80 × 10<sup>−9</sup> |
| Nuclei | High | CPSAM v2 | 0.243 (0.200–0.287) | 2.21 × 10<sup>−10</sup> |
| Nuclei | High | cpdino-ViT-B | 0.132 (0.098–0.166) | 2.12 × 10<sup>−7</sup> |
| Nuclei | Low | CPSAM | 0.940 (0.923–0.958) | 5.98 × 10<sup>−33</sup> |
| Nuclei | Low | CPSAM v2 | 0.869 (0.833–0.905) | 1.06 × 10<sup>−24</sup> |
| Nuclei | Low | cpdino-ViT-B | 0.553 (0.492–0.614) | 8.62 × 10<sup>−15</sup> |
| Cells | High | CPSAM | 0.072 (0.047–0.097) | 5.80 × 10<sup>−6</sup> |
| Cells | High | CPSAM v2 | 0.070 (0.047–0.093) | 5.80 × 10<sup>−6</sup> |
| Cells | High | cpdino-ViT-B | 0.074 (0.050–0.098) | 5.80 × 10<sup>−6</sup> |
| Cells | Low | CPSAM | 0.132 (0.090–0.174) | 4.85 × 10<sup>−6</sup> |
| Cells | Low | CPSAM v2 | 0.126 (0.085–0.167) | 5.80 × 10<sup>−6</sup> |
| Cells | Low | cpdino-ViT-B | 0.131 (0.091–0.171) | 2.87 × 10<sup>−6</sup> |

To compare effect magnitudes directly, an exploratory analysis calculated the mean restoration gain over the three checkpoints in each scene, *g*_*s*_, and subtracted that scene’s checkpoint range, *r*_*s,c*_, separately for raw and restored input *c*:

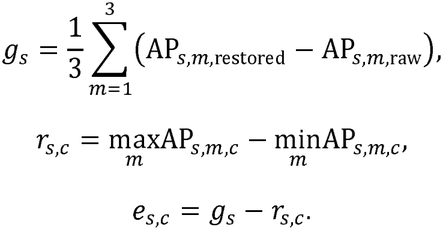

Two-sided one-sample t-tests of mean *e*_*s,c*_ were Holm-corrected across eight exploratory contrasts (two inputs, two irradiances and two compartments). Pointwise percentile 95% confidence intervals resampled 25 whole scene rows 100,000 times within each cohort (NumPy seed 20261029), preserving all input and checkpoint relationships. These per-scene ranges differ from the descriptive range of cohort model means. All eight mean contrasts were positive; the weakest directional result was the high-irradiance nuclear contrast against the raw checkpoint range, positive in 18/25 scenes (separate Holm-adjusted sign-test *P* =0.043). The analysis supports a comparison of average effects among these fixed checkpoints. The complete statistical analysis is in the bfs-paper manuscript repository at `analysis/restoration_statistics_2026-10-30/.` Its `analyze.py` script, pinned dependencies, frozen input tables, checksum validation and numerical outputs reproduce the tests and confidence intervals; the README gives the execution command. The input tables retain their original paths and source commit in the `bfs-paper-figures` repository.

Other endpoints use reviewed events for division scoring, frames for Figure 6 detection, and sequences for Figure S7. Figure 6 segmentation-context intervals are 95% intervals from 1,000 paired frame-bootstrap resamples (seed 20261013) that ignore temporal correlation. Figures S8 and S9 report descriptive power-law exponents from ordinary least squares on log runtime or memory against log volume, with 95% t-intervals, using completed points within matched series only; the separate H200 capacity run is excluded from workstation fits. No confidence intervals or replicate counts are inferred from pooled object counts. The sequential pre-processing ablation is interpreted as an ordered intervention: the final-step share divides the denoising increment by the total raw-to-restored AP gain.

## Supplementary Information

**Figure S1.** Label-free and structure-segmentation workflows, related to Figure 1. Brightfield input, label-free nuclear and cell instances, and TOM20 structure segmentation show the same acquisition and timepoint. The complete saved XY field is shown at z = 13.5 µm (left), with instance masks at 50% opacity over their predicted fluorescence channels. The center shows tilted predicted nuclear (blue) and cell (gold) fluorescence above the nuclear and cell instance volumes. Masks were generated with cpdino at cell probability 0 and nuclei-by-cell harmonization. Cyan boxes locate the shared mitochondrial detail within the larger fields; the right column shows TOM20 overviews and enlarged details. MegaSeg^61^ (see also SubCellSeg^60^) shows semantic mitochondrial masks; Nellie^41^ and label-free instance colors identify labels. Scale bars, 10 µm in overviews and 2 µm in mitochondrial details. These are workflow examples, not a paired accuracy comparison. Model, rendering and source procedures are in STAR Methods.

**Figure S2. Nuclear segmentation montage, related to Figure 2**. High (A; 1,820 mW/cm^2^) and low (B; 224 mW/cm^2^) 640-nm acquisitions are shown at 25 and 85 µm. Four pages show fine-tuned CPSAM, CPSAM v2, cpdino and cpdino-ViT-B on the same fields and native XY/XZ/YZ sections as Figure 2. Each page pairs raw and restored inputs against the fixed restored fine-tuned cpdino reference. Magenta: reference; yellow: the model named on the page, evaluated on the displayed input; white: coincident contours. On the cpdino page, the raw row compares raw-input predictions with restored-input reference masks; only the restored row is an identical-mask self-comparison, not independent accuracy. Reference and predictions share cell probability 0, without cell-guided nuclear harmonization; original mask IDs and the Figure 2 eligibility rules are retained. Cyan marks orthogonal details. Contours are native single-plane sections. Scale bars: XY 20 µm; XZ/YZ 10 µm. Separate raw/restored display windows support boundary inspection, not intensity-gain measurement. Model-derived reference agreement is not independent accuracy.

**Figure S3. Image-edge validation of nuclear boundaries, related to Figure 2**. Four high- and four low-irradiance stacks are evaluated using saved masks from four fine-tuned models. Raw- and restored-input masks are scored against the same restored H2B edge map. (A, B) Per-object alignment and lateral absolute offset versus depth and local raw-image CNR. (C) Signed offset versus CNR; positive values place the image edge outside the mask. (D, second page) Alignment versus surface-area/volume ratio relative to an ellipsoid. (E, second page) Lateral/axial offsets and shape distributions. The dark curve is the empirical best alignment among the eight masks and their ±1/±2-pixel XY perturbations, not a theoretical accuracy bound. Lines are binned medians, with interquartile intervals where shown (at least 30 objects). Gray references mark theoretical PSF widths. Human-confirmed debris is excluded. Reference labels still define pairing and background sampling; the edge score does not establish independent biological correctness. The nearest-peak edge selector used here also sets the CAAX alignment and offsets in Figure S5 (A to C, and the shared-wall offsets in E), which are not interpreted as boundary accuracy; it has not been separately audited against human-marked nuclear edges. See STAR Methods for sampling, resolvability and selection.

**Figure S4. Cell segmentation montage across four depths, related to Figure 3**. High (A; 1,120 mW/cm^2^) and low (B; 140 mW/cm^2^) 488-nm acquisitions are shown at 15, 45, 75 and 95 µm. Four pages show fine-tuned CPSAM, CPSAM v2, cpdino and cpdino-ViT-B on the same fields and native XY/XZ/YZ sections as Figure 3. Each page pairs raw and restored inputs against the fixed restored fine-tuned cpdino reference. Magenta: reference; yellow: the model named on the page, evaluated on the displayed input; white: coincident contours. On the cpdino page, the raw row compares raw-input predictions with restored-input reference masks; only the restored row is an identical-mask self-comparison, not independent accuracy. Reference and predictions share cell probability −6 and cells-by-nuclei harmonization with boundary expansion; original mask IDs and the Figure 3 eligibility rules are retained. Cyan marks shared section guides; outlines are not projected through slabs. Scale bars: XY 40 µm; XZ/YZ 10 µm. Image contrast and coordinates match Figure 3. Model-derived reference agreement is not independent accuracy.

**Figure S5. Cell-boundary and shape analysis, related to Figure 3**. All panels use the Figure 3 masks regenerated at BFS2 `defadd9e6.` Panels A to E are automated measurements of mask placement against a ridge map of the restored CAAX image; panels F and G compare the same masks with human-marked membrane edges.

(A to E) Saved masks from four fine-tuned models, for raw and restored input, in four stacks at each irradiance (1,734 high- and 2,851 low-irradiance reference cells detected in both inputs of at least one model) are scored against the same restored-image CAAX ridge map (Meijering bright-ridge response at scales of 1–3 voxels). At up to 2,000 sampled boundary points per cell, the ridge map is profiled along the surface normal over ±1.5 µm; the automated membrane estimate is the significant ridge maximum nearest the mask surface (at least 3 noise SD above the profile minimum), and points without one are not scored. Alignment is the ridge response at the mask surface divided by the response at that maximum, and offset is the distance between the two; each cell contributes its median over scored points. (A) Per-cell alignment and lateral absolute offset versus cell z-centroid. (B) The same measures versus cell-wide membrane-shell CNR of the raw image, which samples each whole boundary shell and differs from the per-edge membrane CNR in G. (C) Signed normal offset in nanometers versus the same CNR; positive values place the ridge outside the mask (200 nm = 0.2 µm). Lines are medians in 10-µm depth or unit-CNR bins of at least 30 cells, solid for restored and dashed for raw input, with interquartile ranges. In the alignment rows the dark curve is the empirical best placement among each cell’s saved masks and their ±1- and ±2-pixel XY shifts; gray dashed lines mark the theoretical lateral PSF FWHM (0.21 µm). The nearest-maximum rule has not been validated against human-marked membrane edges: it can select a minor ridge beside the dominant membrane signal, and in an audit of the original masks all 32 restored stack-and-model depth correlations reversed direction under a strongest-peak rule. Panels A to C and the shared-wall offsets in E therefore describe placement relative to this automated ridge estimate and are not interpreted as boundary accuracy. (D, second page) Within-object change in surface roughness, restored minus raw; negative values indicate smoother surfaces. Open circles are the four stack medians; diamonds are their median. Roughness is computed from mask geometry alone, independent of any edge selector; every stack and model is smoother after preprocessing, by a median-of-stack −0.0095 to −0.0115 at low irradiance and −0.002 to −0.003 at high. Paired changes in edge alignment and shared-wall offset are released in the tables but not drawn: they depend on the automated ridge estimate, under which the low-irradiance shared-wall improvement is about 20 nm, against 250–280 nm in the human comparison in F. (E) Paired-object distributions of shared-wall absolute offset and roughness; dots and bars mark medians and interquartile ranges. Human-confirmed debris and fragments (128 cells) are excluded. Objects are paired by detection in both inputs. The within-object changes in D need finite values in both, but each distribution in E uses its own input’s finite values, so a pair can enter one violin and not the other. Shape measurements exclude field-edge objects, and missed detections are outside this conditional analysis. Model-derived matching and restored-image scoring limit independence.

(F, third page) Mean absolute radial mask-to-human boundary errors for fine-tuned CPSAM and cpdino, pairing the same human-marked edges in raw and restored inputs within each model. Each line is one cell plane. (G) The same paired errors versus reference cell centroid depth and local raw membrane CNR. Depth points are cell means. CNR points use fixed bins, averaging edges within cells, cells within stacks, then equally across stacks; connecting lines are not fitted trends. Open markers, raw; filled markers, restored; CPSAM, blue; cpdino, magenta. Diamonds in F and the depth plots identify cells from the second annotation round. The comparison comprises 1,214 human-marked edges across 51 cell planes and eight stacks; the second round contributes 664 edges across 28 planes at 50–90 µm. One human-flagged fragmented cell is excluded as a whole from both models and inputs in this conditional boundary view, leaving 50 planes, with full-data scores retained in the tables. Missing or multiple mask crossings are coverage outcomes, not zero errors. Per-edge membrane CNR uses native raw-image pixels around human-marked boundaries and normals from adjacent human points; it differs from the cell-wide membrane-shell CNR in B and C. Invalid CNR bands remain in the depth plots. Gray bands mark one lateral pixel (approximately 0.162 µm); dashed lines mark the theoretical lateral PSF FWHM (0.208 µm). Subpixel disagreement is not optical resolution. The annotations are sampled native XY planes from development examples: they measure boundary placement in the regenerated masks and are neither a held-out test nor independent whole-volume instance ground truth, and they do not validate the automated ridge estimate of A to E.

**Figure S6. Four-stage preprocessing overlays, related to Figure 4**. Rows show high/low-irradiance H2B (A/B; 1,820/224 mW/cm^2^, z=85 µm) and CAAX (C/D; 1,120/140 mW/cm^2^, z=95 µm). Columns show raw, black-reference subtraction, axial correction and denoising. Magenta: fixed restored fine-tuned cpdino; yellow: fine-tuned CPSAM evaluated at each stage; white: coincidence. Nuclear/cell probabilities are 0/−6. Native XY/XZ/YZ sections retain matched coordinates and whole-colony XY views. Scale bars: H2B XY 20 µm, CAAX XY 40 µm, orthogonal 10 µm. Stage-specific display windows aid boundary inspection. These examples measure agreement with model-derived references.

**Figure S7. Local CTC tracking comparison and published context, related to Figure 5**. (A, B) Per-sequence CLB scores on 18 three-dimensional and 20 two-dimensional public CTC training sequences, with identical silver-truth or marker detections and a leave-one-dataset-out BFS2 division veto. BFS2 uses a run of BFS2 main (1f79d49aa), validated on all 38 sequences with hash-matched division models; its settings differ from the earlier 2f8bea617 run only by the defaults main added or changed, alike for every sequence. HOCT links the same detections. Dagger marks a HOCT training dataset. (C, D) Published hidden-test CLB scores for HOCT^21^, Trackastra^34^ and ByoTrack^70^, shown separately by dataset; these are different movies and cannot be pooled with A and B. Missing published results are not imputed. (E) All nine metrics, averaged over defined pairs, with sample counts. CLB averages linking accuracy (LNK) and the biological score BIO(0); CT, complete tracks; TF, track fraction; BC(0), exact-frame division F1; CCA, cell-cycle accuracy; TRA, tracking accuracy; DET, detection accuracy. Bold indicates the higher mean at four-decimal precision. Ultrack’s separate CTB endpoint remains in the comparison workbook and is not substituted for CLB. The accompanying audit records frame coverage, input configuration, model hashes and valid scores for every sequence.

**Figure S8. Tracking runtime and memory scaling, related to Figure 5. (A to I)** Three dataset rows show CE at 10 and 40 frames and TRIF at 20 frames; columns show wall time, host memory and GPU allocation. Lower axes report input Gvox/frame, upper axes calibrated objects/frame; panel headers give mean objects per frame, whereas the Results quote per-frame maxima. Filled markers identify completed runs, open markers timeout incumbents and crosses limit attempts. Only completed measurements are connected. All axes are linear; low-volume insets repeat measured points without jitter. BFS2 and HOCT use matched inputs; HOCT uses its SCIP fallback without a Gurobi license. On the 40-frame CE series at 10,824 objects per frame, HOCT reached its 7,200 s solver limit and returned an incumbent solution after 9,013 s at 54.9 GiB peak host memory, where BFS2 took 313 s and 5.8 GiB. At 19,243 objects per frame (40 frames) and 80,910 per frame (10 frames), HOCT returned no usable solution, with 0 links. On TRIF at 14.2 Gvox per frame, HOCT exceeded the 150 GiB host-memory cap, whereas BFS2 completed in 1,856 s at 4.4 GiB. These limits describe HOCT with SCIP under this protocol, not HOCT with a commercial solver. Tiling tests preserve ground-truth correspondence but do not independently validate biological accuracy. Whole-movie volumes, exact object counts, fit uncertainty and resource definitions are in Table S4. The largest completed point is a measured bound, not a proven algorithmic limit. **(J, K)** Masks-only CPU tests compare in-memory and out-of-core tracking of five-frame synthetic tiled sequences. Voxel repetition increases the volume at a fixed 2,400 to 2,464 objects per frame; axes show tracking runtime and peak process RSS. At 2.43 Gvox per frame, in-memory tracking took 237.7 s and 22.58 GiB peak RSS; out-of-core tracking took 39.3 s and 1.94 GiB. Out-of-core peak RSS stayed at or below 2.52 GiB up to 46.0 Gvox per frame. **(L)** Two three-frame synthetic demonstrations: on four CPU threads, 155.3 Gvox and up to 155,648 objects per frame, tracked in 1,757 s at 3.77 GiB peak RSS; with GPU linking and a 16 GiB slab budget, 1,001.1 Gvox (one teravoxel) and up to 1,003,200 objects per frame, tracked in 14,424 s at 43.37 GiB peak RSS and 1.9 GiB of device memory, yielding 1,016,400 track identifiers. Both runs average 308 tracks and 8 parent links per tile, the same as the tile tracked alone; CTC export took a further 1,434 and 8,135 s. These are completed measurements, not algorithmic ceilings. The CPU tests are not runtime comparisons with the GPU tests in A to I, which also read the intensity images.

**(M to O)** GPU tracking of synthetic ten-frame series with nominally 50,000 to 1,000,000 nuclei per frame (53,656 to 1,064,500 generated, panel P; radius 3.5 µm; 0.70–0.79% of nuclei divide per frame in each series, of 4.5% attempted, because the generator cancels divisions whose daughters would overlap a neighbor) on one GPU under a 90% allocator cap: wall time per frame, peak host memory and whole-device GPU memory against objects per frame. Power-law exponents fit wall time and host memory across five completed BFS2 points; panel O shows whole-device GPU memory without a fitted exponent. The open marker is a control of 125,000 nuclei of twice the radius in the same 4.27 Gvox volume as the 1,000,000 point. The cross marks HOCT at 50,000 objects per frame, which exceeded the cap and, in a validation run without it, the 47.8 GiB device. **(P)** Exact CTC scores (TRA, LNK, BIO(0), OP_CLB(0)) of every completed point against the generator’s ground truth. Synthetic series test capacity under known lineages, not biological accuracy.

**Figure S9. Segmentation runtime and memory scaling, related to Figures 2 and 3**. Rows show nuclear segmentation at 2× downsampling, full-resolution nuclei, and two-compartment segmentation; columns show wall time, host memory and whole-device GPU memory. Input Gvox precedes cropping/downsampling; processed Cellpose voxels are recorded separately. C0 is the baseline Cellpose implementation; OOC is the final out-of-core implementation, with intermediates mapped to disk. Intermediate development variants are retained in the source tables but omitted from this before/after comparison. Windows and WSL series remain separate, with superseded/contaminated attempts excluded. Filled markers are completed runs; crosses are limit attempts. The largest retained Windows run processes 353.522 input Gvox and saves 103,044 nuclei in a losslessly compressed full-resolution mask. The star is one out-of-core run on a single NVIDIA H200 GPU (Beaker) that processes 1,060.567 input Gvox (1.06 teravoxels) and saves 300,945 nuclei in a losslessly compressed full-resolution mask. That run had ROI detection off. The H200 point is outside workstation scaling fits and documents capacity rather than matched accuracy. Small-control mask exactness and large-run completion are distinct findings. Linear axes and repeated low-volume insets preserve the measured ranges; no larger volume is extrapolated into an observation.

**Figure S10. Throughput and TensorRT rebuild reproducibility, related to Figure 1. (A)** Nuclear-plus-cell inference on one 197 × 810 × 803-voxel stack, BFS2 commit 2f8bea617 (22 October 2026), one NVIDIA RTX PRO 5000 Blackwell. Bars show the seven configurations named on the axis: the mean of two runs for the four fp32 PyTorch and TensorRT configurations with ROI and downsampling both on or both off, and one run for the bf16, ROI-only and downsampling-only PyTorch configurations; engine-build runs are excluded. Fold values are relative to the slowest configuration (PyTorch, fp32, ROI off, full resolution), so the 28.4-fold value combines ROI cropping, 2× downsampling and TensorRT, and cropping and downsampling change the masks. With ROI and 2× downsampling fixed, PyTorch and TensorRT take 172.48 and 54.30 s for inference and 192.30 and 78.15 s wall time (3.18-fold and 2.46-fold speedups). Their 181 nuclear and 198 cell labels all match at IoU > 0.5; mean matched IoU is 0.9995 and 0.9992, respectively. These are prediction-agreement measurements, not independent accuracy. The complete saved-mask comparisons, including full-resolution results and repeat hashes, accompany the source data.

**(B)**Two-channel Cellpose 3 denoising on the same stack: cold fp32, warm fp32 and bf16 PyTorch runs (one each) and the mean of two cached TensorRT fp16 runs. Warm PyTorch and TensorRT phase times are 69.51 and 30.34 s (2.29-fold); corresponding wall times are 75.10 and 35.70 s (2.10-fold).

**(C)**Independent output-array checks on three early Liberali frames compare reusing a saved engine, rebuilding a fresh engine without a shared timing cache, and replaying the timing cache in its standard and strict modes. Points show the fraction of denoised voxels that change. The table reports changed segmentation-label voxels at each frame; label changes can include ID permutations. Both replay modes give identical arrays in these tests. The segmentation frames contain 1, 1 and 3 instances, so this is a small reproducibility check, not an accuracy benchmark. The matched post-repair PyTorch/TensorRT comparison in A uses a separate stack and does not imply array equality between backends.

**Figure S11. The natural-language assistant, related to Figure 1. (A)** Components and data flow. The assistant runs through the user’s own Claude Code program and acts only through 23 BFS2 tools served on the local machine. Text, file metadata, parameter values and summary statistics are sent to the model service. Image pixels are not sent. **(B)** With no saved project, notes or recipes, a plain-language request creates a project for the Figure 5 lattice series. The reply summarizes the file metadata, and the expanded steps list the BFS2 tools it called. **(C, second page)** The Track page lists each setting the assistant changed, with the previous and new value, the reason and the evidence. Selected rows can be undone, and the page’s widgets show the new values. **(D)** A parameters file from another project was imported and the input set to a single timepoint file. Start-of-stage checks found one blocking error, BFS2 derived and applied the fix, and the assistant listed the imported values it left for the user to decide. **(E, third page)** A user correction is saved as a note for all projects. A second project lists the note under “Notes Claude keeps”, and its setup reply applies the note without asking. Panels are excerpts of one session, shown in full in Video S1. Screenshots were taken at BFS2 commit 4b66ae47c (version 2.37.2) with Claude Code 2.1.312 and model alias opus (Opus 5.5, high effort) on 27 October 2026. The figure shows capabilities and contains no measurements.

**Figure S12. The Data Viewer links measurements, lineages and selections, related to Figure 1**. Screenshots of the BFS2 Data Viewer (version 2.41.0, commit 1f79d49aa) displaying the tracks that BFS2 wrote for the Figure 5 lattice light-sheet series (H2B-labeled AICS-0061 hiPSC colony, T100–T299, 5 min per frame). The viewer shows the tracker’s output as written: 38,143 objects in 374 tracks, including the 20 tracks that Figure 5 removes after review as not being cells. Volumes and positions are those of the released tracking records, placed in the project’s feature table under BFS2’s column names. The images and the feature table of this acquisition are not in the released data, so no intensity or texture feature appears. **(A)** The Chart section of the control rail beside the main chart. Chart type, X axis, Y features and color are picked from the columns of the project’s tables. Here nuclear volume (gpu_volume_um3_C1, in µm^3^) is plotted against time for all 374 tracks. The cards beneath summarize the view: 38,141 objects, 374 tracks and 200 timepoints. The viewer’s default outlier rule leaves out two objects above 2.5 times the median volume. **(B)** The lineage panel, with time running downward. Clicking the node of track 147, a daughter of the track 11 division shown in Figure 1C, with “Parent ⍰ daughters” chosen loads that cell, its mother (11) and its daughters (472 and 475) into every panel and highlights them in orange. **(C)** The main chart after that click: the five frames of the mother before it divides, one complete cell cycle of track 147 (15.4 h) and the first frames of its daughters. **(D, second page)** The main chart maximized and drawn with markers. A box selection of track 147 from 9.0 to 23.4 h (174 points) followed by “Fit linear” overlays the regression and reports its slope in physical units, 35.38 µm^3^ per hour (*R*^2^ = 0.949). The selection outline clears when the fit is drawn. **(E)** A table panel added from the panel menu lists the 210 selected objects and has an “Export CSV” button. The rows shown span the division: track 11 ends at T104 and track 147 starts at T105 with about half the volume. Panels are parts of viewer windows, cropped so that the viewer’s smallest type prints at 7 pt. The light theme was chosen in the viewer, and its charts keep a dark plot style. The viewer’s “Visualize in napari” button and a double-click on a data point send tracks to a paired napari window that shows the images. That window is not shown because the image volumes are not on the capture workstation. Screenshots were taken on 12 November 2026. The figure shows capabilities and reports no new measurement: the card values and the fitted slope illustrate what the viewer displays for these tracks.

**Figure S13. Depth-attenuation exponential fits, related to Figures 1 and 4. (A, B)** Signal against depth in one low-irradiance scene (scene S21 of acquisition 3500008568, the volume shown in Figure 1B), for H2B at 640 nm (A) and CAAX at 488 nm (B). Upper plots: circles show the signal statistic that BFS2 fits, the 99.5th minus the 10th percentile of each black-reference-subtracted plane, recomputed from the released volume, which keeps every second plane and every second pixel (111 planes). The colored line is the exponential that BFS2 saved for that scene and channel, *I*(*z*) ∝ *e*^−*αz*^; on the logarithmic axis it is a straight line. It runs from the first fitted plane (dotted line), where the signal peaks, to the last plane of the stack. The dashed line is the target, the 60th percentile of the statistic. Over the fitted planes the saved fit accounts for 96% of the variance of the log statistic in both channels (*R*^2^ 0.962 for H2B, 0.960 for CAAX), with half-depths of 82.6 and 34.3 µm. Lower plots: the resulting gain. The line is the gain the fit implies, the target divided by the fitted signal and never less than 1, so amplification begins where the fit falls below the target (48.7 µm for H2B, 42.6 µm for CAAX). Circles are the gain that was applied, recovered from the released voxels before and after correction and drawn every 4 µm. The implied gain lies within the recovered bounds in all 111 planes of both channels and reaches 1.67-fold (H2B) and 3.90-fold (CAAX) at the deepest plane. **(C)** The fitted decay of every scene. Each line is one saved fit relative to its value at the first fitted plane, drawn to the last plane of its stack, for 25 high-irradiance scenes (acquisition 3500008161) and 25 low-irradiance scenes (acquisition 3500008568) per channel, 100 fits in all. The dotted line marks one half. **(D)** Half-depth, ln2/*α*, of the same 100 fits. Bars and numbers are medians of 25 scenes: 28.0 µm for CAAX and 38.1 µm for H2B at high irradiance, and 31.0 and 68.7 µm at low irradiance. Depth is the plane index multiplied by the 0.5 µm axial step. Measured points exist for the one scene whose voxels are released; C and D show fitted models only. The fits describe the pipeline’s background-subtracted intensity statistic, which also falls where the specimen thins, and are not optical attenuation coefficients.

**Figure S14. Segmentation and tracking capacity at a glance, related to Figures 2, 3 and 5**. Filled markers are completed runs, joined by a line within each configuration; crosses are runs that reached a configured resource limit. Both axes are logarithmic. **(A)** Input volume of nuclear segmentation at twofold downsampling, in gigavoxels (Gvox, 10^9^ voxels). Inputs are XY-tiled copies of one restored lattice light-sheet H2B timepoint. On one workstation (one 48 GB GPU, 256 GB host memory), the in-memory baseline completed 5.5 Gvox (8 copies; 1,606 nuclei in 6.6 min, whole-device GPU peak 37.59 GiB) and reached the 90% GPU allocation cap at 11.0 Gvox and the 150 GiB host-memory cap at 22.1 Gvox. Streamed (out-of-core) execution on the same workstation completed inputs from 0.7 to 353.5 Gvox, under WSL up to 44.2 Gvox and under native Windows from 5.5 to 353.5 Gvox. The largest (512 copies, 64 times the largest input the baseline completed) saved a mask of 103,044 nuclei in 10 h 45 min with a GPU peak of 8.87 GiB. One NVIDIA H200 GPU in a cluster job completed 1,060.6 Gvox (1.06 teravoxels; 1,536 copies) with ROI detection off, saving 300,945 nuclei in 44 h 41 min with a GPU peak of 3.28 GiB. Both times include mask saving. The H200 run differs from the workstation runs in hardware and settings, so it is a separate capacity point and its nuclear count is not comparable with theirs. **(B)** Nuclei per frame in GPU tracking of synthetic ten-frame series on one workstation GPU under a 90% allocation cap, plotted at the largest frame of each series. BFS2 completed five series that start with 50,000 to 1,000,000 nuclei and reach 53,656 to 1,064,500 through division. The largest took 895 s per frame with a whole-device GPU peak of 6.77 GiB and scored TRA 1.000 against the generated lineages. HOCT, given the smallest series, ran out of GPU memory at the cap (whole-device peak 43.2 GiB) and failed again in a validation run without the cap, so no HOCT run completed and larger series were not attempted. Segmentation inputs are tiled copies of a real image and tracking inputs are synthetic nuclei: these runs establish processing capacity, not biological accuracy in an intact organism. In 149 smaller matched comparisons covering 46 distinct mask files, streamed masks were byte-identical to their in-memory counterparts (`data/performance_scaling_2026-10-05/raw/segmentation/compare.csv).` Runtime, memory and scratch use for every point are in Figures S8 and S9 and Table S4.

**Video S1. A recorded assistant session, related to Figure 1**. The session behind Figure S11 at 1920 × 1080: project setup by plain-language request, the Track page’s list of changed settings, start-of-stage checks after importing another project’s settings, a correction saved for all projects, and its use in a second project. Actions play in real time. The assistant’s four waits play at 8× speed with an on-screen label, and idle stretches are cut. A red ring marks the pointer. One attempt with an OME-Zarr organoid dataset is omitted because BFS2 2.37.2 does not read the OME-Zarr time axis; the receipt records it. Software and model as in Figure S11.

**Table S1. Matched segmentation evaluation context, related to Figures 2 and 3**. Per-acquisition ranges summarize the three nonreference models; restored cpdino self-agreement is excluded from these ranges. Reference and training limitations remain explicit.

**Table S2. Per-scene model and preprocessing scores, related to Figures 2 to 4**. Per-scene metrics retain model, input, irradiance and reference identities.

**Table S3. Reviewed tracking metrics and endpoint accounting, related to Figure 5**. Current corrected BFS2 and HOCT use the same amended reference and biological exclusion policy; original and earlier rerun comparisons remain archived.

**Table S4. Throughput and scaling measurements, related to Figures 1 and 5**. Observed timings, counts and resource definitions distinguish matched backends, sampling choices and completed scaling runs; segmentation scaling rows record the GPU model and whether ROI detection ran.

**Table S5.** BFS2 capabilities and the evidence provided in this study, related to Figure 1. Each capability is marked as benchmarked (evaluated quantitatively in a display item), demonstrated (shown or used in this study without an accuracy claim) or available (implemented and documented, not evaluated here).

| Capability | What it lets a user do | Evidence in this study | Where |
|---|---|---|---|
| Black-reference subtraction and depth-attenuation correction | Removes the camera offset and equalizes intensity with depth using a fitted exponential | Benchmarked | Figures 1B, 4, 7 and S13 |
| Photobleaching correction | Keeps intensities comparable across a time series | Available | STAR Methods |
| Denoising with the Cellpose3 network (PyTorch or TensorRT) | Recovers nuclei and membranes from low-light acquisitions | Benchmarked | Figures 2 to 4, 6 and 7 |
| Nuclear and whole-cell instance segmentation in 2D and 3D, with base or fine-tuned Cellpose models | Produces masks for both compartments of each cell | Benchmarked | Figures 2, 3 and 6 |
| Compartment harmonization | Gives each nucleus and its cell one identifier so their measurements join | Demonstrated | Figure 3; STAR Methods |
| Merged-object detection and local re-segmentation | Flags and splits fused nuclei | Available | STAR Methods |
| Segmentation fine-tuning from reviewed masks | Adapts a model to a new specimen or microscope | Demonstrated | Checkpoints of Figures 2 to 6; STAR Methods |
| Label-free prediction of nuclear and cellular channels, with fine-tuning | Gives nuclear and cell masks without dedicated nuclear or membrane reporters | Demonstrated on four nuclear validation volumes. The whole-cell predictor was evaluated in one comparison of training losses. | Figure S1; STAR Methods |
| Structure segmentation (MegaSeg<sup>60</sup>, Nellie) | Segments a tagged structure or individual organelles | Demonstrated | Figure S1 |
| Tracking with division detection and a corrective second pass | Follows nuclei and their divisions through a movie | Benchmarked | Figures 5, 6 and S7 |
| GPU measurements: intensity, size and shape, texture, granularity, radial distribution and colocalization | Measures each object in physical units | Demonstrated | Classifier features of Figure 7; STAR Methods |
| Annotation in napari and classifier training | Turns reviewed labels into a phenotype classifier applied to every cell | Benchmarked for sensitivity to image preprocessing | Figures 1C and 7 |
| Data Viewer | Plots measurements, lineages and selections and links them to the images | Demonstrated | Figure S12 |
| Data Viewer curve fits, plate maps, embeddings and project comparison with batch-effect QC | Fits growth and dose-response curves, maps plates, embeds objects and grades batch effects between projects | Available | STAR Methods |
| Plugins (spheroid thickness, cell-sorting kinetics, tissue fluidization and others) | Adds laboratory-specific analyses to the interface and batch runs | Available | STAR Methods |
| Graphical, command-line and Python interfaces on one saved configuration | Tunes settings on one volume and reruns them unchanged on a batch | Demonstrated | Figure 6 stages ran from one saved parameter file; STAR Methods |
| TensorRT acceleration | Shortens inference while preserving the objects | Benchmarked | Figures 1D and S10 |
| Out-of-core segmentation and tracking | Processes volumes and object counts larger than memory | Benchmarked for capacity and output agreement | Figures S8, S9 and S14 |
| Container and GPU-cluster execution | Runs the same configuration on other machines | Demonstrated | Teravoxel run of Figure S9; STAR Methods |
| Run records, recipes and presets | Records the settings, versions and models behind each output | Available | STAR Methods |
| OME-Zarr export with measurement tables | Keeps images and labels readable by other bioimaging tools | Available | STAR Methods |
| Language-model assistant (optional) | Configures and checks a project from a written request | Demonstrated | Figure S11; Video S1 |
| Assistant analysis tools (optional) | Queries feature tables, fits curves and answers questions about a Data Viewer chart | Available | STAR Methods |
| Windows and Linux installers, documentation and example datasets | Starts a first analysis without programming experience | Available | STAR Methods, Getting started |

