## Supplementary material for "Image denoising is critical for 3D cell segmentation and quantitative lineage analysis": Figure S1

**A**

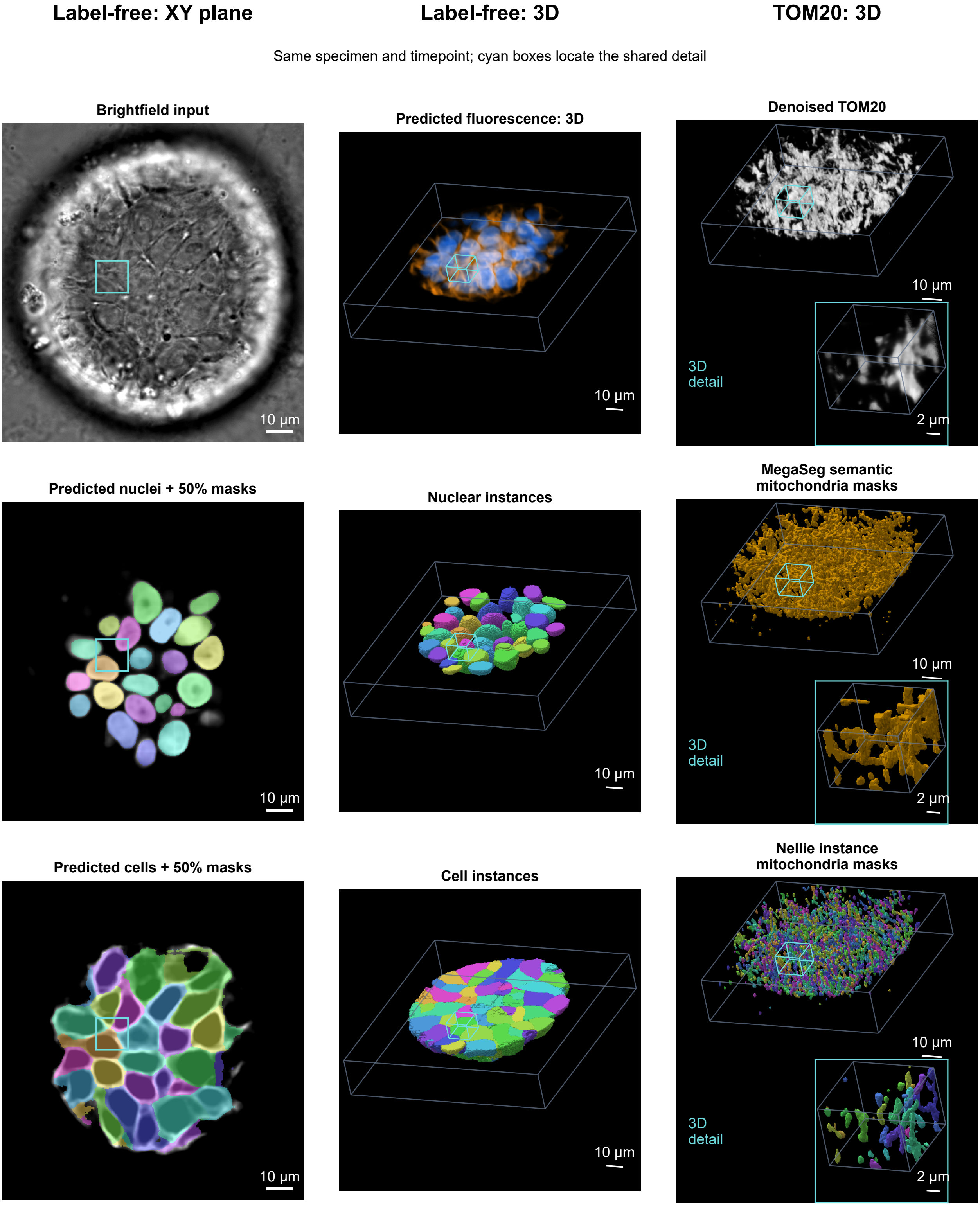



Blue: predicted nuclei; gold: predicted cell fluorescence (3D).

XY: z = 13.5 µm. Instance masks: cpdino, CP = 0; colours identify labels.
