## Supplementary material for "Image denoising is critical for 3D cell segmentation and quantitative lineage analysis": Figure S2

### Fine-tuned CPSAM: raw and restored inputs; CP 0

Same model in both rows; fixed restored cpdino reference

#### A High irradiance: 1820 mW/cm$^2$ (640 nm)

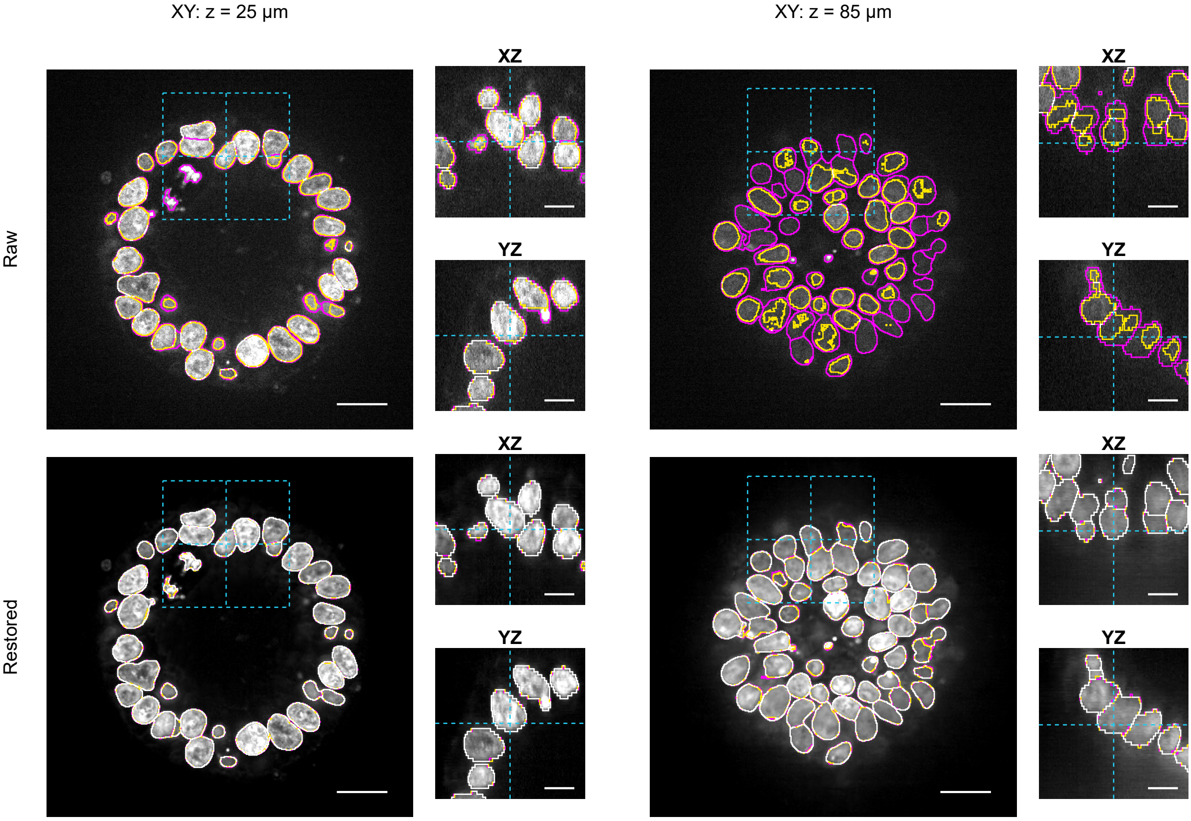



#### B Low irradiance: 224 mW/cm$^2$ (640 nm)

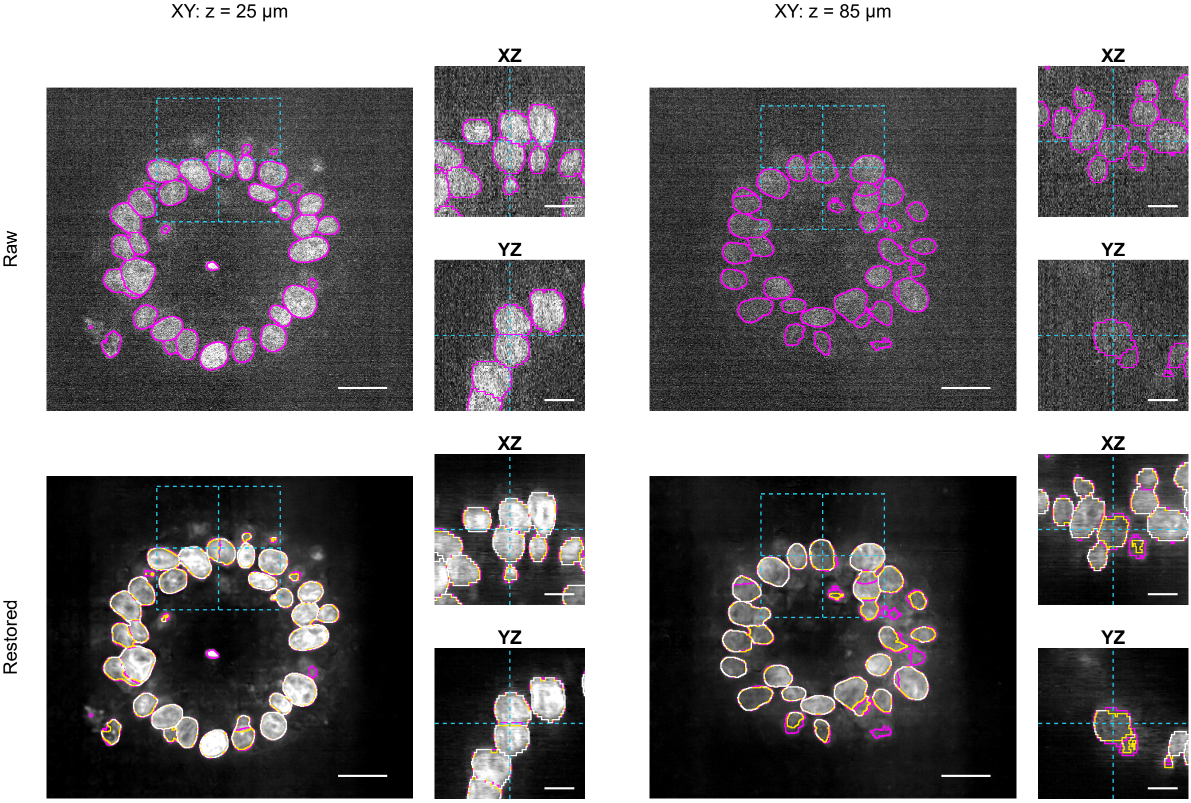



Magenta: restored cpdino reference; yellow: CPSAM; white: coincidence.

CP 0; bars: XY 20 µm, XZ/YZ 10 µm.

### Fine-tuned CPSAM v2: raw and restored inputs; CP 0

Same model in both rows; fixed restored cpdino reference

#### A High irradiance: 1820 mW/cm$^2$ (640 nm)

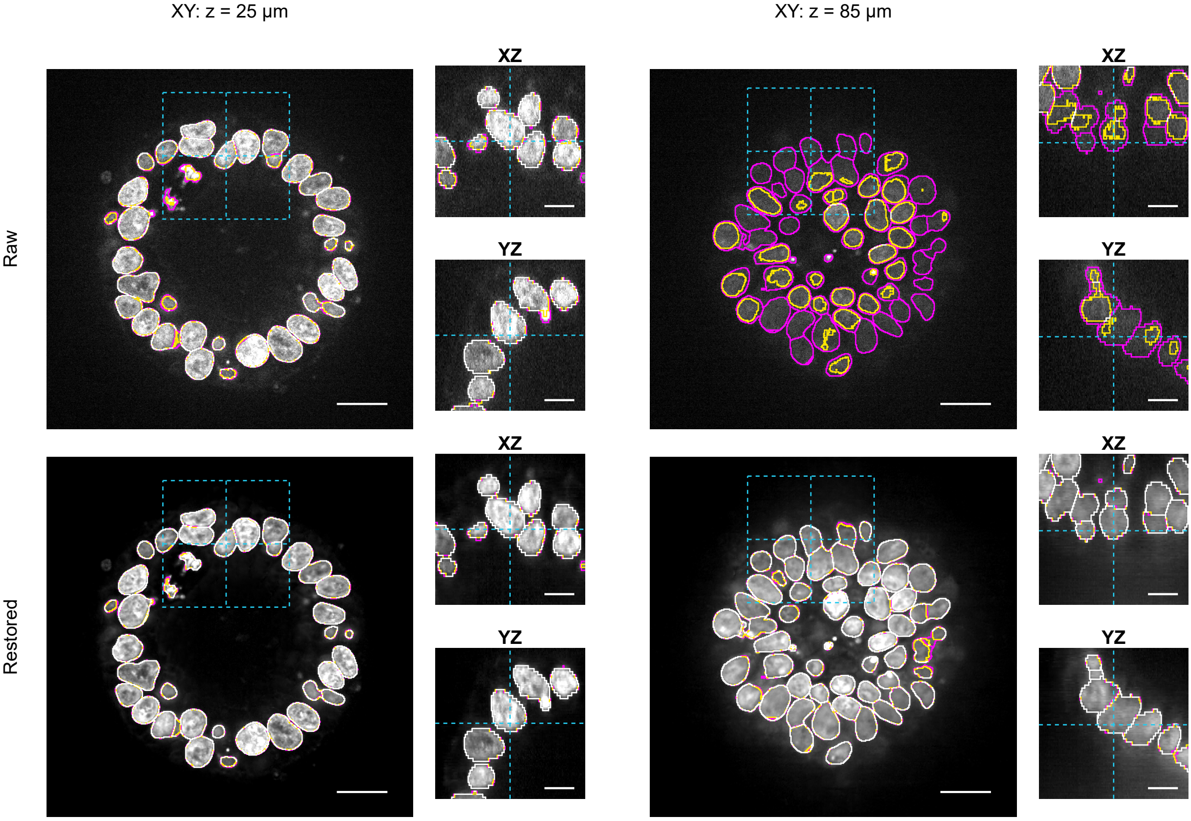


#### B Low irradiance: 224 mW/cm$^2$ (640 nm)

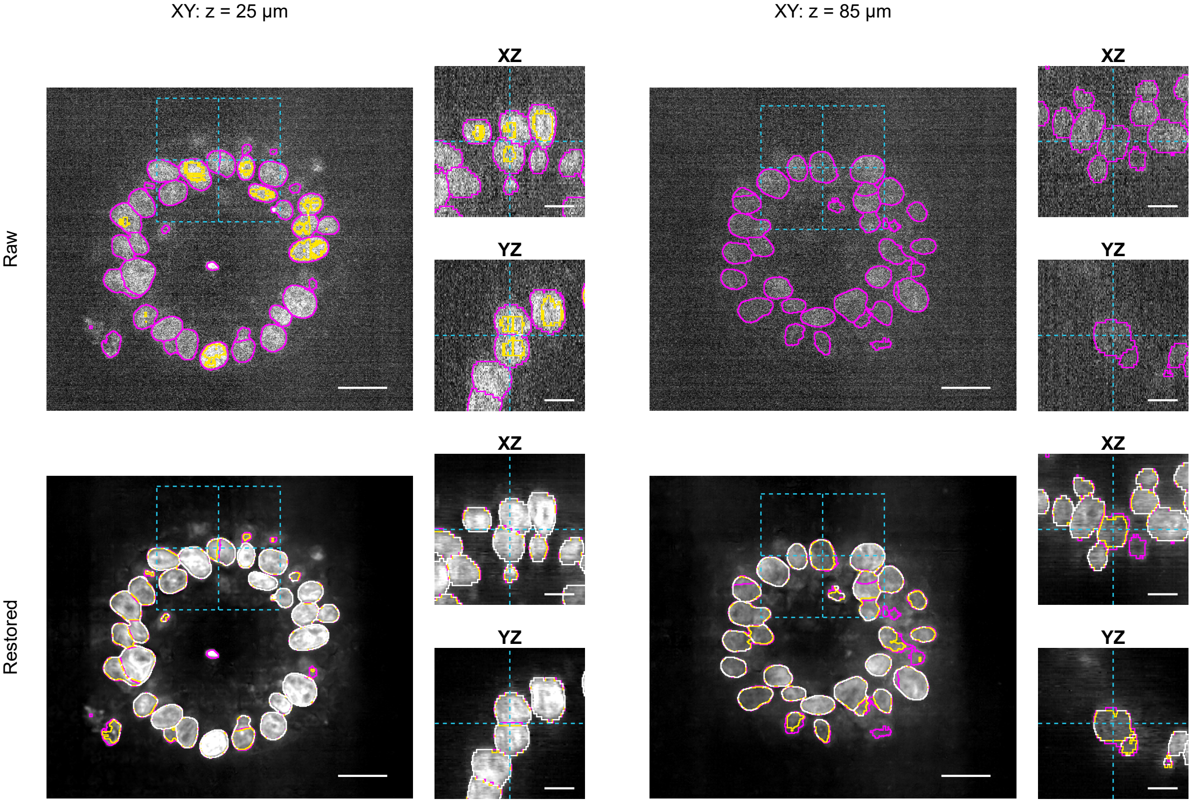


Magenta: restored cpdino reference; yellow: CPSAM v2; white: coincidence.

CP 0; bars: XY 20 µm, XZ/YZ 10 µm.

### Fine-tuned cpdino: raw and restored inputs; CP 0

Raw: cpdino(raw) vs cpdino(restored); restored: identical reference masks

#### A High irradiance: 1820 mW/cm$^2$ (640 nm)

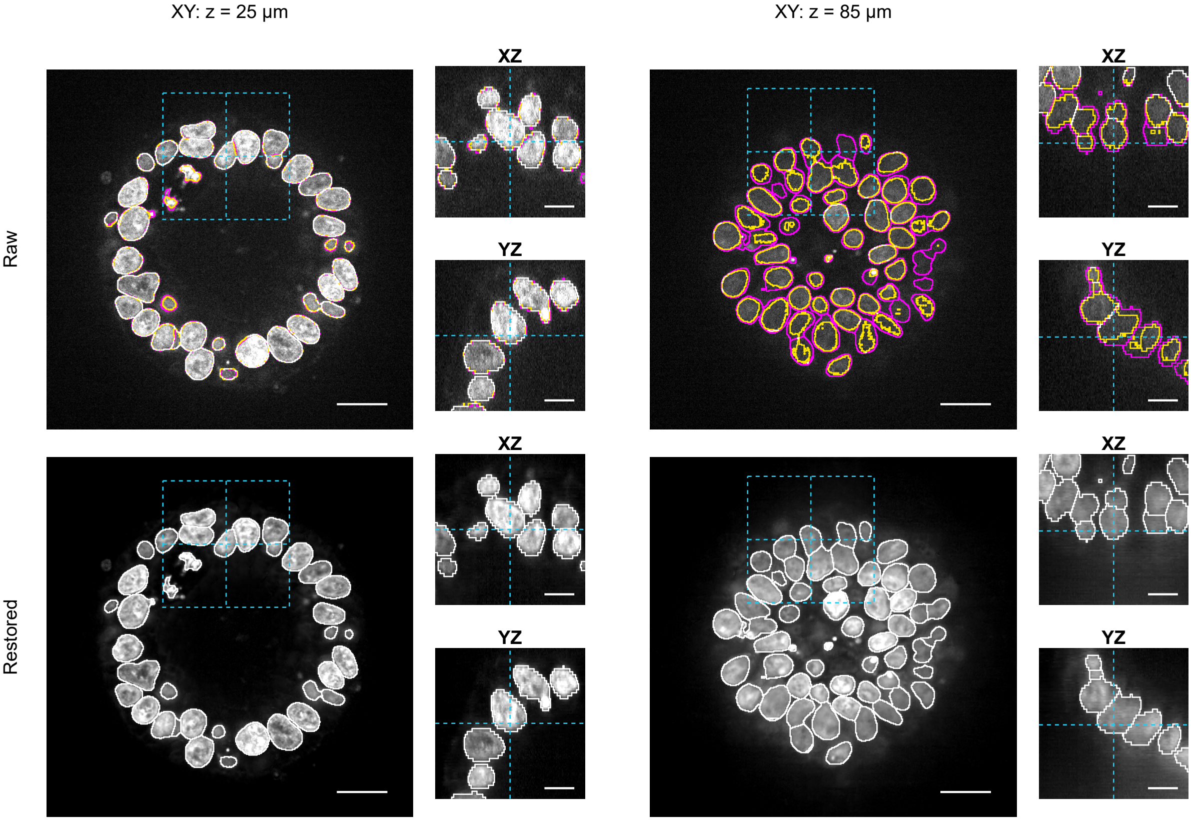


#### B Low irradiance: 224 mW/cm$^2$ (640 nm)

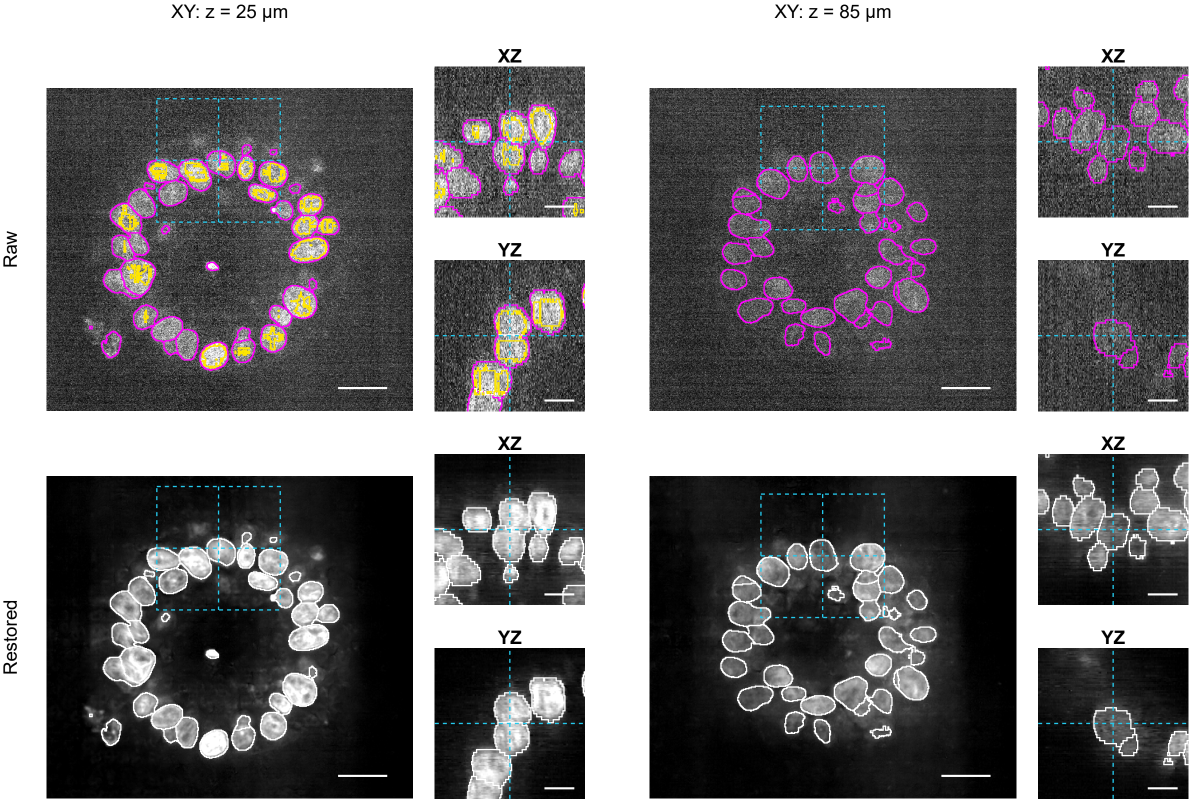


Magenta: restored cpdino reference; yellow: cpdino; white: coincidence.
Restored row compares the reference to itself. CP 0; bars: XY 20 µm, XZ/YZ 10 µm.

### Fine-tuned cpdino-ViT-B: raw and restored inputs; CP 0

Same model in both rows; fixed restored cpdino reference

**A** **High irradiance: 1820 mW/cm$^2$ (640 nm)**

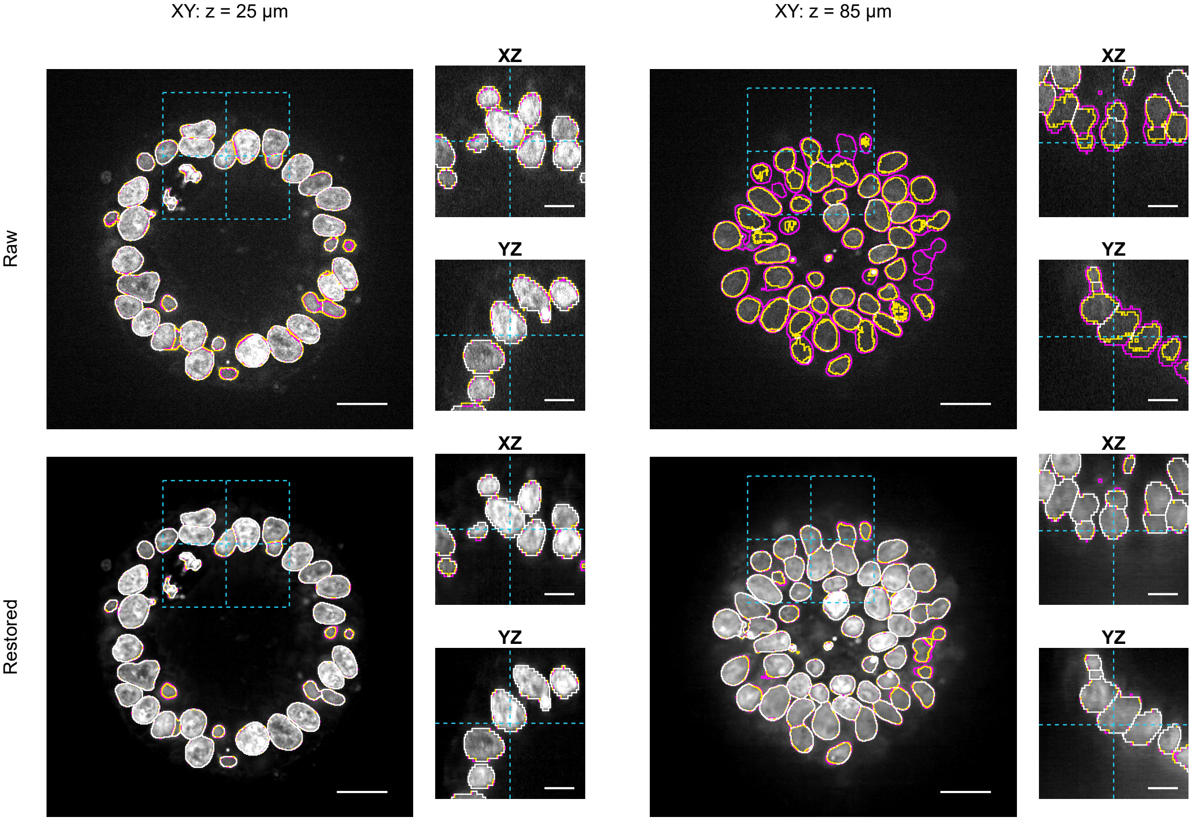


**B** **Low irradiance: 224 mW/cm$^2$ (640 nm)**

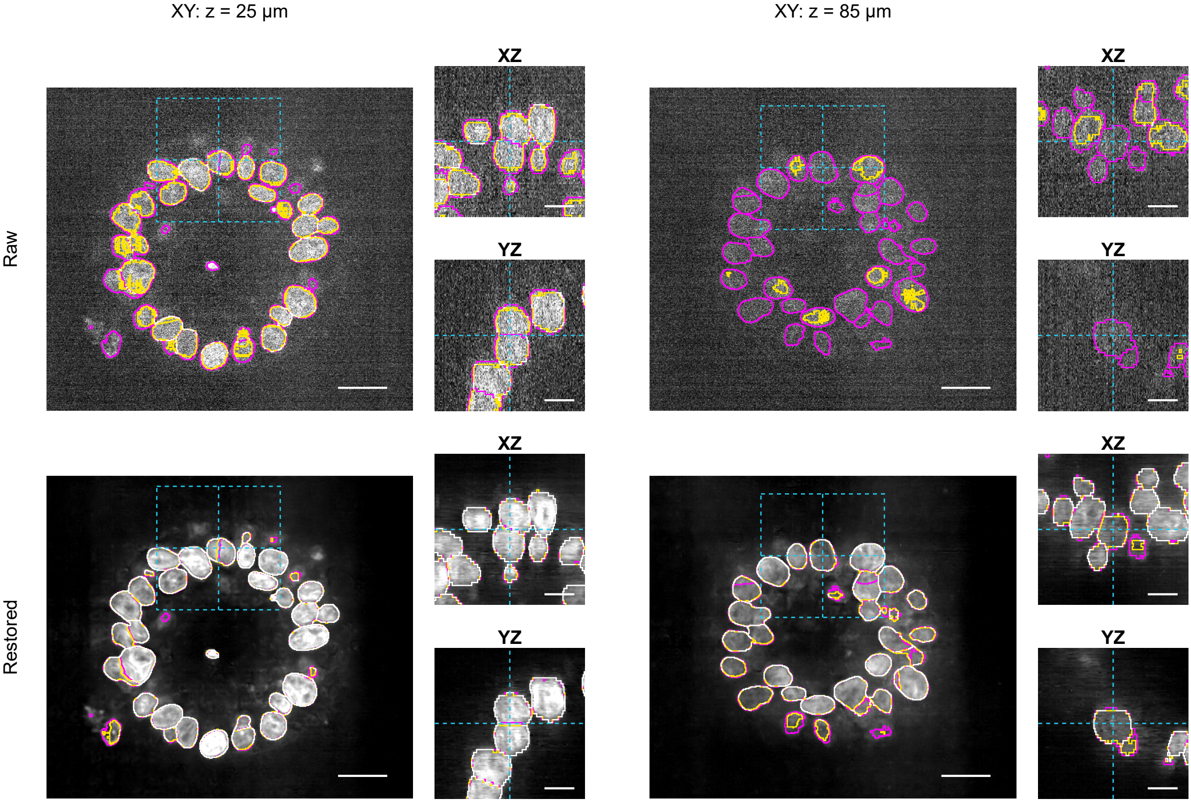


Magenta: restored cpdino reference; yellow: cpdino-ViT-B; white: coincidence.
CP 0; bars: XY 20 µm, XZ/YZ 10 µm.
