## Supplementary figures and images for "Image denoising is critical for 3D cell segmentation and quantitative lineage analysis"

### Figure S3

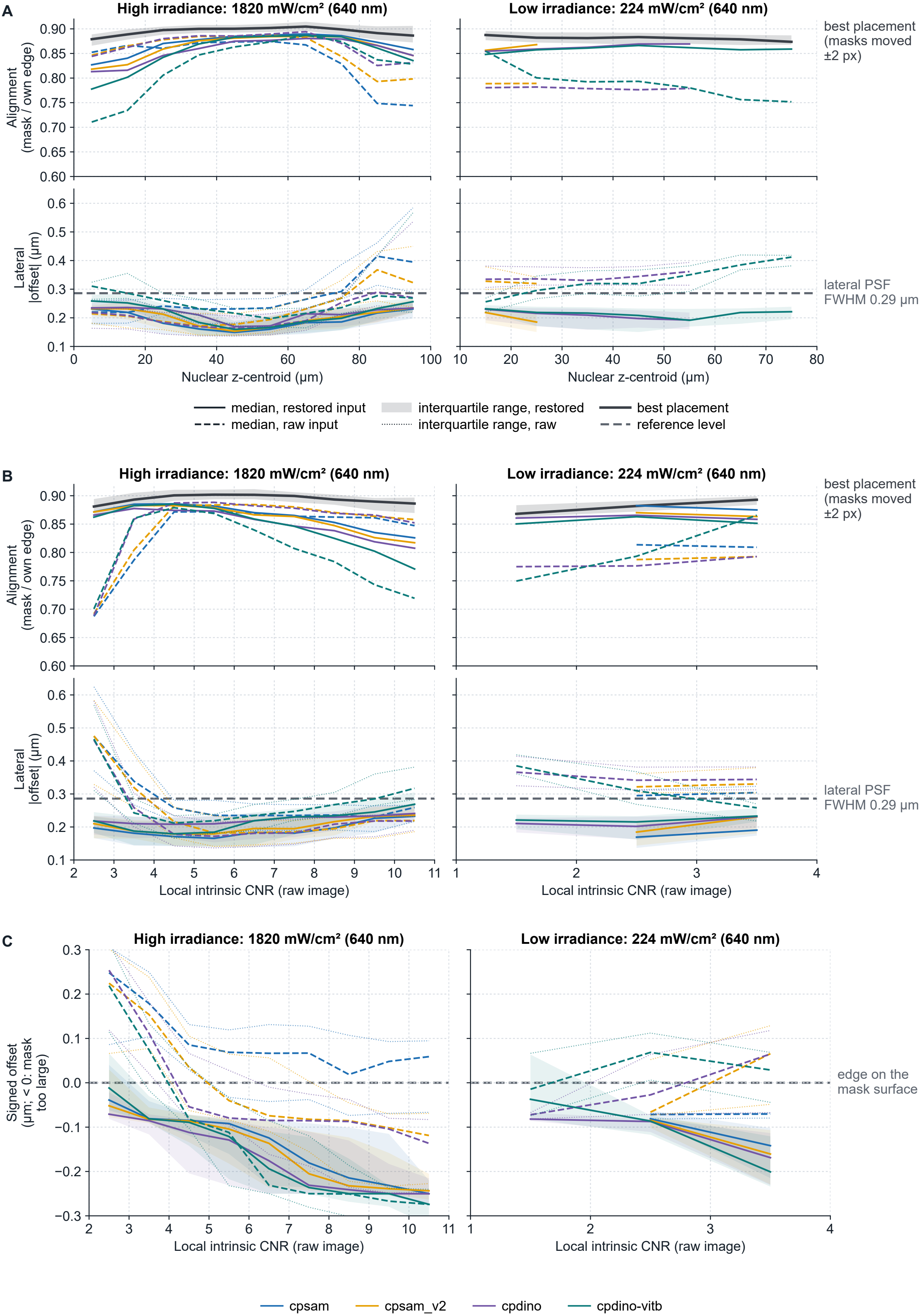

A
High irradiance: 1820 mW/cm² (640 nm)
Low irradiance: 224 mW/cm² (640 nm)
Alignment (mask / own edge)
0.90
0.85
0.80
0.75
0.70
0.65
0.60
best placement (masks moved ±2 px)
Lateral |offset| (µm)
0.6
0.5
0.4
0.3
0.2
0.1
lateral PSF FWHM 0.29 µm
0 20 40 60 80 100
10 20 30 40 50 60 70 80
Nuclear z-centroid (µm)
Nuclear z-centroid (µm)
median, restored input
median, raw input
interquartile range, restored
interquartile range, raw
best placement
reference level
B
High irradiance: 1820 mW/cm² (640 nm)
Low irradiance: 224 mW/cm² (640 nm)
Alignment (mask / own edge)
0.90
0.85
0.80
0.75
0.70
0.65
0.60
best placement (masks moved ±2 px)
Lateral |offset| (µm)
0.6
0.5
0.4
0.3
0.2
0.1
lateral PSF FWHM 0.29 µm
2 3 4 5 6 7 8 9 10 11
1 2 3 4
Local intrinsic CNR (raw image)
Local intrinsic CNR (raw image)
C
High irradiance: 1820 mW/cm² (640 nm)
Low irradiance: 224 mW/cm² (640 nm)
Signed offset (µm; < 0: mask too large)
0.3
0.2
0.1
0.0
−0.1
−0.2
−0.3
edge on the mask surface
2 3 4 5 6 7 8 9 10 11
1 2 3 4
Local intrinsic CNR (raw image)
Local intrinsic CNR (raw image)
cpsam
cpsam_v2
cpdino
cpdino-vitb

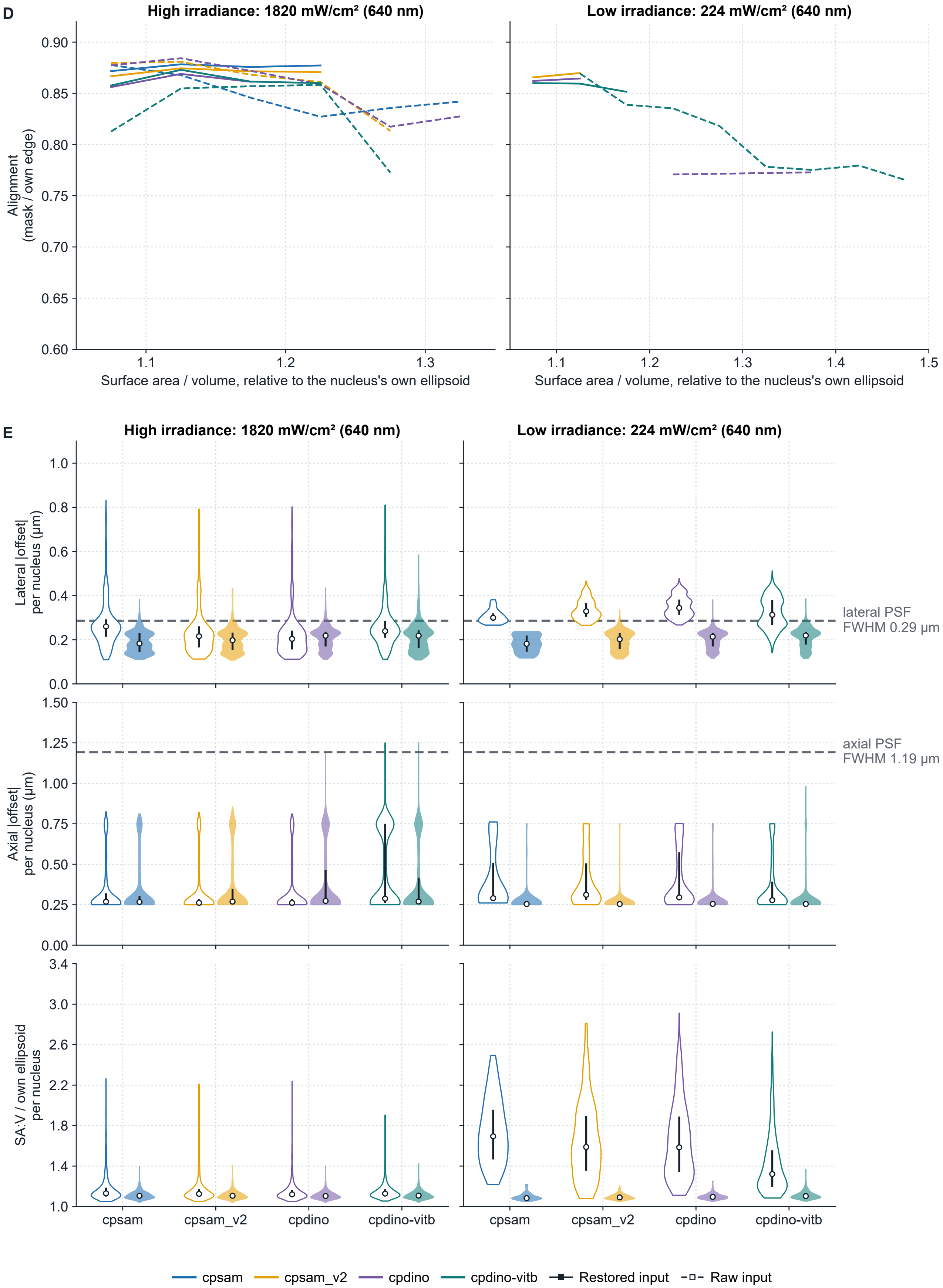

D
High irradiance: 1820 mW/cm² (640 nm)
Low irradiance: 224 mW/cm² (640 nm)
Alignment (mask / own edge)
0.90
0.85
0.80
0.75
0.70
0.65
0.60
1.1 1.2 1.3
1.1 1.2 1.3 1.4 1.5
Surface area / volume, relative to the nucleus's own ellipsoid
Surface area / volume, relative to the nucleus's own ellipsoid
E
High irradiance: 1820 mW/cm² (640 nm)
Low irradiance: 224 mW/cm² (640 nm)
Lateral |offset| per nucleus (µm)
1.0
0.8
0.6
0.4
0.2
0.0
lateral PSF FWHM 0.29 µm
Axial |offset| per nucleus (µm)
1.50
1.25
1.00
0.75
0.50
0.25
0.00
axial PSF FWHM 1.19 µm
SA:V / own ellipsoid per nucleus
3.4
3.0
2.6
2.2
1.8
1.4
1.0
cpsam cpsam_v2 cpdino cpdino-vitb
cpsam cpsam_v2 cpdino cpdino-vitb
cpsam
cpsam_v2
cpdino
cpdino-vitb
Restored input
Raw input

### Figure S13

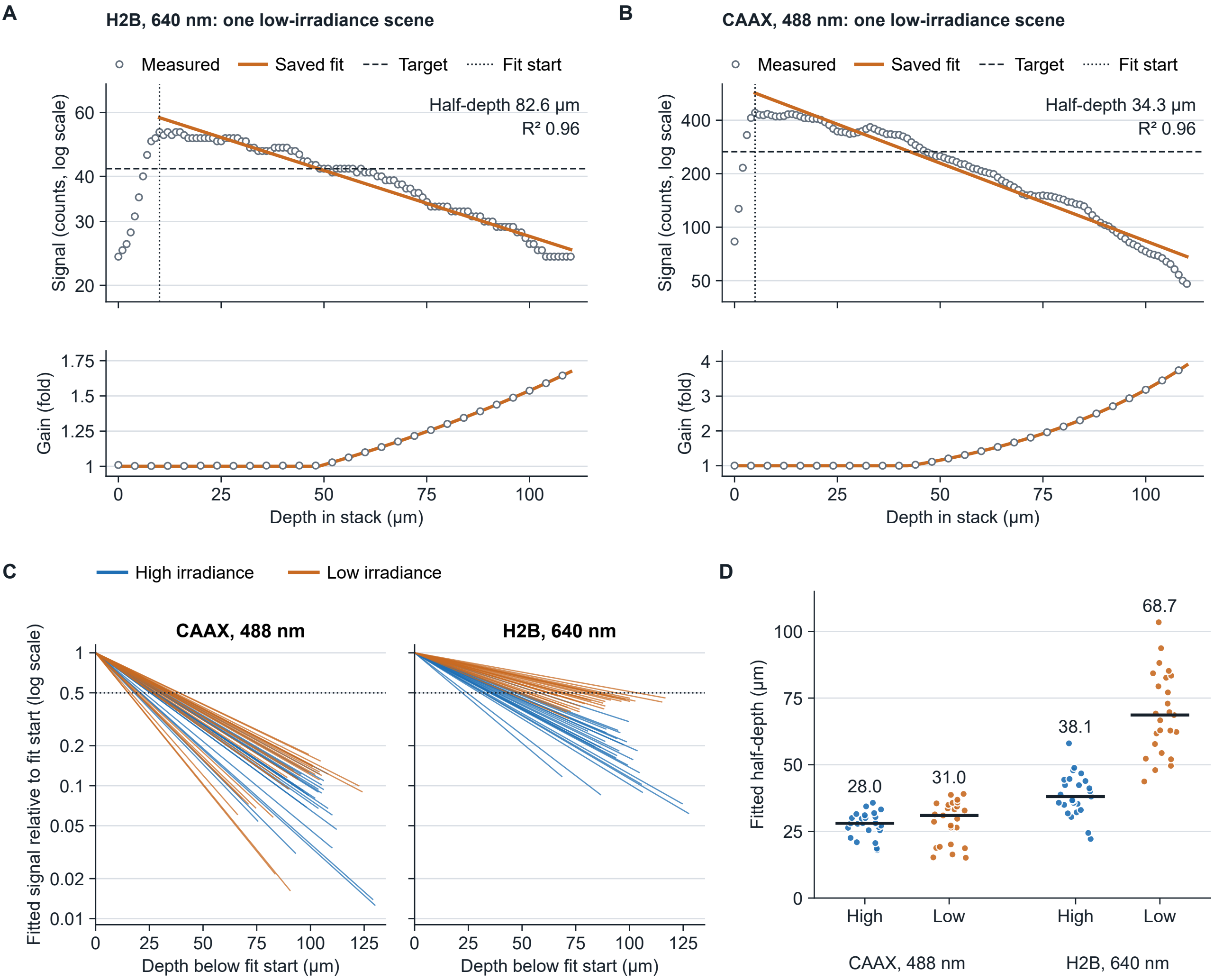

A
H2B, 640 nm: one low-irradiance scene
Measured
Saved fit
Target
Fit start
Half-depth 82.6 µm
R² 0.96
Signal (counts, log scale)
60
40
30
20
Gain (fold)
1.75
1.5
1.25
1
0 25 50 75 100
Depth in stack (µm)
B
CAAX, 488 nm: one low-irradiance scene
Measured
Saved fit
Target
Fit start
Half-depth 34.3 µm
R² 0.96
Signal (counts, log scale)
400
200
100
50
Gain (fold)
4
3
2
1
0 25 50 75 100
Depth in stack (µm)
C
High irradiance
Low irradiance
CAAX, 488 nm
Fitted signal relative to fit start (log scale)
1
0.5
0.2
0.1
0.05
0.02
0.01
0 25 50 75 100 125
Depth below fit start (µm)
H2B, 640 nm
0 25 50 75 100 125
Depth below fit start (µm)
D
Fitted half-depth (µm)
100
75
50
25
0
28.0
31.0
38.1
68.7
High
Low
High
Low
CAAX, 488 nm
H2B, 640 nm

### Figure S14

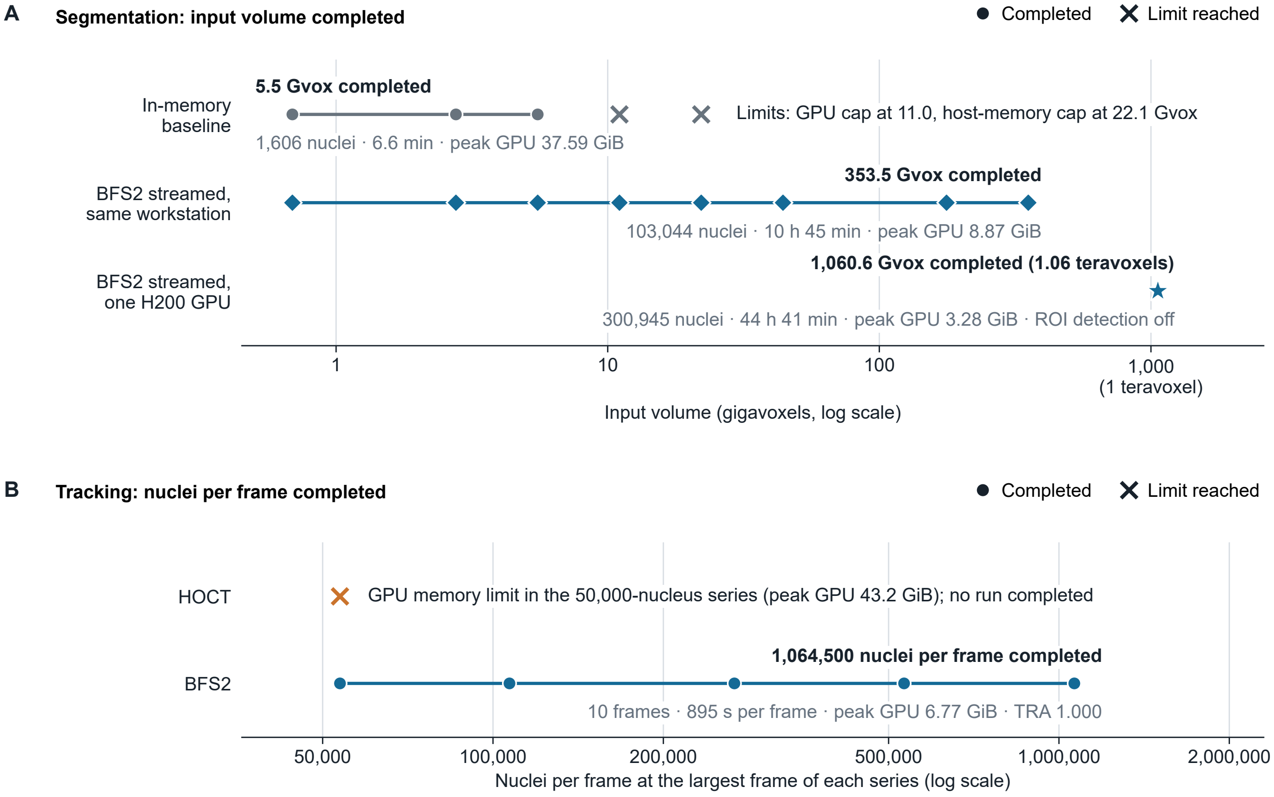

A
Segmentation: input volume completed
Completed
Limit reached
In-memory baseline
5.5 Gvox completed
1,606 nuclei · 6.6 min · peak GPU 37.59 GiB
Limits: GPU cap at 11.0, host-memory cap at 22.1 Gvox
BFS2 streamed, same workstation
353.5 Gvox completed
103,044 nuclei · 10 h 45 min · peak GPU 8.87 GiB
BFS2 streamed, one H200 GPU
1,060.6 Gvox completed (1.06 teravoxels)
300,945 nuclei · 44 h 41 min · peak GPU 3.28 GiB · ROI detection off
1
10
100
1,000 (1 teravoxel)
Input volume (gigavoxels, log scale)
B
Tracking: nuclei per frame completed
Completed
Limit reached
HOCT
GPU memory limit in the 50,000-nucleus series (peak GPU 43.2 GiB); no run completed
BFS2
1,064,500 nuclei per frame completed
10 frames · 895 s per frame · peak GPU 6.77 GiB · TRA 1.000
50,000
100,000
200,000
500,000
1,000,000
2,000,000
Nuclei per frame at the largest frame of each series (log scale)
