## Supplementary material for "Image denoising is critical for 3D cell segmentation and quantitative lineage analysis": Figure S4

### Fine-tuned CPSAM: raw and restored inputs; CP −6

Same model in both rows; fixed restored cpdino reference

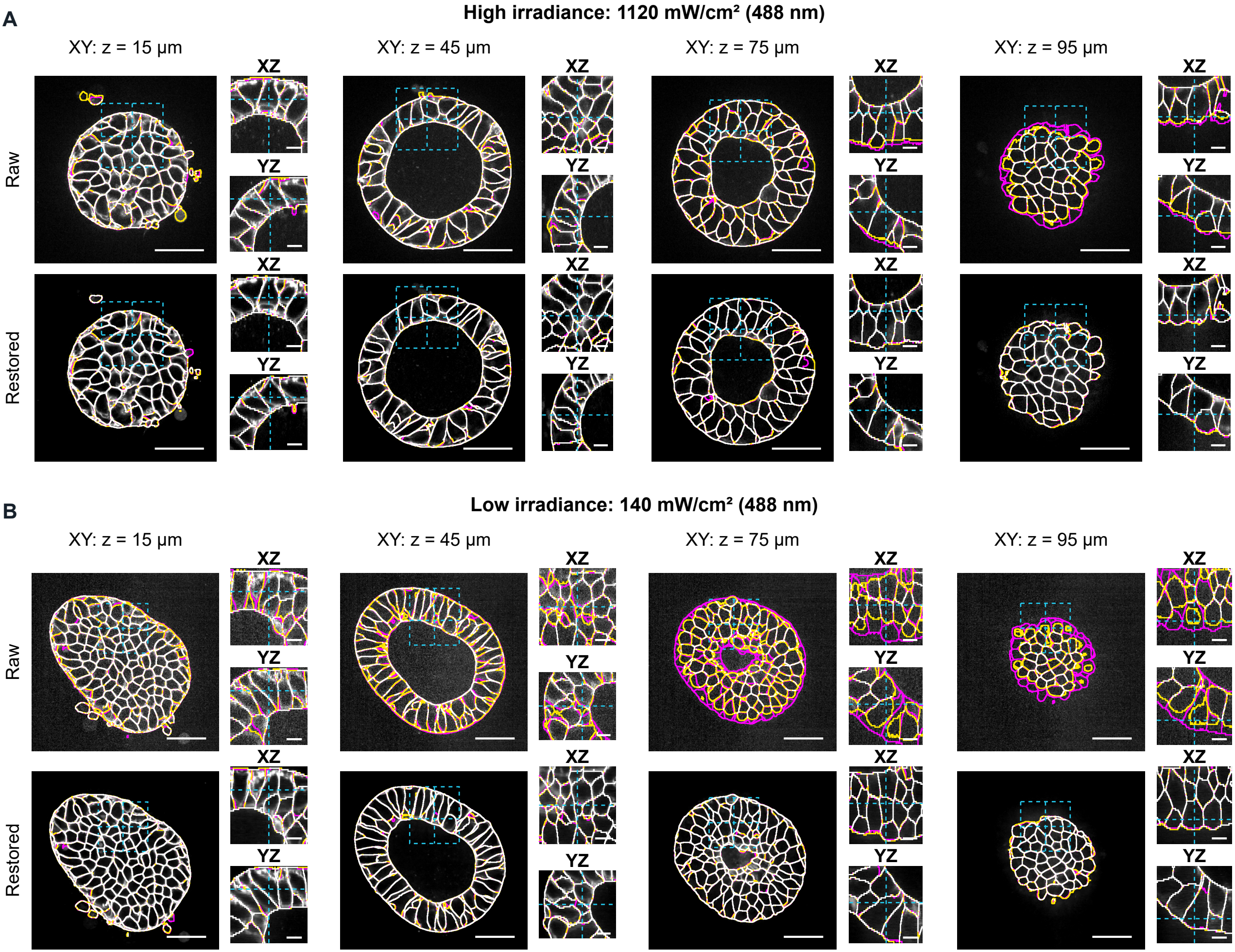


Magenta: restored cpdino reference; yellow: CPSAM; white: coincidence.

CP −6; bars: XY 40 µm, XZ/YZ 10 µm.

### Fine-tuned CPSAM v2: raw and restored inputs; CP −6

Same model in both rows; fixed restored cpdino reference

#### A High irradiance: 1120 mW/cm$^2$ (488 nm)

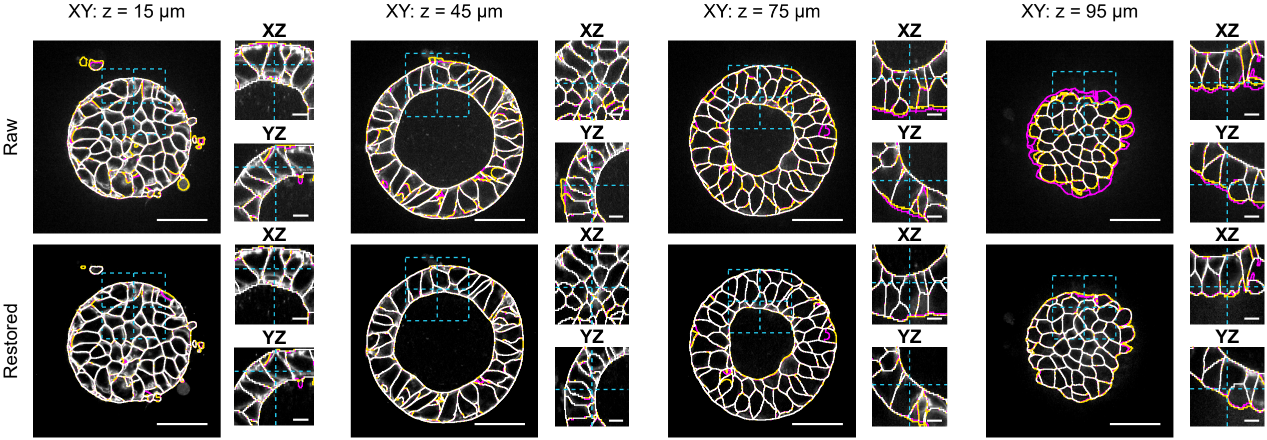


#### B Low irradiance: 140 mW/cm$^2$ (488 nm)

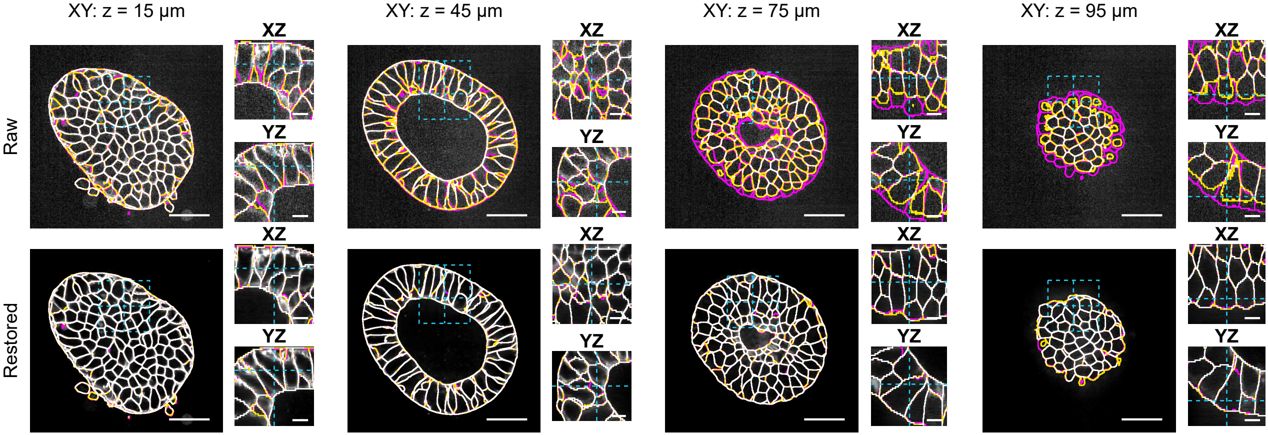


Magenta: restored cpdino reference; yellow: CPSAM v2; white: coincidence.

CP −6; bars: XY 40 µm, XZ/YZ 10 µm.

### Fine-tuned cpdino: raw and restored inputs; CP −6

Raw: cpdino(raw) vs cpdino(restored); restored: identical reference masks

#### A High irradiance: 1120 $mW/cm^2$ (488 nm)

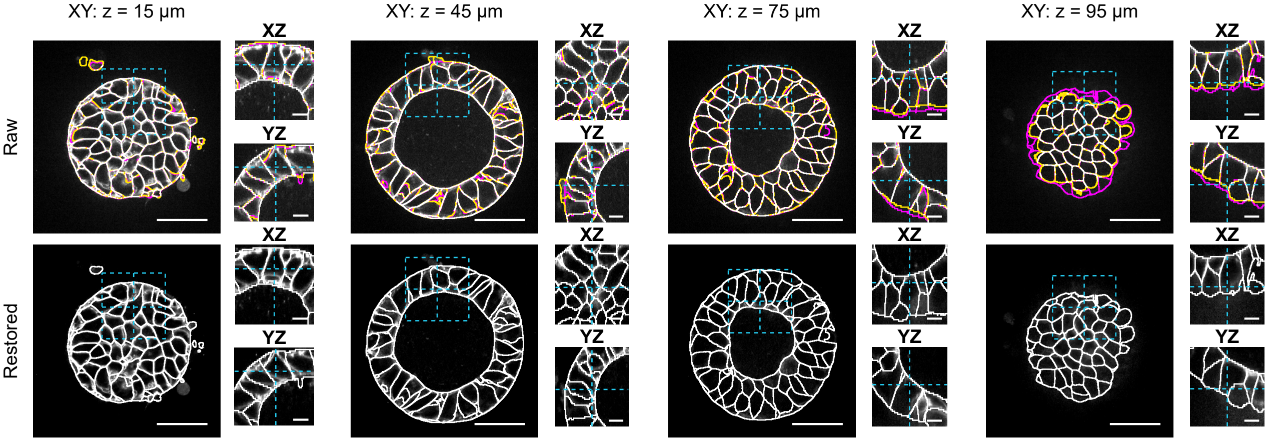


#### B Low irradiance: 140 $mW/cm^2$ (488 nm)

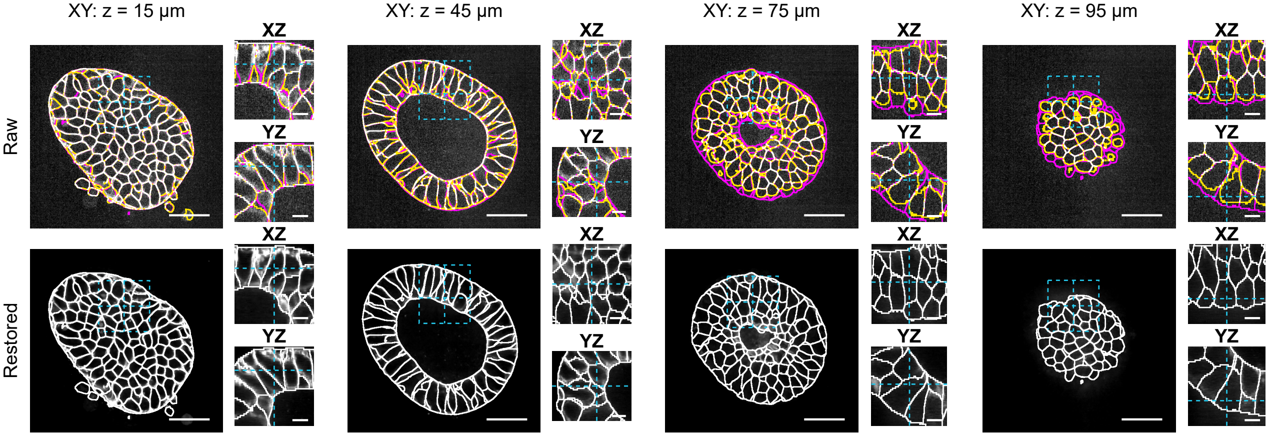


Magenta: restored cpdino reference; yellow: cpdino; white: coincidence.

Restored row compares the reference to itself. CP −6; bars: XY 40 µm, XZ/YZ 10 µm.

### Fine-tuned cpdino-ViT-B: raw and restored inputs; CP −6

Same model in both rows; fixed restored cpdino reference

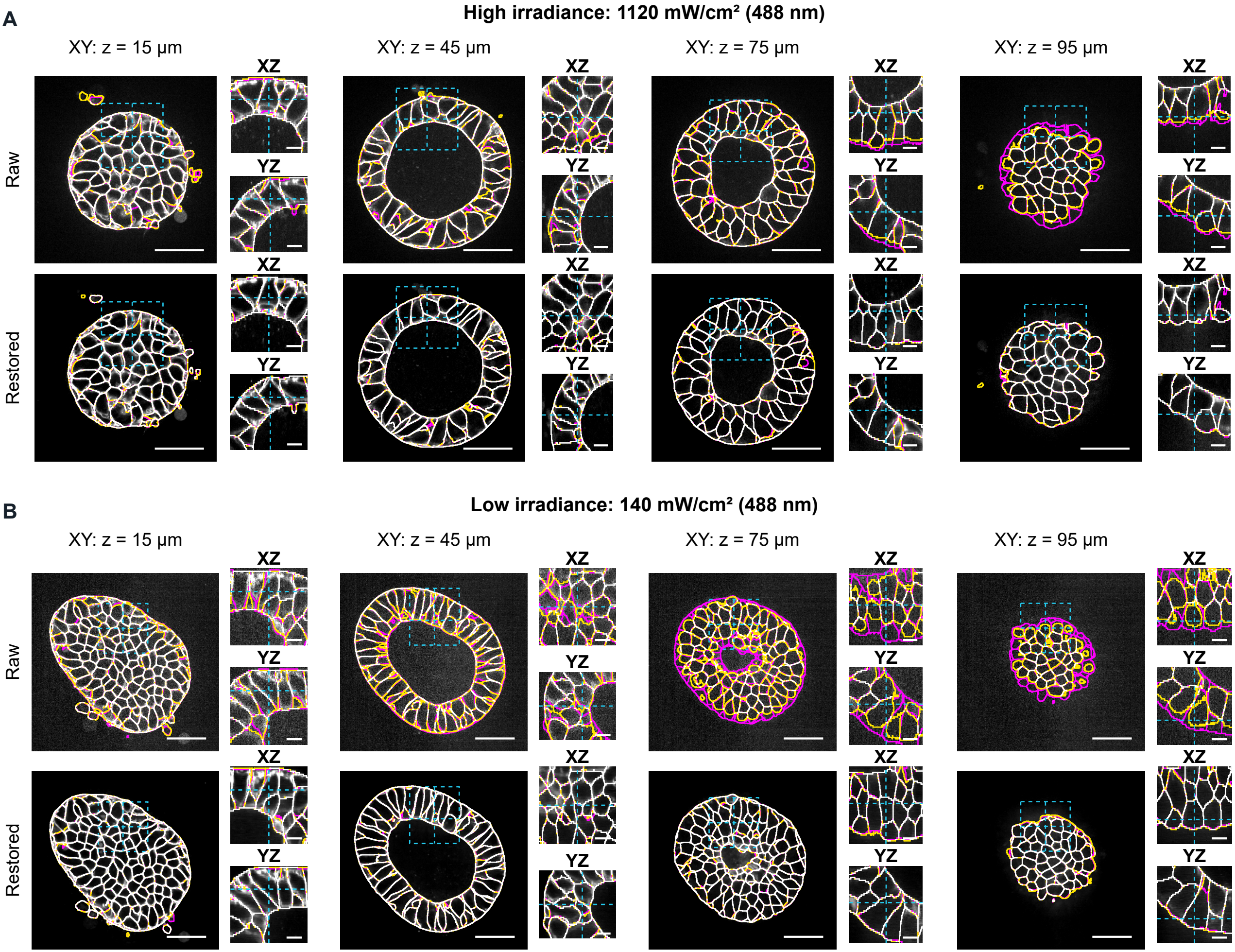


Magenta: restored cpdino reference; yellow: cpdino-ViT-B; white: coincidence.

CP −6; bars: XY 40 µm, XZ/YZ 10 µm.
