## Supplementary material for "Image denoising is critical for 3D cell segmentation and quantitative lineage analysis": Figure S5

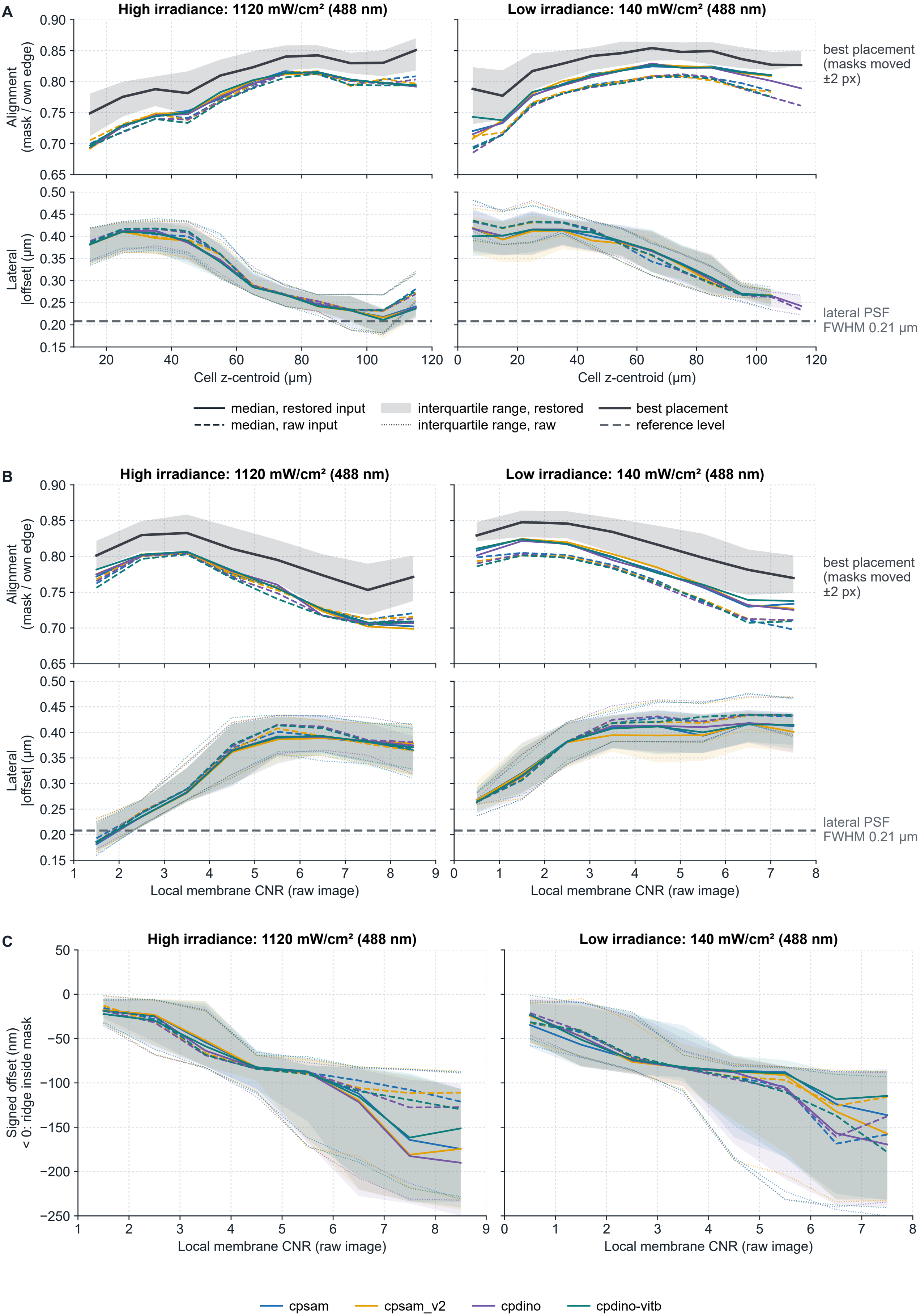

A
High irradiance: 1120 mW/cm² (488 nm)
Low irradiance: 140 mW/cm² (488 nm)
Alignment (mask / own edge)
0.90
0.85
0.80
0.75
0.70
0.65
best placement (masks moved ±2 px)
Lateral |offset| (µm)
0.50
0.45
0.40
0.35
0.30
0.25
0.20
0.15
lateral PSF FWHM 0.21 µm
20 40 60 80 100 120
0 20 40 60 80 100 120
Cell z-centroid (µm)
Cell z-centroid (µm)
median, restored input
median, raw input
interquartile range, restored
interquartile range, raw
best placement
reference level
B
High irradiance: 1120 mW/cm² (488 nm)
Low irradiance: 140 mW/cm² (488 nm)
Alignment (mask / own edge)
0.90
0.85
0.80
0.75
0.70
0.65
best placement (masks moved ±2 px)
Lateral |offset| (µm)
0.50
0.45
0.40
0.35
0.30
0.25
0.20
0.15
lateral PSF FWHM 0.21 µm
1 2 3 4 5 6 7 8 9
0 1 2 3 4 5 6 7 8
Local membrane CNR (raw image)
Local membrane CNR (raw image)
C
High irradiance: 1120 mW/cm² (488 nm)
Low irradiance: 140 mW/cm² (488 nm)
Signed offset (nm) < 0: ridge inside mask
50
0
−50
−100
−150
−200
−250
1 2 3 4 5 6 7 8 9
0 1 2 3 4 5 6 7 8
Local membrane CNR (raw image)
Local membrane CNR (raw image)
cpsam
cpsam_v2
cpdino
cpdino-vitb

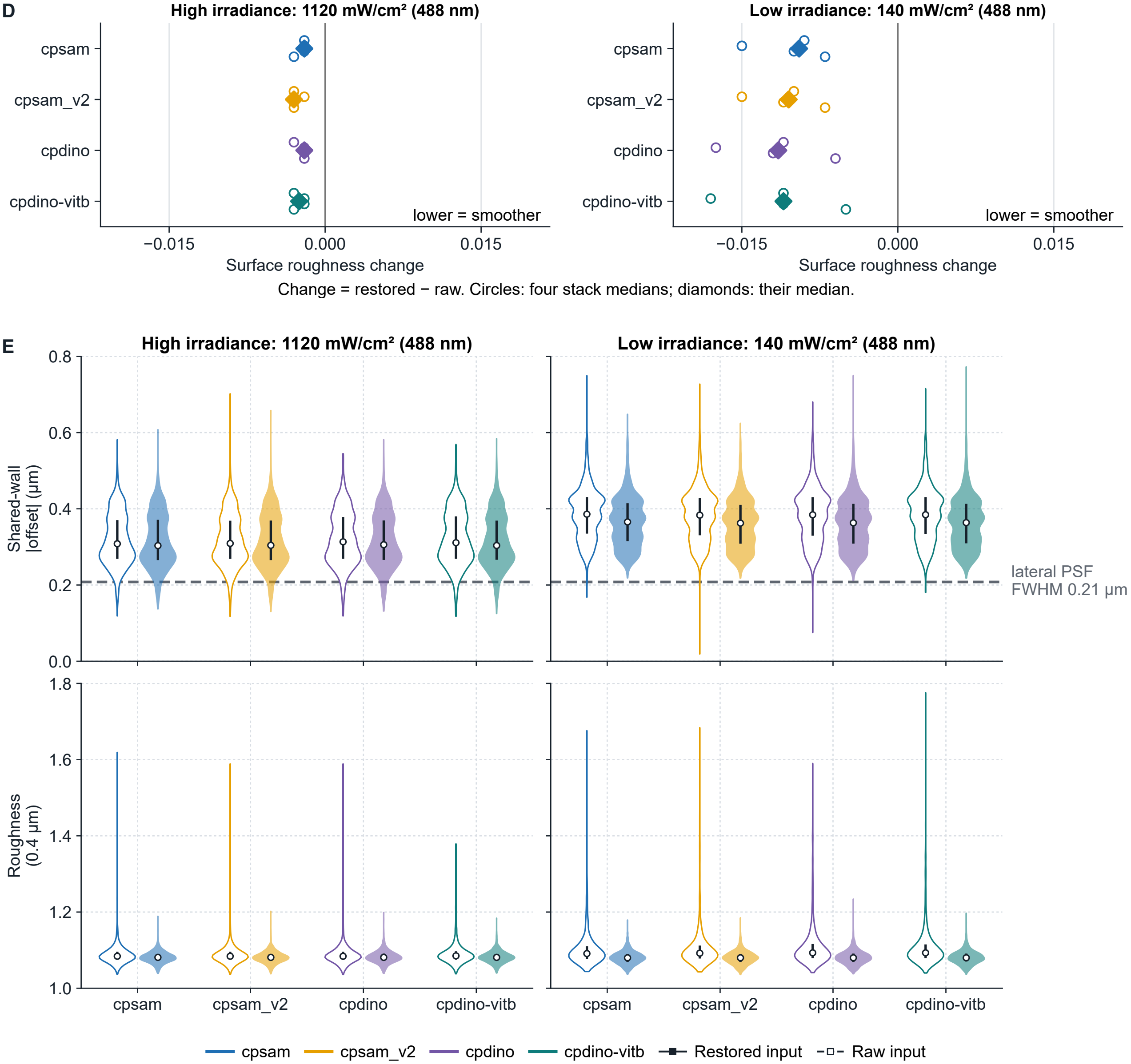

D
High irradiance: 1120 mW/cm² (488 nm)
cpsam
cpsam_v2
cpdino
cpdino-vitb
lower = smoother
−0.015
0.000
0.015
Surface roughness change
Low irradiance: 140 mW/cm² (488 nm)
cpsam
cpsam_v2
cpdino
cpdino-vitb
lower = smoother
−0.015
0.000
0.015
Surface roughness change
Change = restored − raw. Circles: four stack medians; diamonds: their median.
E
High irradiance: 1120 mW/cm² (488 nm)
Low irradiance: 140 mW/cm² (488 nm)
Shared-wall |offset| (µm)
0.8
0.6
0.4
0.2
0.0
lateral PSF FWHM 0.21 µm
Roughness (0.4 µm)
1.8
1.6
1.4
1.2
1.0
cpsam
cpsam_v2
cpdino
cpdino-vitb
cpsam
cpsam_v2
cpdino
cpdino-vitb
cpsam
cpsam_v2
cpdino
cpdino-vitb
Restored input
Raw input

**F**

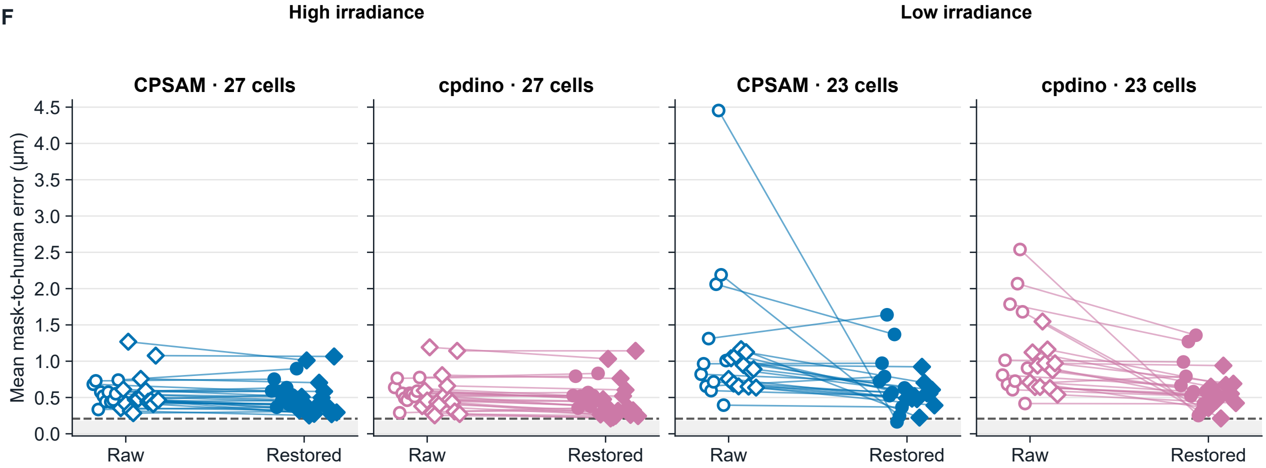


Each line: one cell. Dashed gray: theoretical XY PSF FWHM (0.208 μm).

**G**

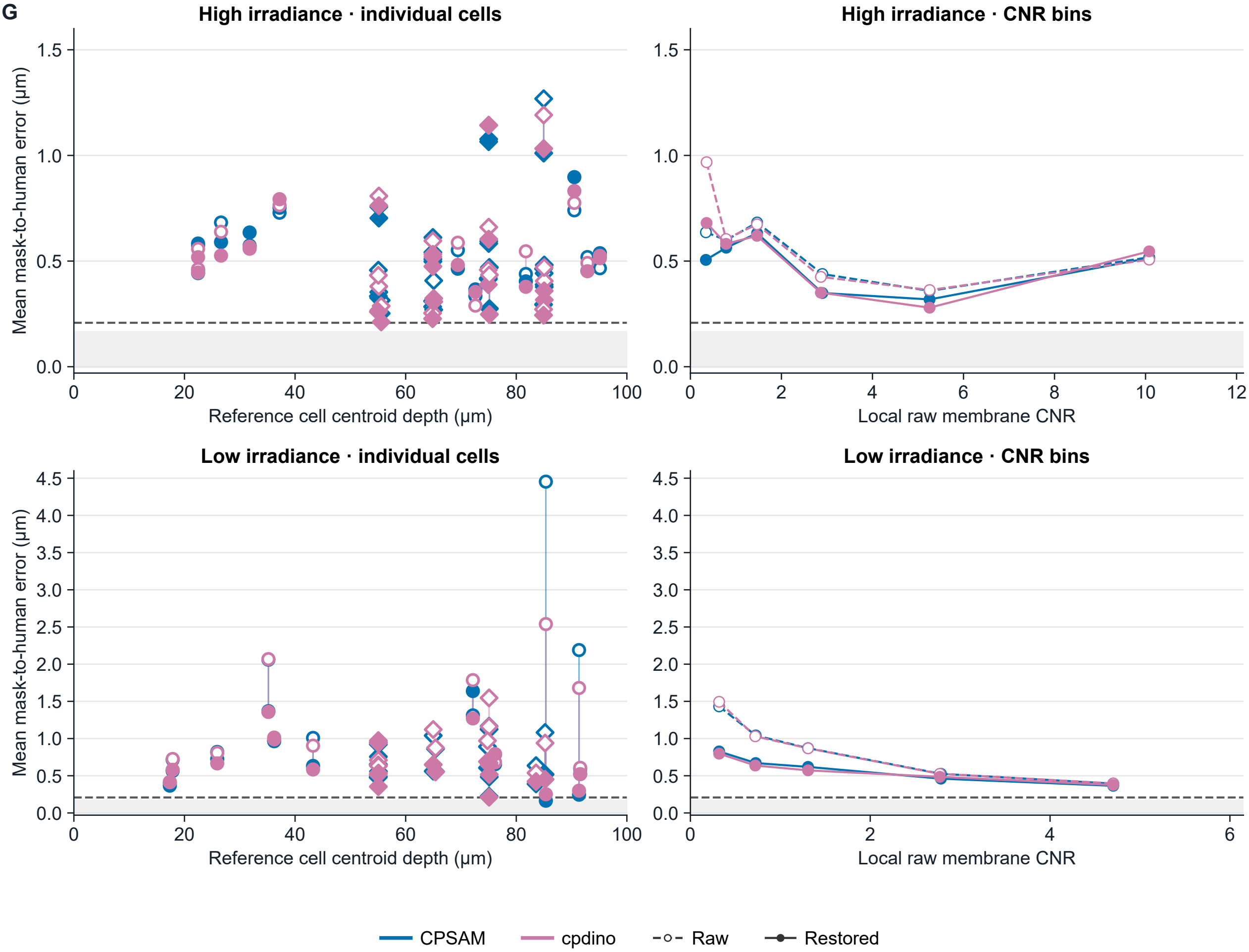


CNR bins: cell means, then equal stack means; connected points are not fitted trends.

50 cell planes shown · 1 fragmented cell reported separately · 8 stacks · Diamonds: second annotation round.

Unresolved: 2 ambiguous, 1 invisible, 127 not marked. Missing/multiple mask exits stay in coverage tables.

Gray band: <1 native XY pixel (~0.162 μm). Subpixel disagreement is not optical resolution.

CNR uses raw membrane-band contrast at human points; invalid CNR bands remain in depth plots.

1,214 human-marked edges from development examples; not a held-out test of the masks or of the automated ridge measure.
