## Supplementary material for "Image denoising is critical for 3D cell segmentation and quantitative lineage analysis": Figure S6

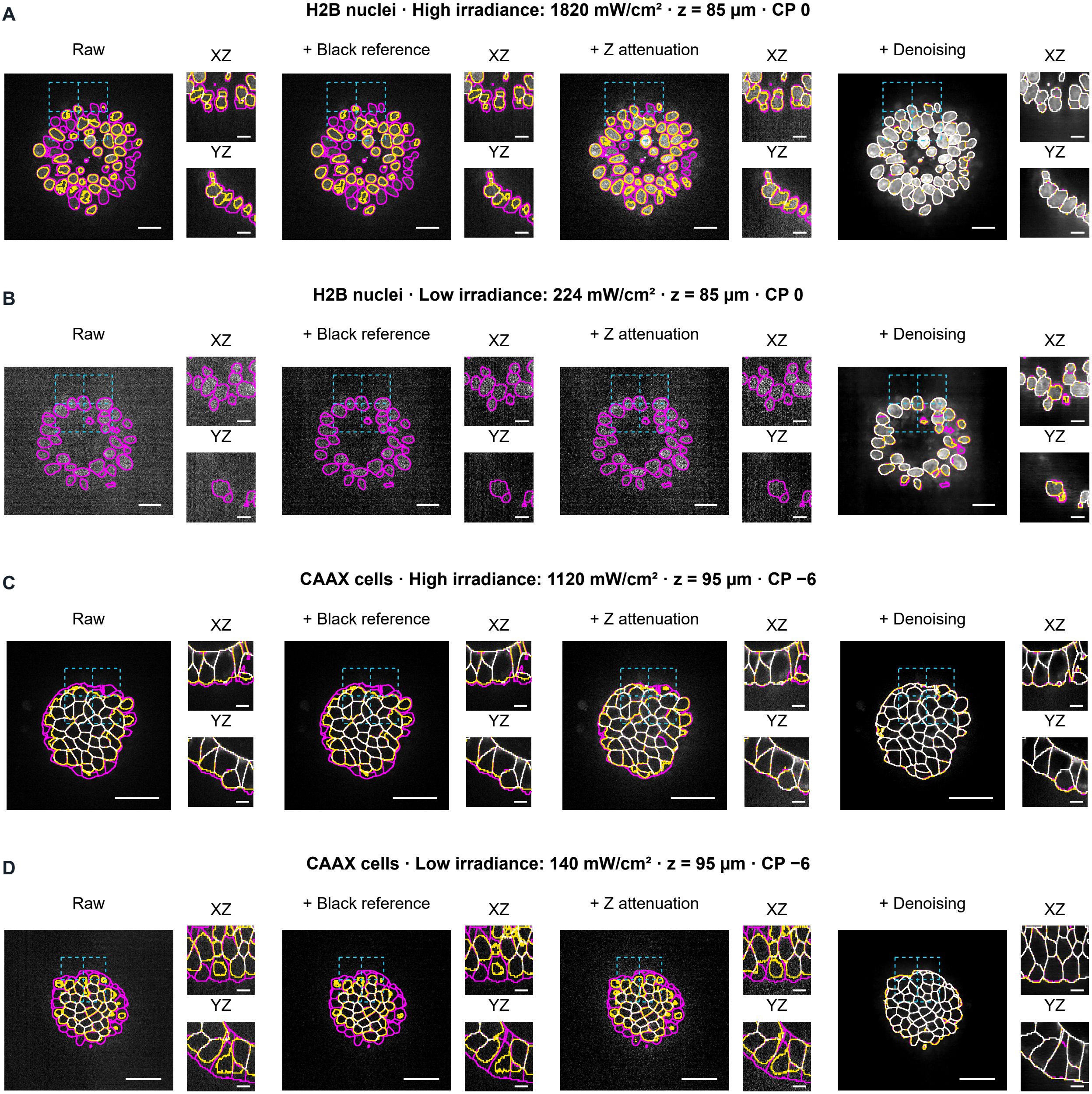



Magenta: restored fine-tuned cpdino; yellow: fine-tuned CPSAM at shown input. CP 0 nuclei / −6 cells.
White: coincidence; cyan: section guides. Bars: XY H2B 20 / CAAX 40 µm; XZ/YZ 10 µm.
