## Supplementary material for "Image denoising is critical for 3D cell segmentation and quantitative lineage analysis": Figure S7

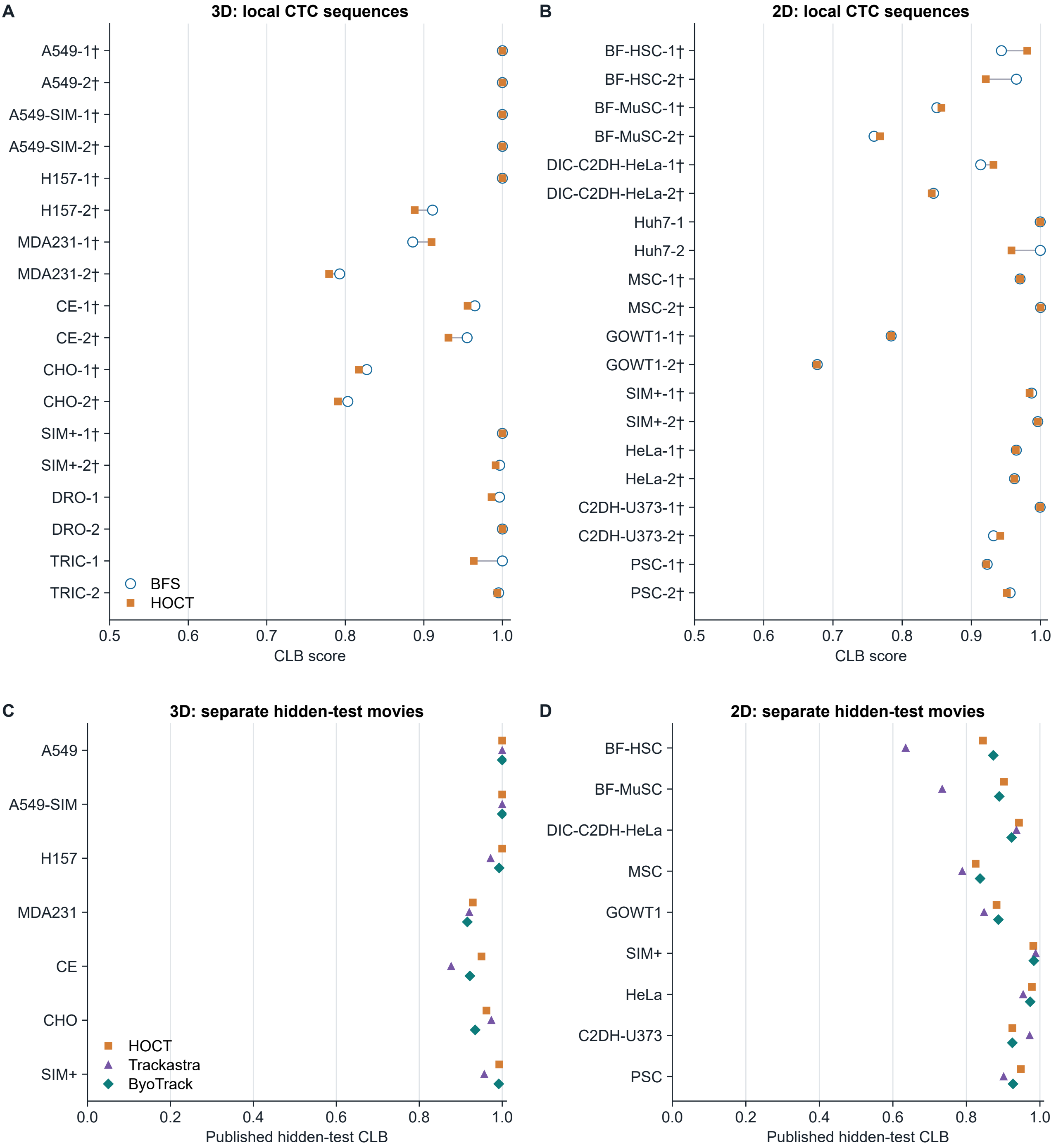


**E**

| | **All 38 sequences** | | | **18 three-dimensional** | | | **20 two-dimensional** | | |
|---|---|---|---|---|---|---|---|---|---|
| **Metric** | **n** | **BFS** | **HOCT** | **n** | **BFS** | **HOCT** | **n** | **BFS** | **HOCT** |
| CLB | 38 | **0.9357** | 0.9320 | 18 | **0.9516** | 0.9448 | 20 | **0.9214** | 0.9205 |
| LNK | 38 | **0.9859** | 0.9858 | 18 | **0.9890** | 0.9880 | 20 | 0.9831 | **0.9838** |
| BIO | 38 | **0.8855** | 0.8782 | 18 | **0.9142** | 0.9016 | 20 | **0.8597** | 0.8572 |
| CT | 38 | **0.8519** | 0.8393 | 18 | **0.9382** | 0.9116 | 20 | **0.7742** | **0.7742** |
| TF | 38 | 0.9680 | **0.9681** | 18 | **0.9905** | 0.9898 | 20 | 0.9478 | **0.9487** |
| BC(0) | 25 | **0.7527** | 0.7430 | 9 | **0.6507** | 0.6334 | 16 | **0.8101** | 0.8046 |
| CCA | 14 | **0.9298** | 0.9173 | 4 | **0.9851** | 0.9661 | 10 | **0.9077** | 0.8977 |
| TRA | 38 | **0.9931** | **0.9931** | 18 | **0.9964** | 0.9963 | 20 | **0.9902** | **0.9902** |
| DET | 38 | **0.9942** | **0.9942** | 18 | **0.9974** | **0.9974** | 20 | **0.9912** | **0.9912** |

Local BFS code: 1f79d49aa; HOCT uses the same detections. † HOCT training dataset.

A/B/E: public training sequences used in development. C/D: different hidden-test movies; no BFS submission.

E: paired means, undefined pairs omitted; n varies by metric. Bold: higher displayed mean (four decimals).
