## Supplementary material for "Image denoising is critical for 3D cell segmentation and quantitative lineage analysis": Figure S8

### Tracking scaling: matched crop/tile ladders

Snapshot: 5 October 2026 · linear axes · one inference/tracking job per GPU

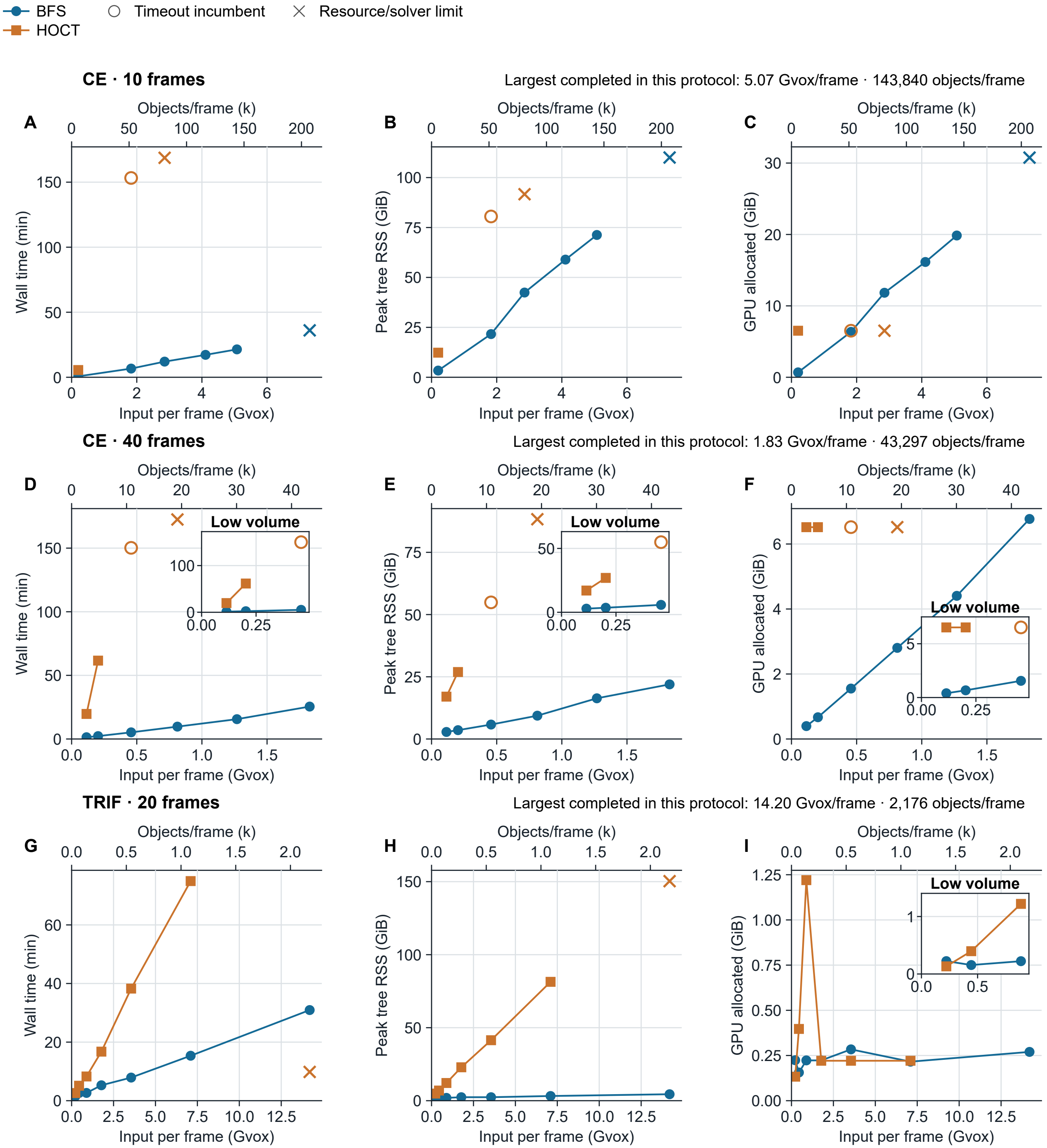



Filled: completed. Open: timeout incumbent. Crosses: resource/solver limit.
Lines join completed runs; limit times are attempt durations. HOCT uses SCIP.
Gvox = $10^9$ voxels; GiB = $1024^3$ bytes. Insets: same units, low-volume detail.
Top axes: input objects/frame (k = 1,000), mapped from observed count/volume pairs.

### Out-of-core tracking: measured CPU volume scaling

Masks only · four CPU threads · five frames · 2,400–2,464 objects/frame

Repeated voxels increase image size while preserving the physical objects.

**J**

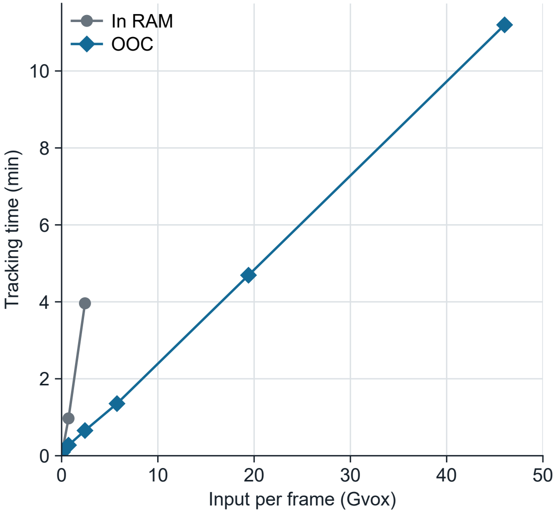


**K**

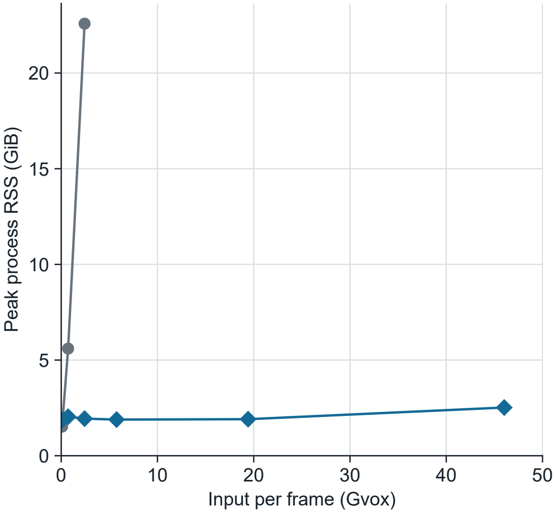


#### L Larger object-count demonstrations (three frames each)

| Linking | Gvox/frame | Objects/frame (maximum) | Tracking (min) | Peak RSS (GiB) | Track IDs |
| --- | --- | --- | --- | --- | --- |
| CPU, 4 threads | 155.3 | 155,648 | 29.3 | 3.77 | 157,696 |
| GPU linking | 1,001.1 | 1,003,200 | 240.4 | 43.37 | 1,016,400 |

Completed measurements, not an established maximum. Both rows average 308 tracks and 8 parent links per tile, as the tile tracked alone.

Tracking excludes CTC export (23.9 and 135.6 min). The GPU row scanned slabs within a 16 GiB budget and peaked at 1.9 GiB of device memory.

Gvox = $10^9$ voxels; GiB = $1024^3$ bytes. Code versions and per-tile links are in the source tables.

### GPU tracking: 50,000 to 1,000,000 objects per frame

Synthetic nuclei, radius 3.5 µm, 0.70–0.79% dividing per frame (4.5% attempted) · ten frames · one GPU under a 90% allocator cap

Open marker: control of 125,000 nuclei of twice the radius in the same volume as the 1,000,000 point.

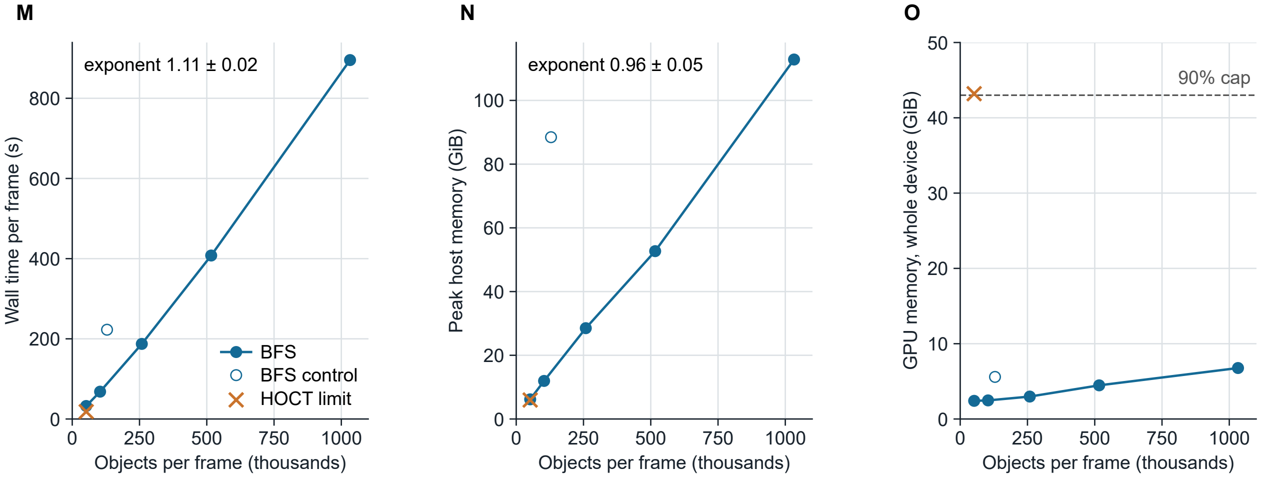



#### P Exact CTC scores against the generator ground truth

| Tracker | Objects/frame (maximum) | Gvox/frame | s/frame | Host (GiB) | GPU (GiB) | TRA | LNK | BIO(0) | OP_CLB(0) |
|---|---|---|---|---|---|---|---|---|---|
| BFS | 53,656 | 0.21 | 32 | 6.2 | 2.41 | 1.0000 | 0.9999 | 0.950 | 0.975 |
| BFS | 106,929 | 0.43 | 68 | 11.9 | 2.47 | 1.0000 | 0.9998 | 0.934 | 0.967 |
| BFS | 266,985 | 1.07 | 187 | 28.5 | 2.98 | 1.0000 | 0.9999 | 0.949 | 0.975 |
| BFS | 532,506 | 2.14 | 408 | 52.7 | 4.47 | 1.0000 | 0.9999 | 0.943 | 0.971 |
| BFS | 1,064,500 | 4.27 | 895 | 112.8 | 6.77 | 1.0000 | 0.9999 | 0.946 | 0.973 |
| BFS control | 133,564 | 4.27 | 223 | 88.5 | 5.59 | 1.0000 | 0.9999 | 0.945 | 0.972 |
| HOCT | 53,656 | 0.21 | limit | 6.0 | 43.2 | – | – | – | – |

HOCT at 50,000 objects/frame requested 13.05 GiB with 30.55 GiB allocated against the 43.0 GiB cap; without the cap it exhausted the 47.8 GiB device.

Exponents fit the five BFS points ($R^2$ 0.9997 time, 0.996 host); BFS's own GPU allocation, not plotted, gives 0.32 ± 0.35, unresolved.

In-memory GPU path on BFS2 2f8bea617; wall time includes the CTC export. Scores are py-ctcmetrics on exact generator counts (Table S4).
