## Supplementary material for "Image denoising is critical for 3D cell segmentation and quantitative lineage analysis": Figure S9

### Segmentation scaling: tiled inputs and exact optimizations

Snapshot: 29 October 2026 · linear axes · one inference/tracking job per GPU

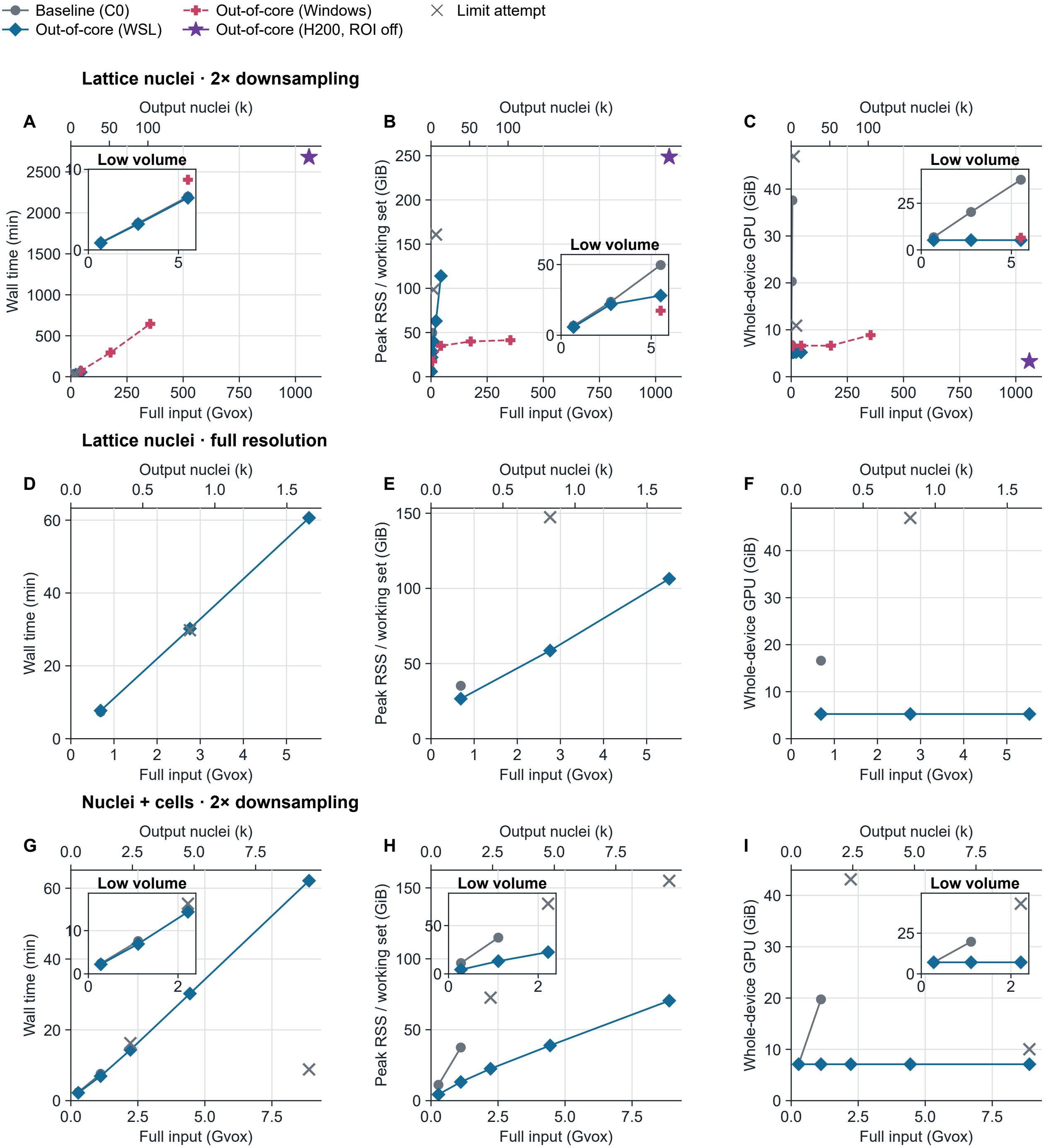


Filled: completed within protocol. Crosses: limit attempt, including CPU fallback/spill.
Windows: dashed pink series, separately measured; earlier unverified runs excluded.
Star: one H200 (Beaker) teravoxel run with ROI off; its nuclear count differs in kind.
Memory: WSL tree RSS / Windows working set / H200 RSS with mapped scratch. Gvox = $10^9$ voxels.
Top axes: output nuclei (k = 1,000). Insets: low-volume detail, same units.
