## Supplementary material for "Image denoising is critical for 3D cell segmentation and quantitative lineage analysis": Figure S10

**A**

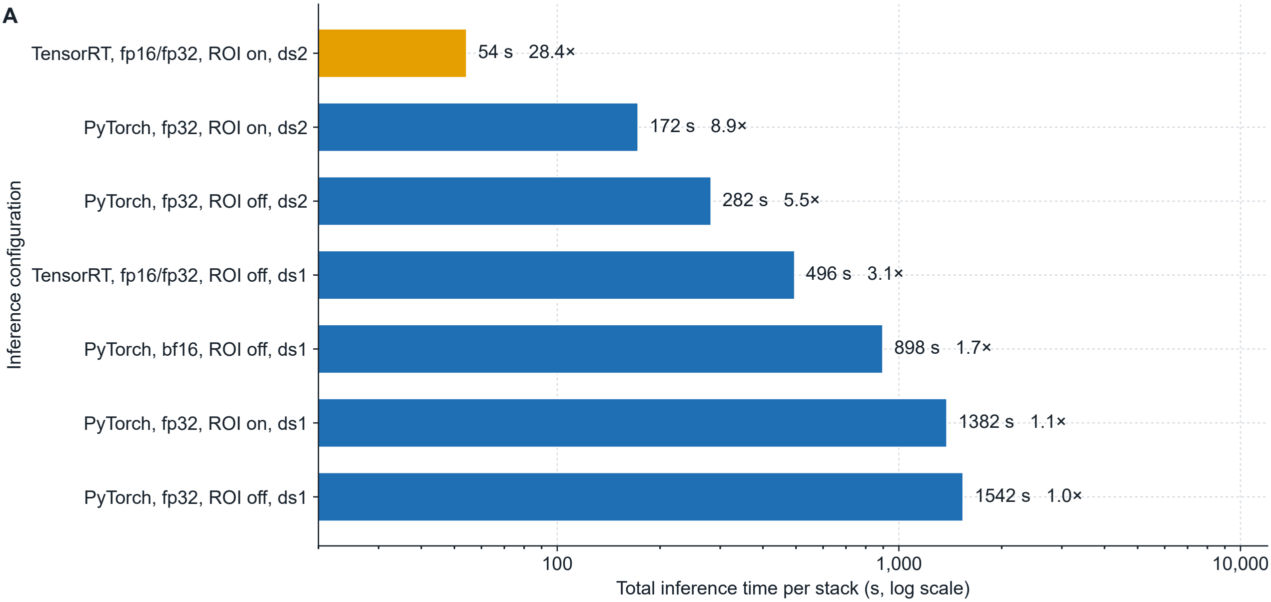


**B**

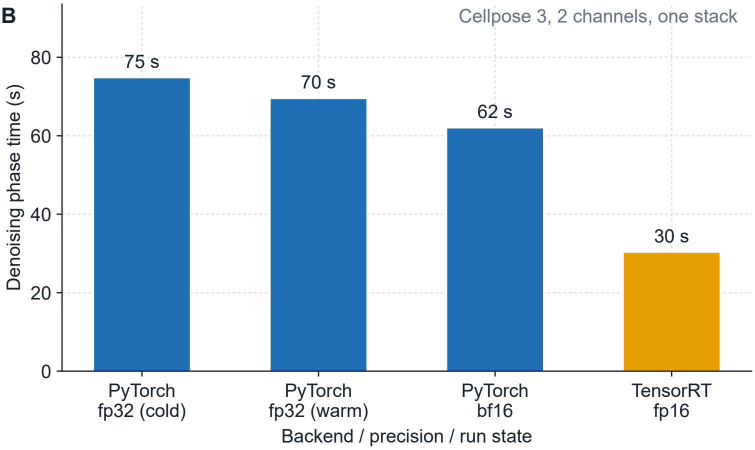


**C**

**Denoising**

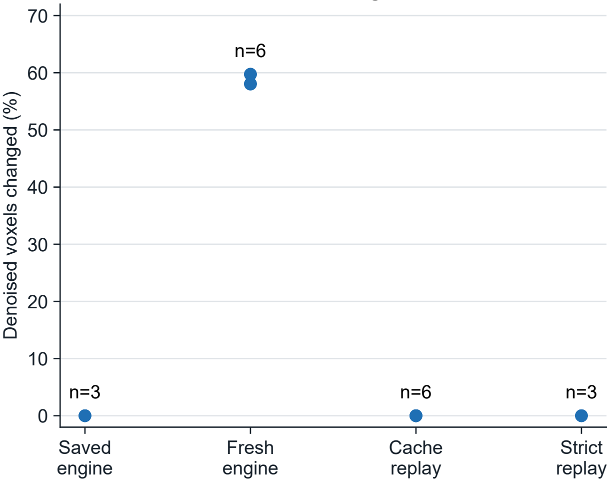


**CPSAM label voxels changed**

| Rebuild | T1 | T2 | T3 |
| --- | --- | --- | --- |
| Fresh engine | 1 | 1 | 3 |
| Cache replay | 0 | 0 | 0 |
| Strict replay | 0 | 0 | 0 |

Three frames; repeated builds. These checks compare TensorRT outputs, not PyTorch.
