## Supplementary material for "Image denoising is critical for 3D cell segmentation and quantitative lineage analysis": Figure S11

**A**

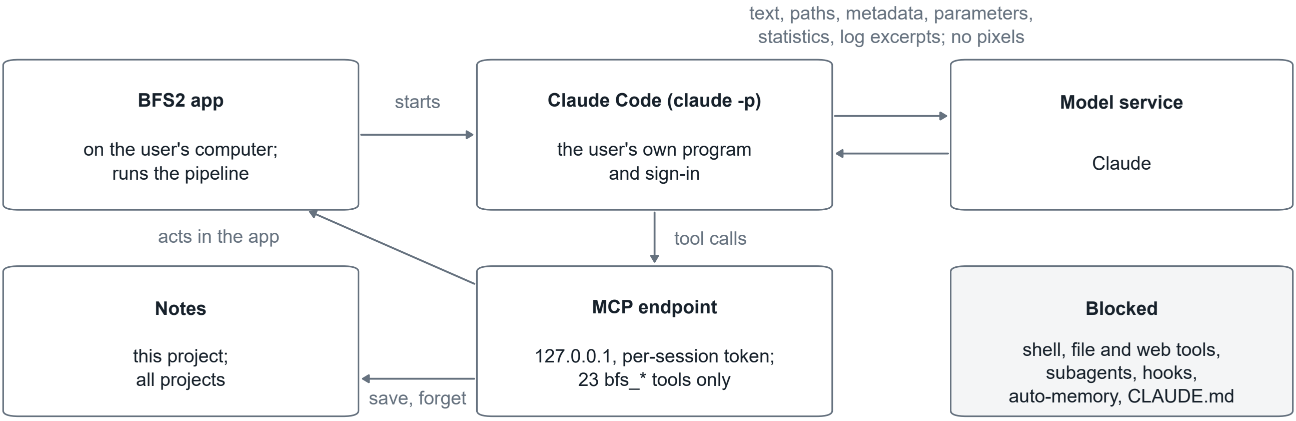



**B**

My images are a lattice light-sheet time series of H2B-labelled hiPSC nuclei in /mnt/f/Lattice_20260626_AICS61_H2B_2.34_3.13/stitched_with_metadata (one OME-TIFF per timepoint, T100 to T299). Make a project for them in /mnt/f/seg_boundary_alignment_score/s11_capture/rec/AICS61_H2B_lattice and tell me what the metadata says. Don't run anything yet.

I've made the project and read the metadata. Nothing has been run.

**Project folder:** `/mnt/f/seg_boundary_alignment_score/s11_capture/rec/AICS61_H2B_lattice`, the folder you named. BFS2 created it fresh with default settings, and your BFS2 tab will open it on its next refresh.

**What the metadata says** (from reading the folder):

- **Files:** 200 OME-TIFFs (`stitched_TP100_stitched.ome.tif` onward), read as 200 timepoints in one scene (`Scene_0`).
- **Channels:** 2. Channel 0 is `TL` (transmitted light) and channel 1 is `EGFP`.
- **Stack size (Z × Y × X):** 951 × 1400 × 1426 voxels.
- **Voxel size:** 0.14499219272808386 µm in X, Y and Z. That makes it isotropic: anisotropy ratio 1.

Steps (11)

Claude Code started.

Tool: ToolSearch(query=select:mcp__bfs__bfs_status,mcp__bfs__bfs_inspect_data,mcp__bfs__bfs_set_project..., max_results=8)

Tool: bfs_status()

Tool: bfs_inspect_data(path=/mnt/f/Lattice_20260626_AICS61_H2B_2.34_3.13/stitched_with_metadata)

Tool: bfs_set_project(project_root=/mnt/f/seg_boundary_alignment_score/s11_capture/rec/AICS61_H2B_lattice, data_path=/mnt/f/Lattice_20260626_AICS61_H2B_2.34_3.13/stitched_with_metadata)

**C**

**Claude changed 16 setting(s) on this page.** The widgets below show the new values.

| Undo | Setting | Before | Now | Why | Evidence |
| --- | --- | --- | --- | --- | --- |
| ☐ | track_output_format | csv | parquet | Lattice light-sheet data (the acquisiti[illegible] | derived by BFS2 from the i[illegible] |
| ☐ | track_max_gap_frac | 1.0 | 0.2 | Lattice light-sheet data (the acquisiti[illegible] | derived by BFS2 from the i[illegible] |
| ☐ | track_min_length | 1 | 3 | Lattice light-sheet data (the acquisiti[illegible] | derived by BFS2 from the i[illegible] |
| ☐ | track_merge_continuations | False | True | Lattice light-sheet data (the acquisiti[illegible] | derived by BFS2 from the i[illegible] |
| ☐ | track_size_weight | 0.3 | 0.5 | Lattice light-sheet data (the acquisiti[illegible] | derived by BFS2 from the i[illegible] |
| ☐ | track_dist_weight_in_cost | 0.10 | 0.03 | Lattice light-sheet data (the acquisiti[illegible] | derived by BFS2 from the i[illegible] |
| ☐ | track_min_overlap_fraction | 0.03 | 0.05 | Lattice light-sheet data (the acquisiti[illegible] | derived by BFS2 from the i[illegible] |
| ☑ | track_max_z_step | 5.0 | 10.0 | Lattice light-sheet data (the acquisiti[illegible] | derived by BFS2 from the i[illegible] |
| ☐ | track_max_jump_factor | 1.5 | 1.8 | Lattice light-sheet data (the acquisiti[illegible] | derived by BFS2 from the i[illegible] |
| ☐ | track_merge_split | false | true | Lattice light-sheet data (the acquisiti[illegible] | derived by BFS2 from the i[illegible] |
| ☐ | [illegible] | [illegible] | [illegible] | [illegible] | [illegible] |

Undo 1 selected

✓ Keep, hide these

Search Radius (µm)

9.50 − +

**D**

I imported the parameters file from my February lattice project folder and pointed the input at the first timepoint file. Can the pipeline run like this? First list what blocks it, then apply the fixes BFS2 can work out itself, and tell me what is left for me to decide.

Yes, it can start now: BFS2's start check says ready=true. But several values imported from February don't fit this data, and those checks don't catch them. A run like this would probably segment the wrong channel.

**What blocked it, and what BFS2 fixed**

- **The only hard blocker:** `raw` pointed at the single file `stitched_TP100_stitched.ome.tif`. BFS2 reads TIFFs as a whole folder and names outputs after it, so the later stages wouldn't have found that file's outputs. BFS2 set `raw` back to the `stitched_with_metadata` folder (applied).

**What's left for you to decide** (I haven't changed any of these)

1. **Nuclei channel:** the February file sets nuclei = channel 0 and cytoplasm = channel 1. In this data channel 0 is `TL` and channel 1 is `EGFP` (your H2B). I recommend nuclei = 1 and leaving cytoplasm blank, since there is no cytoplasm label.
2. **Voxel size:** the February values are XY 0.1625 µm and Z 0.5 µm, with `seg_anisotropy_override` = true keeping the ratio at 3.08. This file reports 0.14499219272808386 µm on all three axes, ratio 1, and the check flags the mismatch as a warning. I recommend using the file's values and turning the override off. Keep February's only if you know this file's metadata is wrong.

**E**

Yes to 1 to 5. This dataset has no fiducial beads. One correction that holds for every project, not just this one: when the image metadata records the frame interval, convert it to minutes and fill in minutes per frame yourself instead of asking me. Save that for all projects.

Answered Opus 5.5 (opus), high effort, drive the app, 129 s, 10 turns, USD 0.53 reported cost

Saved to memory (all projects): When the image metadata records a frame interval, convert it to minutes and fill in frame_interval_min (Load Data) without asking the user.

### Notes Claude keeps (2)

Claude reads these with every message, so you do not re-explain things in a new session. It saves one when you correct it, answer its question or explain how you work, and each reply shows what it saved; add or delete them here. This project's notes: /mnt/f/seg_boundary_alignment_score/s11_capture/rec/AICS61_H2B_lattice_T100-T119/.bfs_assistant/notes.jsonl; notes for all projects: /mnt/f/seg_boundary_alignment_score/s11_capture/rec/memory/assistant_notes.jsonl.

| Id | Note | Applies to | Saved |
| --- | --- | --- | --- |
| 1c7c6def | This project is a quick test on timepoints T100 to T119 of the AICS61 [illegible] | project | 2026-10-27T16:[illegible] |
| 6603ea15 | When the image metadata records a frame interval, convert it to minu[illegible] | all projects | 2026-10-27T16:[illegible] |

This project is a quick test on part of the same lattice series: /mnt/f/Lattice_20260626_AICS61_H2B_2.34_3.13/stitched_with_metadata, timepoints T100 to T119 only. Set it up and tell me what you set. Don't run anything yet.

- **Frame interval:** 5.158120742881072 min, converted from the metadata's 309487.2445728643 ms as your saved note asks.
