## Supplementary material for "Image denoising is critical for 3D cell segmentation and quantitative lineage analysis": Figure S12

**A** Control rail, main chart and summary cards: nuclear volume of every track

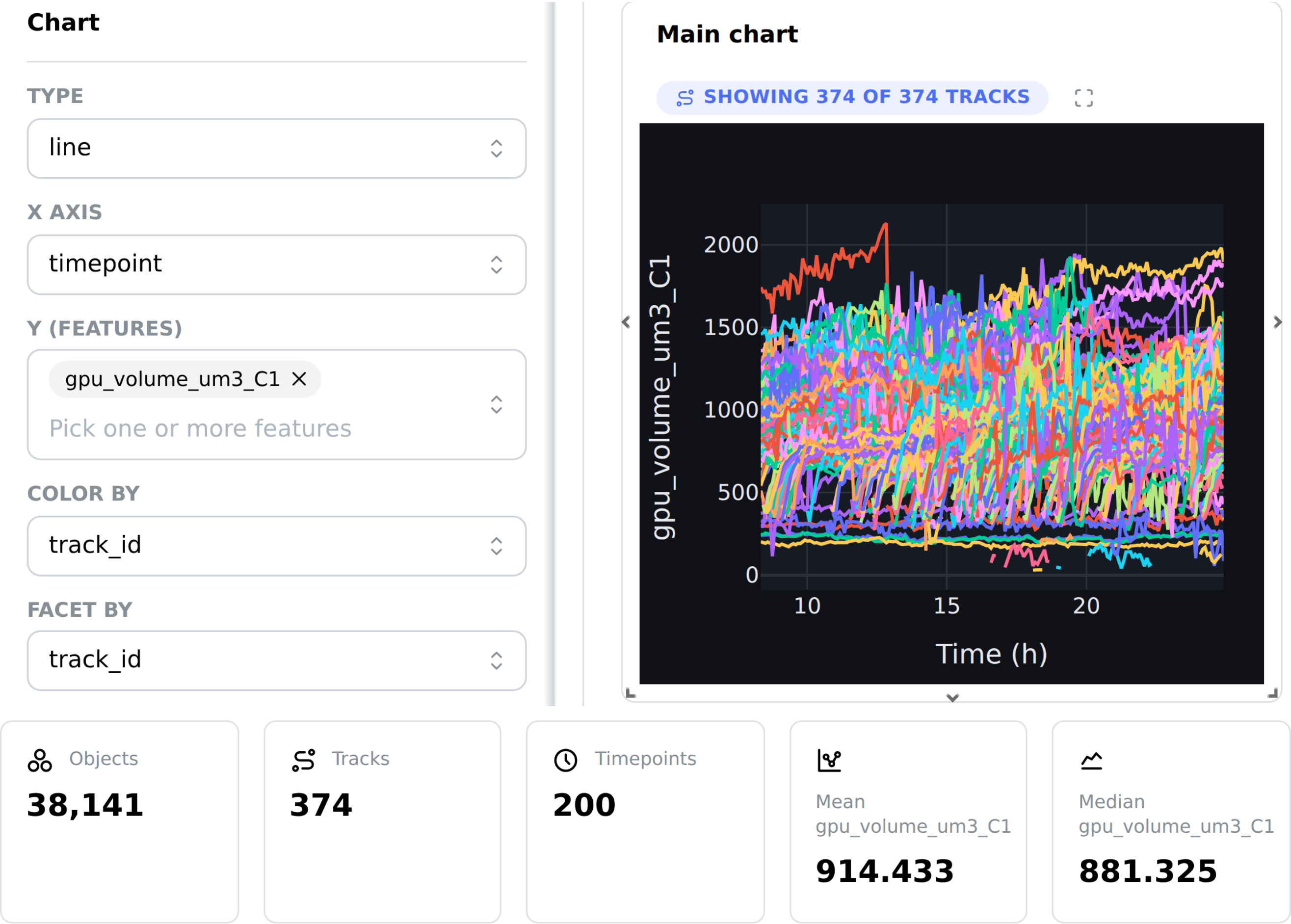


**B** Lineage panel: track 147 clicked

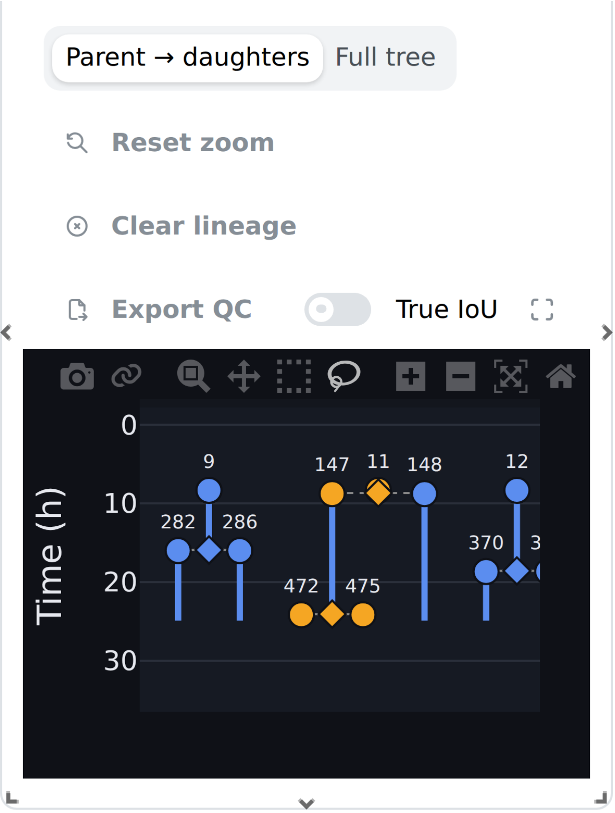


**C** Main chart: the cell, its mother and its daughters

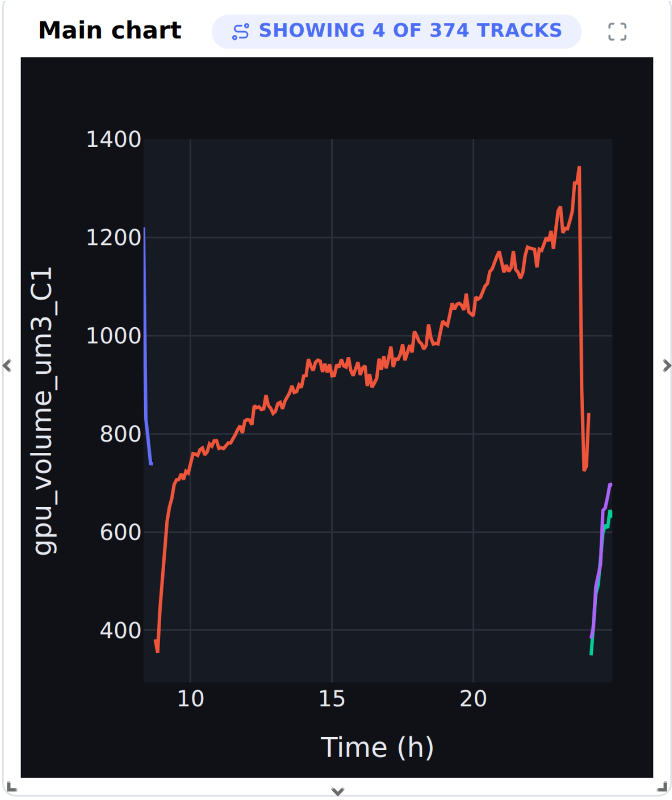

**D** Main chart, maximized: linear fit to a box selection

**Main chart**

SHOWING 4 OF 374 TRACKS

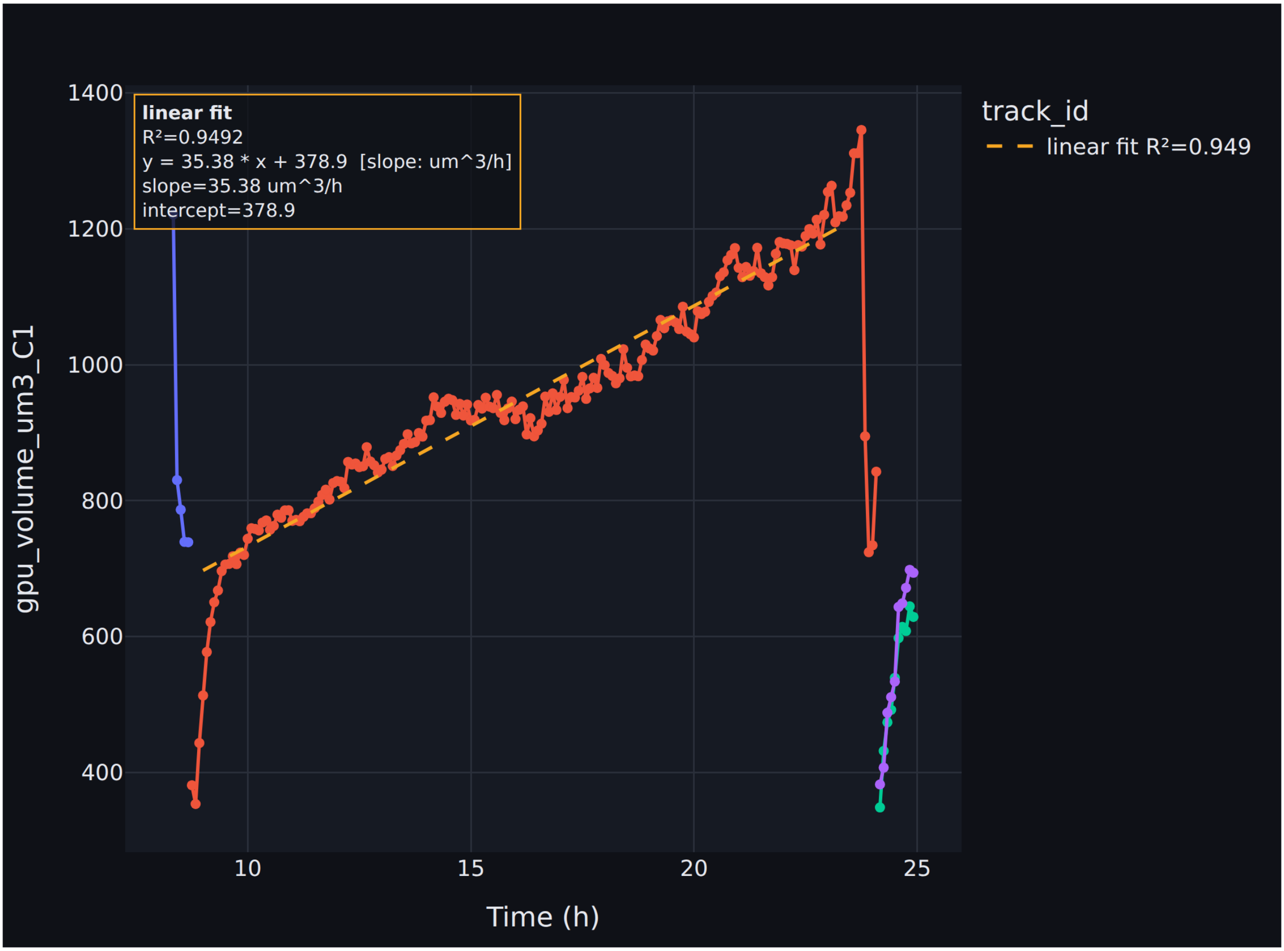


**E** Table panel: the selected objects

**Filtered objects**

ROWS PER PAGE
100

Export CSV

| s... | timepoint | object_id | track_id | predi... | gpu_volume_um3_C1 |
| --- | --- | --- | --- | --- | --- |
| S0 | 102 | 34 | 11 | | 786.7352121608666 |
| S0 | 103 | 25 | 11 | | 739.3550392932299 |
| S0 | 104 | 38 | 11 | | 738.8917231406384 |
| S0 | 105 | 23 | 147 | | 381.4555039467017 |
| S0 | 106 | 27 | 147 | | 353.8272302158564 |
| S0 | 107 | 24 | 147 | | 443.5398683939498 |
