## Supplementary material for "Image denoising is critical for 3D cell segmentation and quantitative lineage analysis": Membrane Perimeter

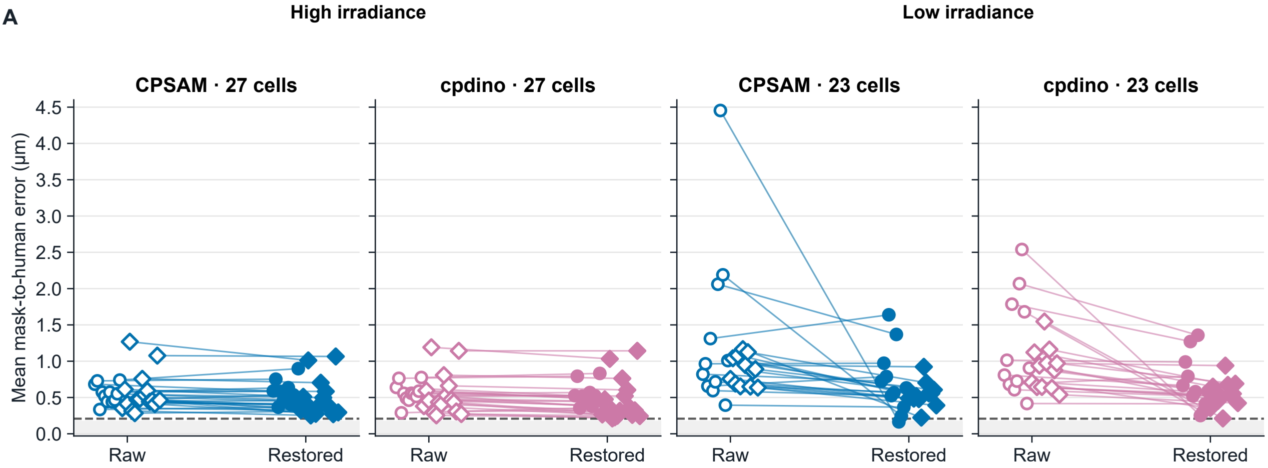


Each line: one cell. Dashed gray: theoretical XY PSF FWHM (0.208 µm).

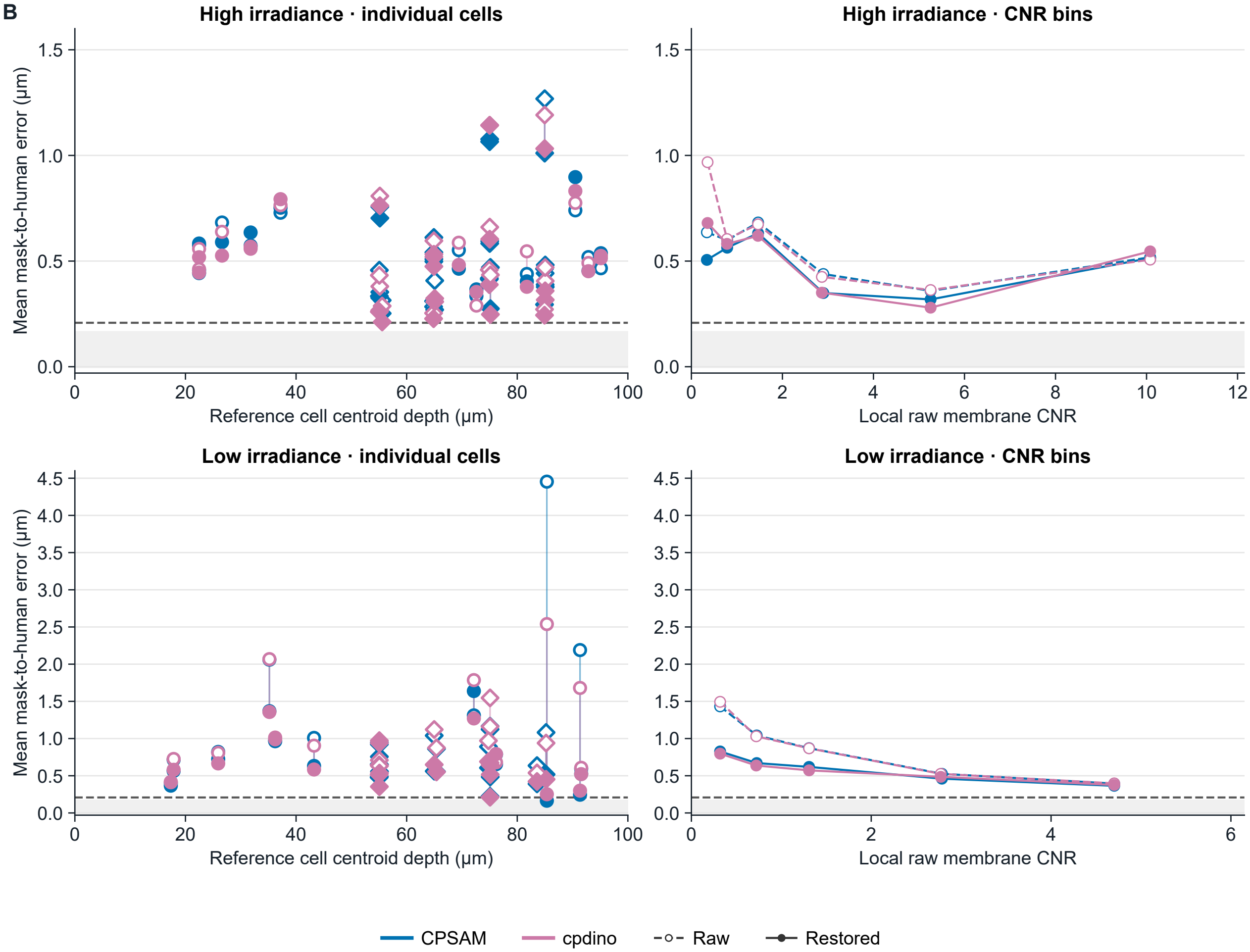


CNR bins: cell means, then equal stack means; connected points are not fitted trends.

50 cell planes shown · 1 fragmented cell reported separately · 8 stacks · Diamonds: second annotation round.

Unresolved: 2 ambiguous, 1 invisible, 127 not marked. Missing/multiple mask exits stay in coverage tables.

Gray band: <1 native XY pixel (~0.162 µm). Subpixel disagreement is not optical resolution.

CNR uses raw membrane-band contrast at human points; invalid CNR bands remain in depth plots.

1,214 human-marked edges from development examples; not a held-out test of the masks or of the automated ridge measure.

**C**

High irradiance · F3-H-S00 · cell depth 22.5 µm · plane z 23.0 µm

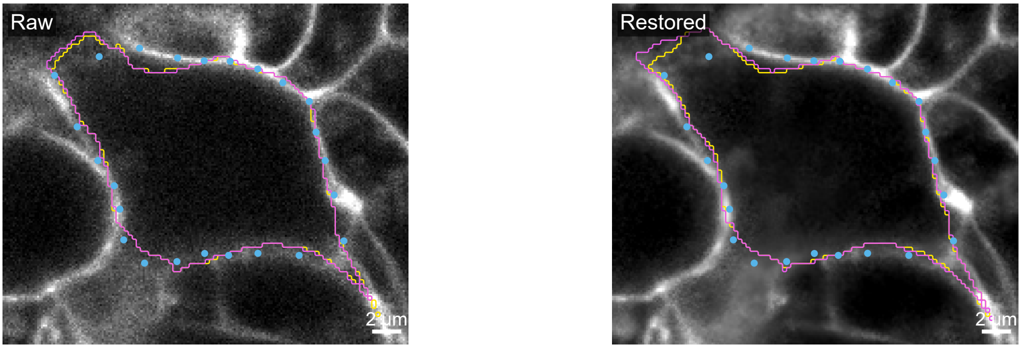


High irradiance · F3-H-S00 · cell depth 37.2 µm · plane z 37.5 µm

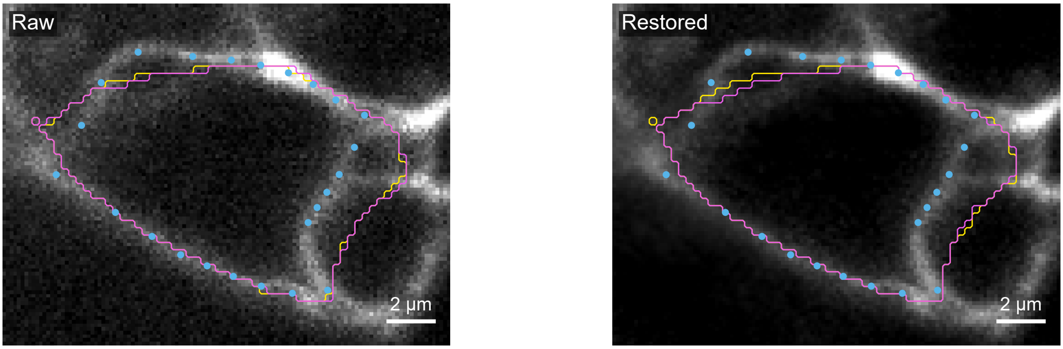


High irradiance · F3-H-S00 · cell depth 72.6 µm · plane z 81.5 µm

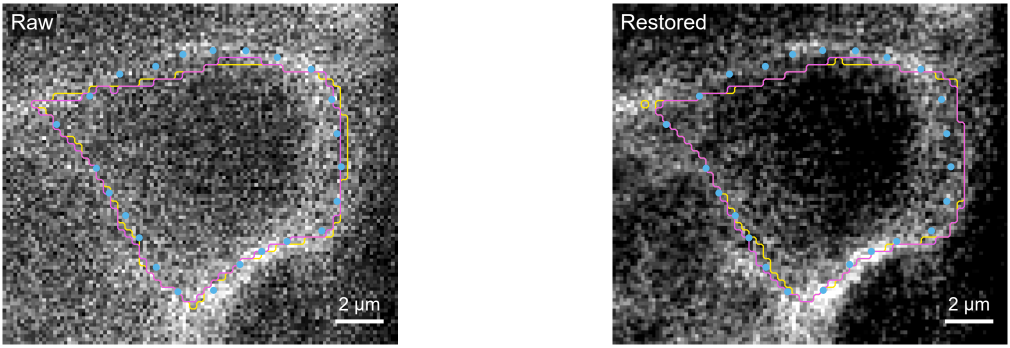


High irradiance · F3-H-S13 · cell depth 95.1 µm · plane z 95.5 µm

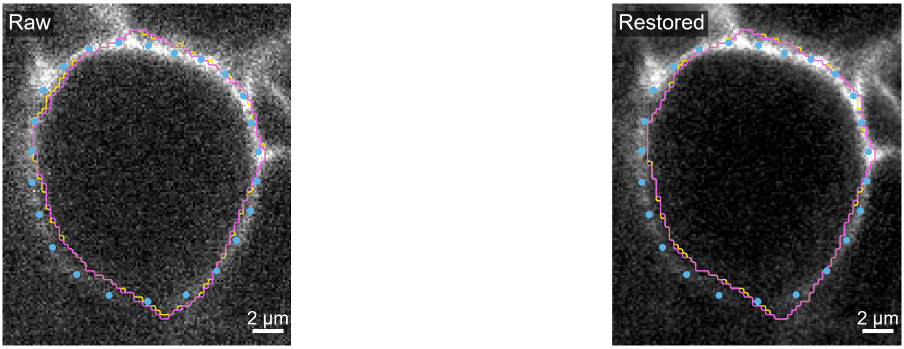


Blue dots: human membrane · Yellow: CPSAM · Magenta: cpdino · Same plane/crop for raw and restored

Low irradiance · F3-L-S08 · cell depth 17.4 µm · plane z 16.0 µm

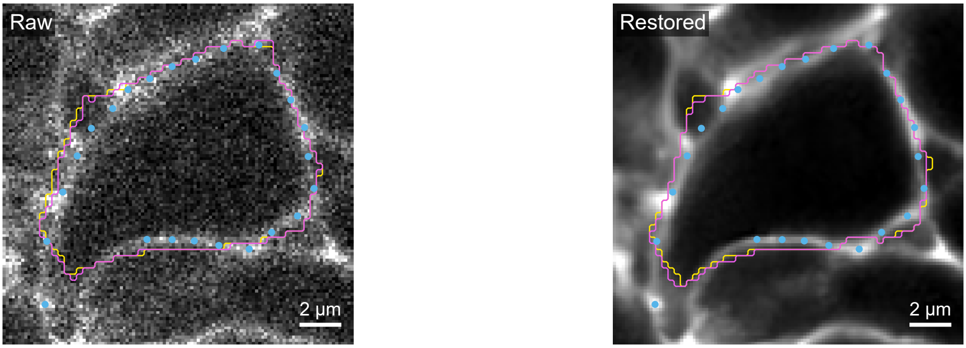


Low irradiance · F3-L-S08 · cell depth 43.2 µm · plane z 43.5 µm

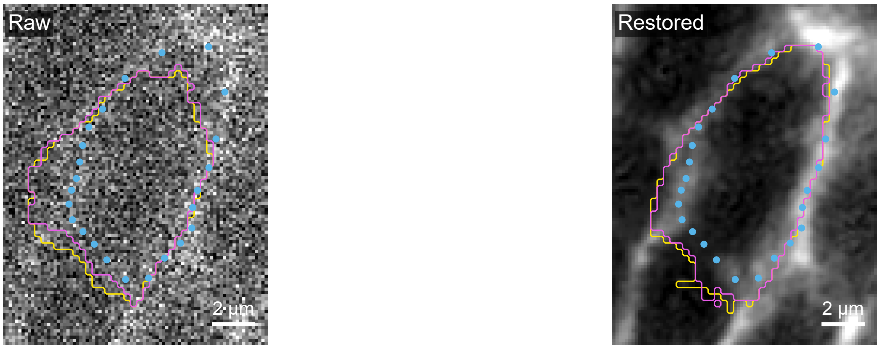


Low irradiance · F3-L-S00 · cell depth 76.2 µm · plane z 76.0 µm

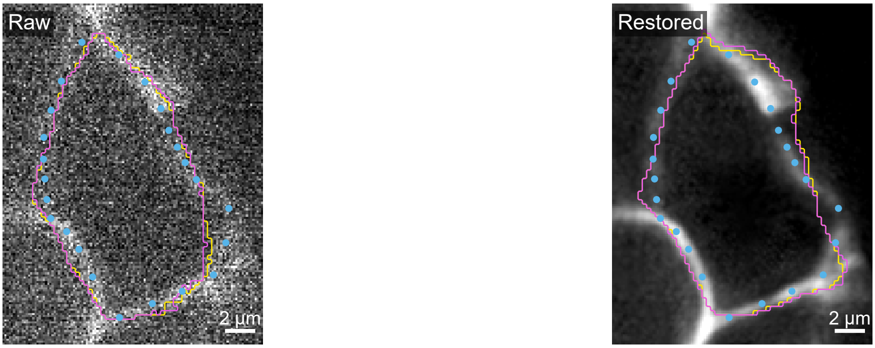


Low irradiance · F3-L-S00 · cell depth 91.6 µm · plane z 92.5 µm

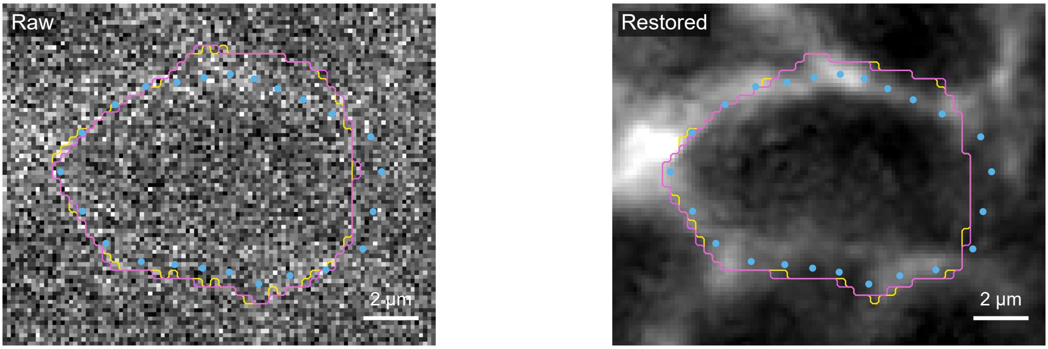


Blue dots: human membrane · Yellow: CPSAM · Magenta: cpdino · Same plane/crop for raw and restored
